# A Comprehensive Biophysical-Machine Learning Framework for Understanding Antisense Oligonucleotide Activity for its Efficient Rational Design

**DOI:** 10.64898/2026.12.26.776871

**Authors:** Michael Kovaliov, Ariella Nouman, Shir Shance, Ester Lahav, Idan Eyni Galanti, Niv David, Roni Zarakhovsky, May Lieber, Gal Aziel, Tal Gutman, Daniel Dovrat, Tamir Tuller

## Abstract

Antisense oligonucleotides (ASOs) are widely used in therapeutics and research, yet potent sequences remain difficult to understand and design. Here we present Mechanistic Activity Predictor for Gapmers (MAP-GAP), a gradient-boosted model based on 679 interpretable biophysical features for ranking gapmers. Trained on 143,253 re-curated ASO Atlas measurements, MAP-GAP outperforms published tools on canonical 2’-MOE and cEt gapmers – nearly doubling within-experiment variance explained over the prior state of the art (*r*^2^ = 0.40 vs. 0.21; Spearman 0.61 vs. 0.45) – while generalizing to unseen genes and maintaining its lead with only 15 features. Importantly, MAP-GAP provides for the first time insights into the leading mechanisms for ASO-based RNA degradation via the ranking of fundamental determinants spanning hybridization, splicing, target accessibility, transcript context, sequence and chemistry, RNA-binding protein occupancy, off-target burden, cellular context, and ASO:RNA duplex geometry from molecular dynamics simulations. Experimental validation confirmed MAP-GAP’s design utility on the *MALAT1* benchmark gene and against *DIAPH3*, a gene linked to autosomal dominant auditory neuropathy 1. MAP-GAP is freely available at map-gap.com.

## Introduction

Gene silencing and downregulation are fundamental approaches in research and medicine. By selectively reducing the expression of specific genes, scientists can uncover their biological roles and validate therapeutic targets [1].

Antisense oligonucleotides (ASOs) are short synthetic nucleic acids that bind a target RNA by base pairing. In the gapmer design, a central stretch of DNA is flanked by chemically modified sugar wings such as 2’-MOE or cEt, typically on a fully phosphorothioate (PS) backbone or with partial phosphodiester (PO) linkages in the wings; RNase H1 cleaves the RNA in the DNA:RNA duplex that forms, which lowers the level of the target RNA. Several gapmers have been approved as drugs, for example olezarsen and inotersen [2], [3]. ASOs against the same target RNA can differ widely in activity, with many showing little or no knockdown. Consequently, identifying potent gapmers still requires screening many candidate sequences. Better predictions could reduce this experimental burden while improving the probability of selecting highly active ASOs.

Several properties are known to influence gapmer efficacy, including hybridization strength [4], [5], target-site accessibility [6], [7], sequence composition and motifs [8], and delivery route [9]. Others are plausible but less characterized: gapmers act on nuclear pre-mRNA as well as mature RNA [10], so position relative to exons, introns and splice junctions may matter; proteins bound at the target site can block RNase H1 [11]; transcript abundance and half-life set how fast the pool is replenished, and have been shown to affect other modalities [12]; the ASO’s own folding and self-pairing compete with target binding [13]; off-target duplexes compete for a rate-limiting enzyme [14].

These and other determinants have largely been studied one at a time, often in restricted experimental settings. How well these relationships generalize across genes, chemistries and cellular contexts, and how they interact, remains unclear.

Computational approaches have progressively improved the prediction of ASO activity. Early open tools for RNase H1 ASO design, including Sfold [15], OligoWalk [16] and miRanda [17], focused primarily on DNA:RNA hybridization and target folding. None represent sugar or backbone modifications, and none are fitted to measured silencing data. In 2021, PFRED [18], a widely used tool [19], introduced predictors trained directly on measured antisense activity. These were fitted to 346 ASOs across 30 targets [20], while its thermodynamic calculations assume unmodified DNA.

In 2024, ASOptimizer [21] expanded the available training data through patent mining, and focused primarily on chemical design, using a graph representation to model modification patterns while treating sequence selection separately with a linear model. In 2026, OligoAI [22] further expanded the available data and used it to train a 650-million-parameter RNA language model [23] over target context and backbone chemistry. In parallel, OligoGym [24] introduced standardized benchmark datasets and sequence-and-chemistry featurizer baselines (k-mer, one-hot, and thermodynamic representations) for evaluating oligonucleotide design models. These developments have substantially improved ASO prediction, but high-dimensional sequence representations provide limited insight into which biological and physicochemical properties determine efficacy. Here we present MAP-GAP, an interpretable machine-learning framework for gapmer design. Using a manually re-curated version of the ASO Atlas, MAP-GAP represents each ASO through explicitly defined biological and chemical features and uses them to rank candidate gapmers. This allows predictive performance to be coupled with novel fundamental analysis of the ASO biophysical mechanism of RNA degradation.

## Results

Building on the ASO Atlas [22], we first re-curated target gene annotations using alignment diagnostics and manual patent review, computed 679 mechanistic features (including molecular dynamics (MD)-derived ASO:RNA duplex geometry), and trained MAP-GAP on the resulting 143,253-gapmer corpus (Figure 1a). We then benchmarked MAP-GAP against published ASO-design tools, dissected which determinants drive its predictions and how they relate to measured knockdown, and prospectively validated MAP-GAP-prioritized gapmers *in vitro* against *MALAT1* and *DIAPH3*.

**Figure 1.**
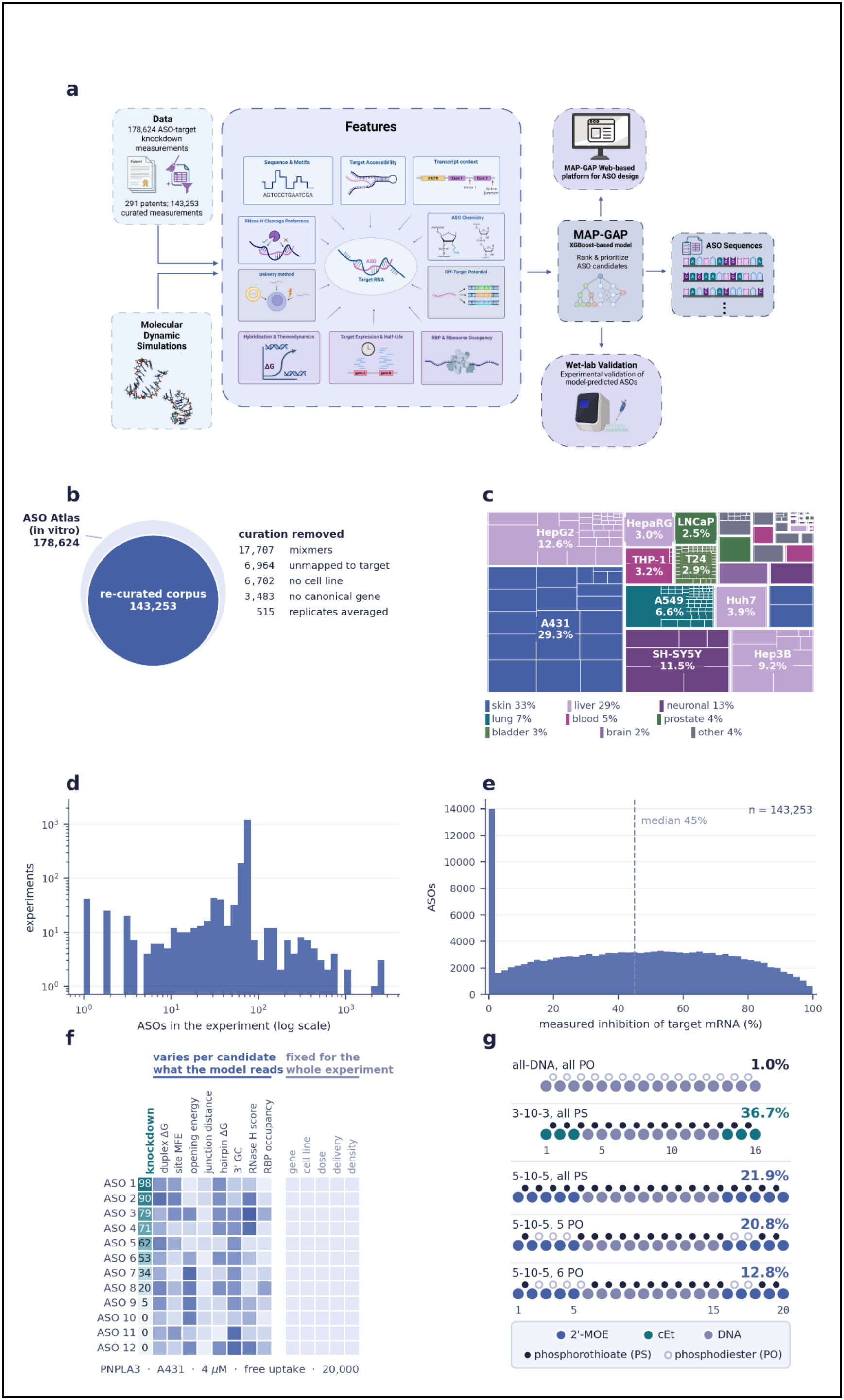
Overview of the MAP-GAP framework and curated ASO gapmer corpus. (a) Schematic of the MAP-GAP pipeline: 143,253 curated ASO-target knockdown measurements (291 patents, 1,795 experiments) and molecular dynamics simulations are combined into 679 interpretable features spanning 14 mechanistic families, trained with XGBoost [25] to rank candidate gapmers, deployed as a web platform, and validated in wet-lab assays. (Created with BioRender.com). (b) ASO Atlas in vitro entries (178,624; outer circle) and measurements retained after re-curation (143,253; inner circle; area proportional to count), listing entries removed at each filtering step. (c) Corpus composition across 37 cell lines, colored by tissue of origin and subdivided by target gene. (d) Distribution of ASOs per experiment (median 76). (e) Distribution of measured knockdown (%), with exact 0% (13,240; 9.2%) and 100% (56) values plotted separately from 2%-wide interior bins. (f) Twelve of 60 ASOs from one representative experiment (*PNPLA3* in A431 cells, free uptake, 4 μM, 20,000 cells/well), illustrating eight candidate-varying sequence/target features (shaded by dataset percentile) alongside constant assay metadata. (g) The five commonest ASO architectures, accounting for 93% of the corpus (large circles: sugar chemistry; small circles: internucleotide linkages; positions numbered for 16-mer and 20-mer designs).

### Curated gapmer dataset with 143,253 entries

Starting from the 178,624 *in vitro* entries of the ASO Atlas [22], we audited alignment-versus-patent discrepancies, correcting or recovering 37 gene assignments, including 2,848 *UBE3A* erroneously annotated entries reassigned to the correct *SNHG14* gene (Supplementary Table S2). Focusing on the two dominant clinical gapmer chemistries in the corpus (2’-MOE and cEt), we removed mixmers (ASOs carrying other or mixed sugar modifications), unmapped sequences, non-human targets (HBV), and experiments lacking cell-line metadata, and averaged replicates (Methods; Figure 1b). The resulting corpus comprises 143,253 measurements of 132,561 unique ASOs across 291 patents, 260 genes, 37 cell lines, and 1,795 experiments (Figure 1c-e; median 76 ASOs/experiment; median knockdown 45%, with 9.2% floored at zero in the original patents). Assay conditions (gene, cell line, dose, density, delivery route) are fixed within every experiment and sugar or backbone pattern varies in only 15.5% of experiments (278/1,795), so within-experiment differences reflect sequence and target-site biophysics (Figure 1f). Five common 2’-MOE, cEt and DNA architectures account for 93% of the dataset (Figure 1g; Table 1).

**Table 1.** Sugar and backbone composition of the training corpus. Number and percentage of measurements for each gapmer architecture, the fraction with a fully PS backbone, and the other backbone templates accounting for more than 1% of that architecture.

| Sugar pattern | n | % | Fully PS | Other notable backbone patterns |
|---|---|---|---|---|
| 2’-MOE 5-10-5 | 79,641 | 55.6 | 39.5% | 36.2% PO at 2/3/4/16/17<br>22.9% PO at 2/3/4/5/16/17<br>1.0% PO at 2/3/4/17/18 |
| cEt 3-10-3 | 53,197 | 37.1 | 98.8% | 1.2% PO at 2/3/14 |
| Other (133 patterns) | 10,415 | 7.3 | 54.0% |  |

### MAP-GAP outperforms previously published tools

We benchmarked MAP-GAP against published ASO-design tools: OligoAI [22], the OligoGym baselines fitted on the same training split [24], PFRED [18], Sfold [15], OligoWalk [16], and miRanda [17] on the held-out test partition, restricted to standard 5-10-5 2’-MOE and 3-10-3 cEt gapmers (with any backbone chemistry). We used the same split that OligoAI scored, with *n* = 21,041. MAP-GAP outperforms all published tools in both groupings (Figure 2a, b): median Spearman correlation of 0.61 within experiments (median Pearson *r*^2^ = 0.40) and 0.55 across gene × cell-line cohorts (*r*^2^ = 0.35), ahead of OligoAI (0.45 and 0.34; *r*^2^ = 0.21 and 0.15) and the best OligoGym baseline (0.36 and 0.34; *r*^2^ = 0.12 and 0.12), while the remaining tested tools are poorly predictive (Spearman ≤ 0.2, *r*^2^ ≤ 0.04 in both groupings).

**Figure 2.**
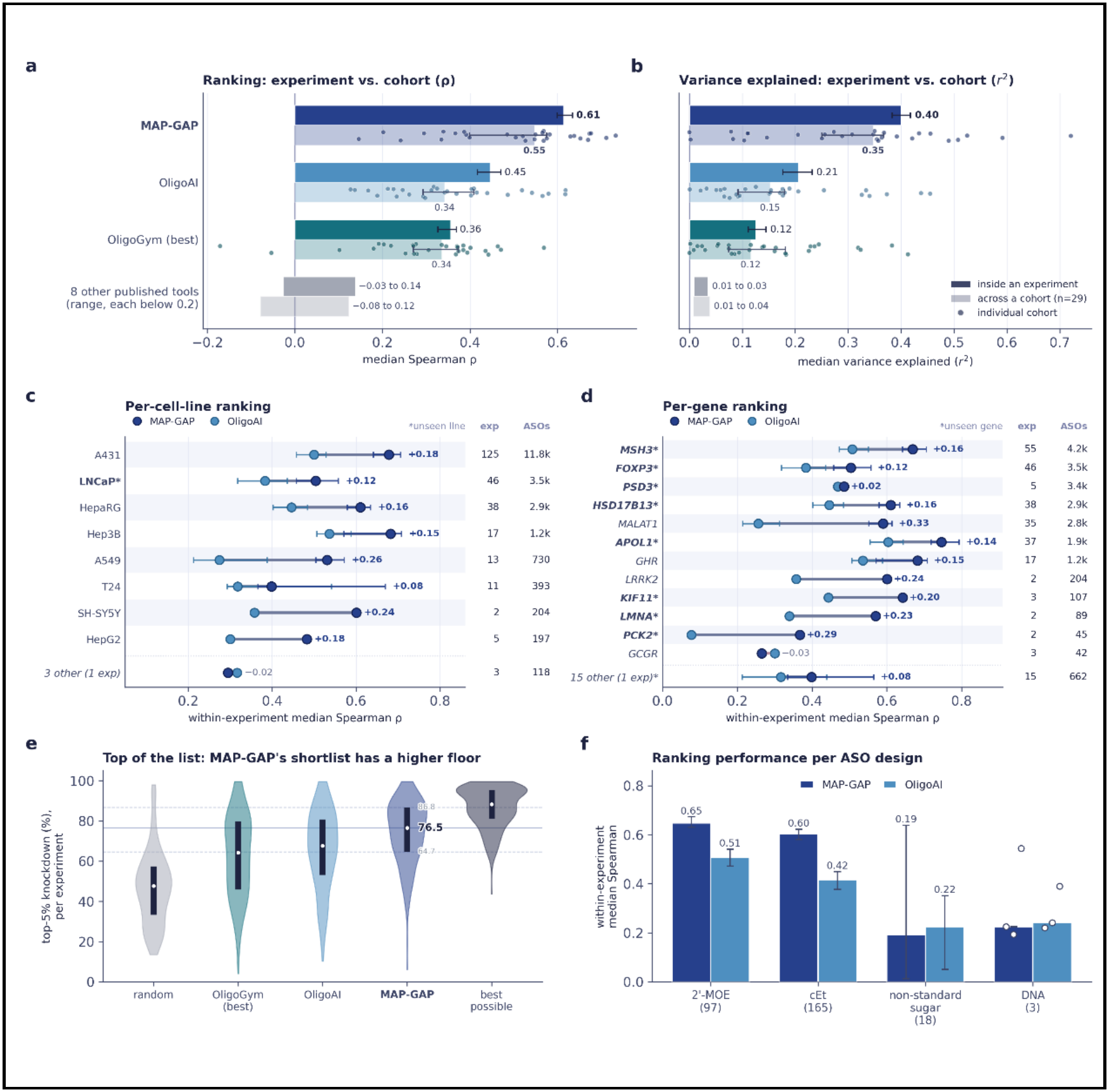
MAP-GAP against published tools on the held-out test partition. (a) Median Spearman correlation (*ρ*) between each method’s score and measured inhibition within each experiment (dark; *n* = 260) and within each gene × cell-line cohort (light; *n* = 29, points show individual cohorts), over groups of ≥ 3 ASOs; whiskers are 95% bootstrap CIs. OligoGym shows its best-performing featurizer (k-mers) fitted on the same train+val split; the bottom row spans eight scores from OligoWalk (4), PFRED (2), miRanda (1), and Sfold (1), all ≤ 0.2. (b) Corresponding median linear variance explained (squared Pearson correlation, *r*^2^) within experiments and cohorts. (c, d) Within-experiment median Spearman correlation of MAP-GAP versus OligoAI stratified by cell line (c) and target gene (d), showing the gain (+Δ) over OligoAI, 95% bootstrap CIs where ≥ 6 experiments are available, and rankable experiment and ASO counts (exp, ASOs); single-experiment groups are pooled at the bottom, and asterisks mark cell lines or genes absent from train+val. (e) Per-experiment mean measured inhibition of each method’s top-5% shortlist (violin: distribution; bar: IQR; dot: median) against random and best-possible references. (f) Median within-experiment Spearman correlation by gapmer design: 5-10-5 2’-MOE, 3-10-3 cEt, other modified sugar designs, and unmodified DNA (individual points shown for the 3 DNA experiments with ≥ 5 ASOs; experiment counts in parentheses).

The advantage extends across other metrics: across experiments, MAP-GAP’s top-5% shortlist reaches a median knockdown of 76.5% (IQR 64.7%-86.8%), ahead of OligoAI’s 67.6% (IQR 53.2%-80.8%), compared with 47.7% for picking at random and 88.4% for the best possible selection (Figure 2e). MAP-GAP predictions improve both standard architectures 5-10-5 2’-MOE (0.65 vs 0.51) and 3-10-3 cEt (0.60 vs. 0.42), whereas on non-standard designs there is no clear advantage (Figure 2f).

The comparison is dominated by the genes the model has never seen. While the partitions split by patent and not by gene, only five test genes are also represented in training through unrelated patents; the remaining 16,801 measurements (79.8% of the canonical benchmark) are on 23 unseen genes. MAP-GAP’s median within-experiment Spearman correlation is 0.604 on the 5 represented genes and 0.628 on the unseen ones (higher on unseen); OligoAI scores 0.315 and 0.466 on the same two groups. MAP-GAP leads on both, outperforming OligoAI across all eight multi-experiment cell lines (including unseen LNCaP) and 11 of 12 multi-experiment genes (Figure 2c, d), suggesting that the accuracy is not carried by target familiarity.

### MAP-GAP provides novel ranking of ASO-based mechanisms of RNA degradation

Because MAP-GAP is built entirely on interpretable features, we can read directly what drives its predictions across its 14 mechanistic families (Figure 3a). Summing each family’s SHAP [26], [27] contributions per ASO, the ranking is led by **transcript context** (16% of total; capturing where the site lies in the gene and its distance to splice junctions, branch points, and start/stop codons), followed by **ASO self-structure** (intramolecular folding, hairpins, and homodimers), **sequence & motifs**, **target accessibility**, **RNA-binding protein** (**RBP) occupancy**, and **ASO:RNA duplex shape** from molecular dynamics. **Hybridization thermodynamics**, **expression & half-life**, and **RNase H1 cleavage motifs** follow as compact, high-density families where relatively few features carry substantial weight. The remaining five families contribute less in aggregate for clear mechanistic or dataset reasons: off-target burden overlaps strongly with binding affinity; delivery & assay conditions and chemistry are mostly constant within an experiment (chemistry’s signal comes almost entirely from wing–gap GC difference); translational context is defined only for the 23% of sites inside coding regions; and toxicity/liability motifs such as GGGG (0.23%) and GTCGTT (0.01%) are largely absent from patent-filtered experiments. Notably, family importance correlates only weakly with feature count (Pearson *r* = 0.47 across the 14 families; Methods), confirming that the ranking reflects genuine predictive weight rather than family size. At the level of individual features (Figure 3b; see Supplementary Table S1 for exact definitions of all features), the single strongest predictor among all 679 features is the ASO’s intramolecular folding energy (seq_internal_fold_rna, #1; weaker structure raises predicted knockdown), followed by signed log-distance to the nearest splice junction for intronic sites (#2; junction-proximal sites strongly penalized) and the RNase H1 cleavage-preference score (dinucleotide R4a log2 fold-change score, #3; its relative cleavage-rate k_rel counterpart ranks #17). Features related to local target-site folding energy appear twice in the top 11 (#5 and #11), while three additional self-structure features (hairpin *ΔG* per nucleotide, #9; perfect-homodimer *ΔG* × gymnosis (unassisted free uptake), #14; mismatched homodimer *ΔG*, #18) and four additional transcript context distances – canonical start codon (#10), branch point (#13), and exonic splice-junction distance / log-distance (#15, #16) – also rank in the top 20.

**Figure 3.**
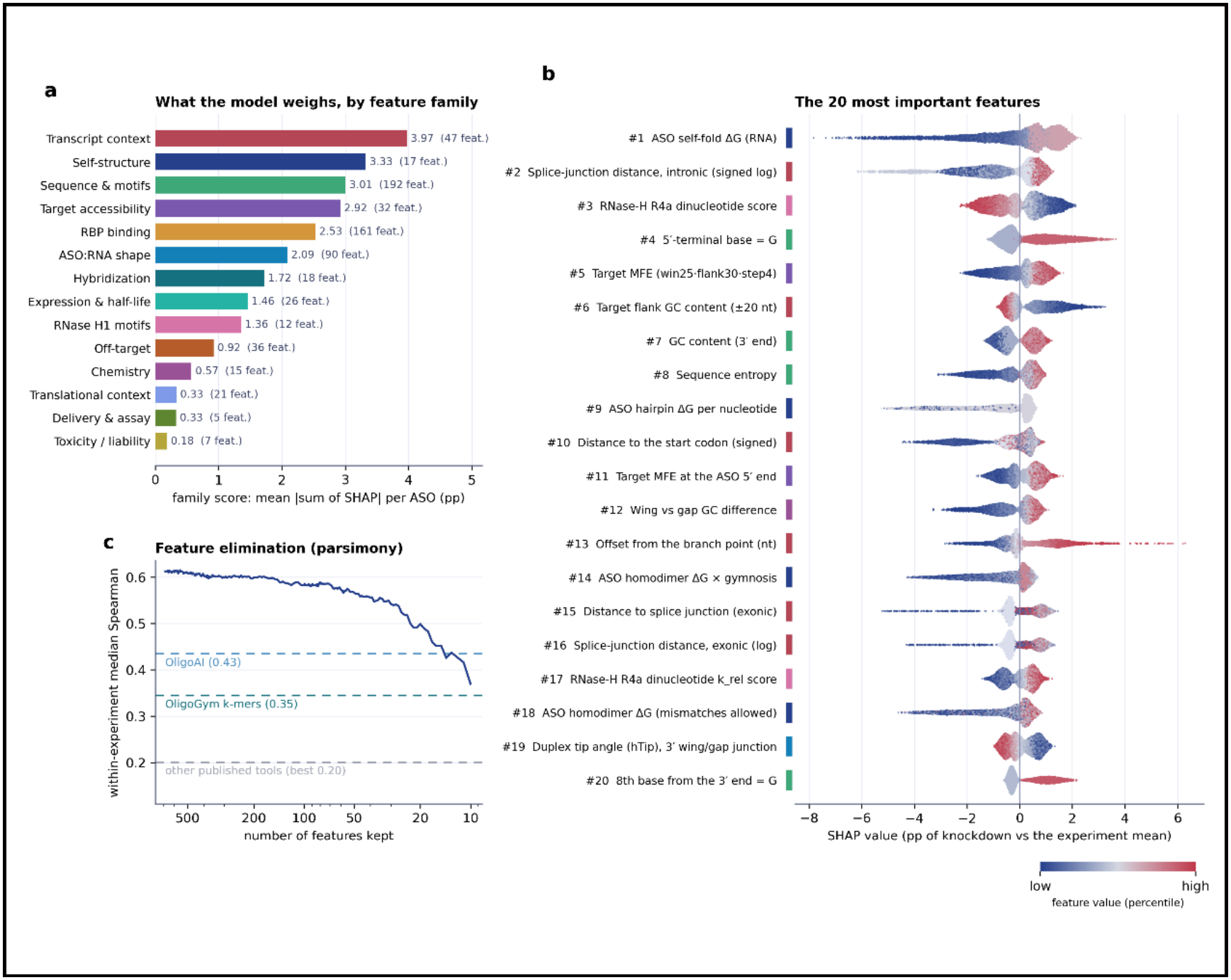
Feature importance and parsimony on the held-out test partition (*n* = 21,682 ASOs). (a) Aggregate SHAP contribution of the 14 mechanistic families (mean over ASOs of the absolute sum of signed SHAP values per family, in %KD relative to the experiment mean; feature counts in brackets). (b) Top 20 individual features by mean absolute SHAP value; each point is one ASO colored by feature value (blue low, red high), with colored squares matching the family palette in (a). (c) Median within-experiment Spearman correlation on the full test partition (all designs) under iterative step-down gain elimination from 679 to 10 features (refitted at each size, mean of 3 seeds) compared against OligoAI, OligoGym’s k-mer baseline, and an upper bound of the remaining published tools (0.2) on the same ASOs.

Several leading features recover position-specific nucleotide effects reported independently for this dataset [22] without encoding interactions: a 5’-terminal guanine ranks #4 (favorable), 3’-end GC content ranks #7, and a guanine at the 8th base from the 3’ end ranks #20. Notably, those are the only two of the 80 one-hot base features which rank in the top 20 features. In hybridization, 5’-wing affinity ranks ahead of 3’-wing affinity in both 2’-MOE (#23 vs. #125) and cEt (#38 vs. #59). Several high-ranking determinants have received little prior attention for gapmers: the GC content of the ±20 nt target flanking sequence (#6), base-composition Shannon entropy (#8; higher entropy favored), wing-gap GC difference (#12), MD-derived helical tip (#19; lower hTip favored), and predicted hnRNPA1L2 occupancy (#22, the top RBP feature).

Interestingly, much of MAP-GAP’s performance is derived from a small subset of the 679 features. Under iterative feature elimination (see Methods), the median within-experiment Spearman correlation falls slowly from 0.61 at 679 features to 0.57 at 50, and then more steeply to 0.50 at 20, 0.45 at 15, and 0.37 at 10 (Figure 3c). Notably, a 15-feature MAP-GAP model still outperforms OligoAI on the same test ASOs (0.45 vs. 0.43), and a 10-feature model still beats OligoGym’s k-mer baseline (0.37 vs. 0.35), suggesting that sequence-based models, even OligoAI’s 650-million-parameter RiNALMo [23] backbone, do not capture all of these determinants from sequence alone. The 20-feature subset spans nine mechanistic families (Supplementary Note 1), showing that a small mechanistically diverse core accounts for most of the predictive power, while additional features continue to provide incremental gains up to the full 679-feature model.

### Mechanistic determinants of ASO efficacy

To examine how individual determinants relate to measured knockdown, we plotted each ASO’s knockdown difference from its experiment mean (Δ knockdown, in percentage points, pp) across all standard 5-10-5 2’-MOE and 3-10-3 cEt gapmers in the dataset (Figure 4), and separately stratified off-target burden by binding strength (Figure 5).

**Figure 4.**
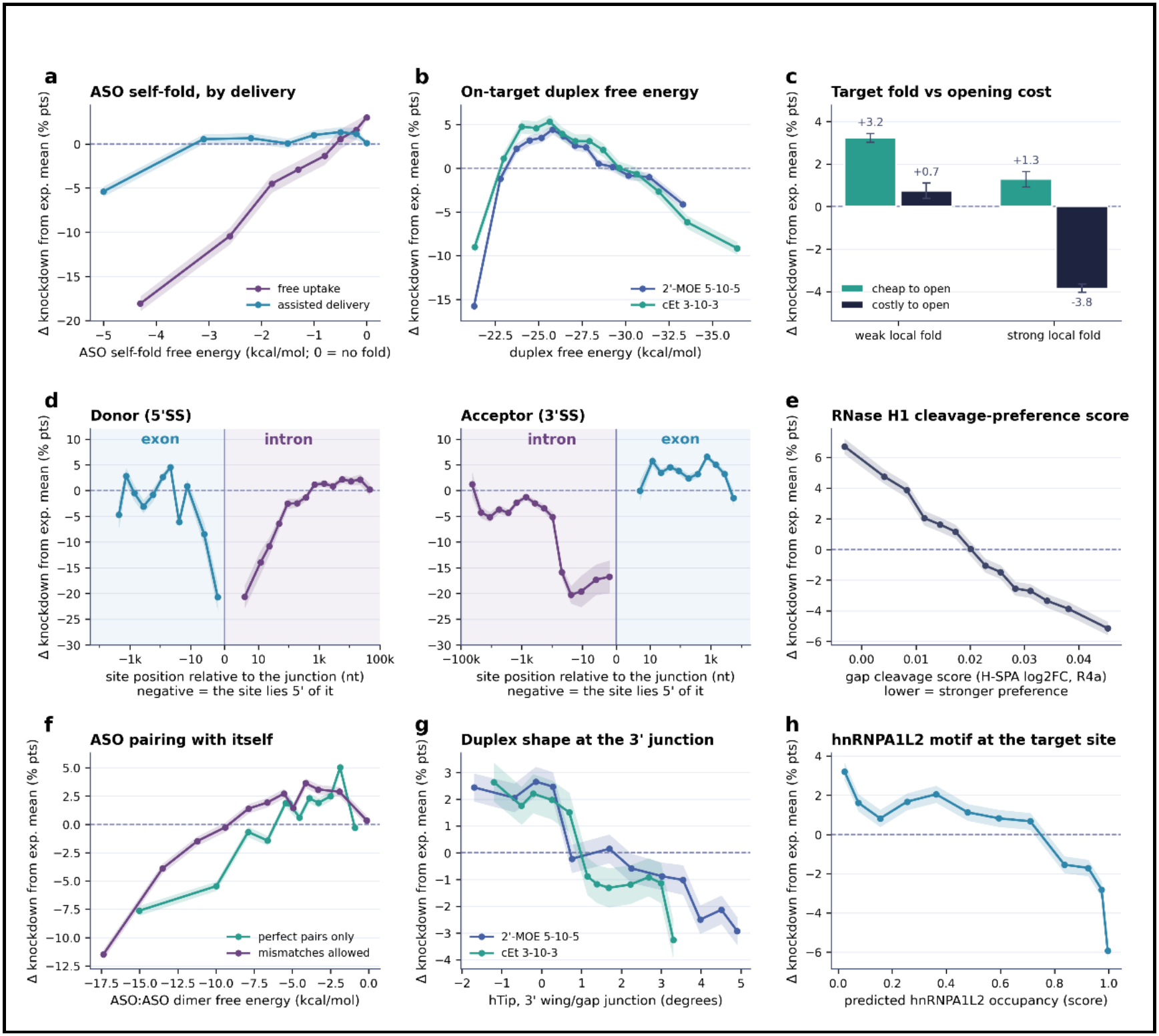
Mechanistic determinants of gapmer activity across standard gapmers (132,838 ASOs, 1,725 experiments). Each panel shows each ASO’s knockdown minus the mean of its own experiment (Δ knockdown, in percentage points (pp); dashed line at 0 = experiment average, e.g., -10 = 10 pp below average). Points show equal-count bin means (except d, doubling distance bins with *n* ≥ 150) ±95% CIs. (a) ASO intramolecular self-folding free energy (seq_internal_fold_rna) under free uptake (gymnosis, purple) vs. assisted delivery (blue). (b) On-target duplex free energy (hybr_moe_md_gb_dg for 2’-MOE; hybr_cet_dna_rna_dg for cEt). (c) Median split of local target fold stability (fold_mfe_win40_flank30_step5) vs. site opening energy (access_f60_sinf_u13_a5). (d) Signed distance from nearest donor (5’SS) and acceptor (3’SS) splice junction on exonic (blue) vs. intronic (purple) sides (symmetric log scale, linear within 10 nt). (e) RNase H1 dinucleotide cleavage-preference score (R4a log2FC, lower = stronger preference). (f) ASO homodimer free energy (perfect vs. mismatched pairing). (g) MD-derived helical tip at the 3’ wing/gap junction (shape_htip_j3). (h) Predicted hnRNPA1L2 occupancy (rbp_hnrnpa1l2_aff_5).

**Figure 5.**
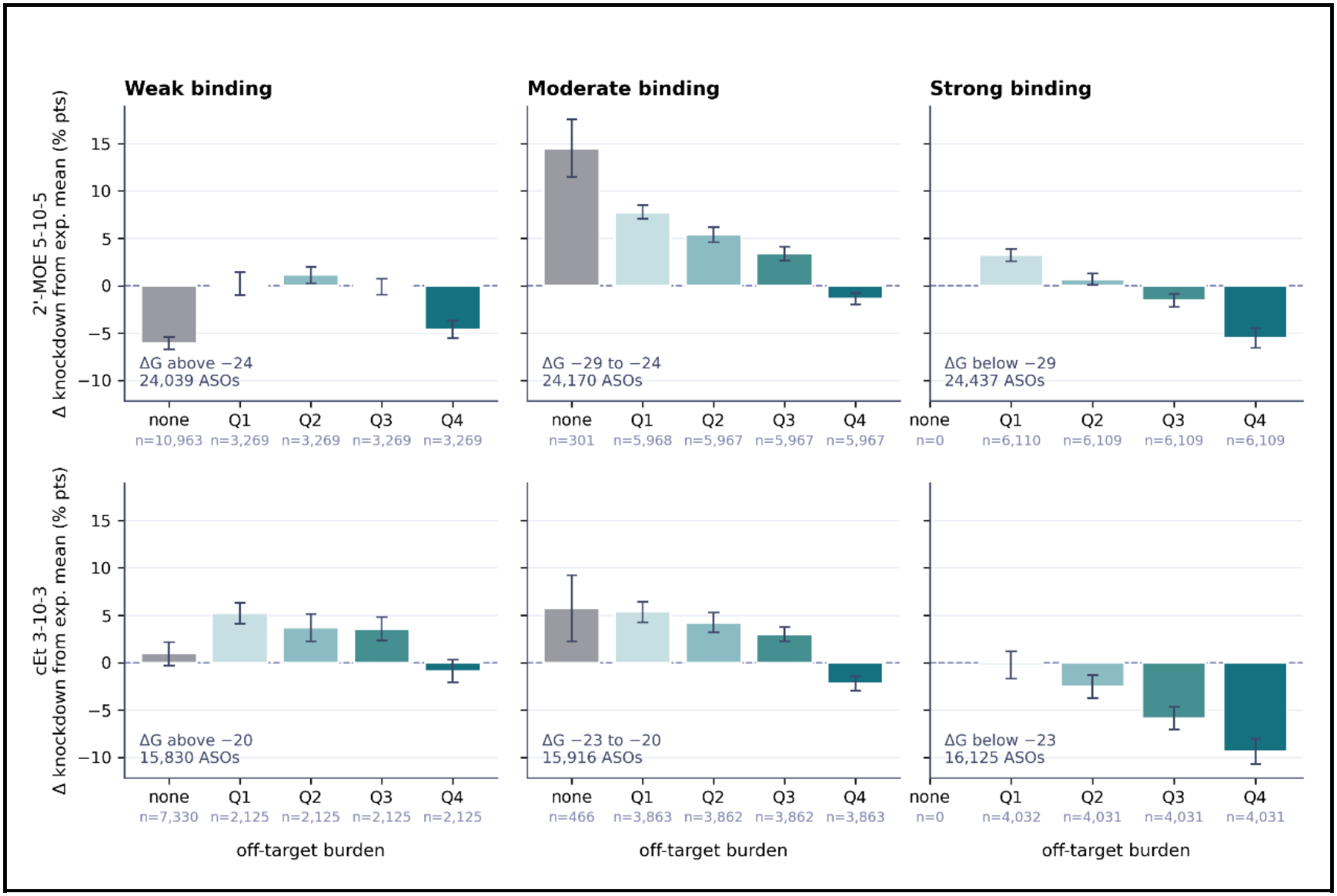
Off-target burden and knockdown stratified by on-target binding strength. Knockdown difference from each ASO’s own experiment mean (Δ knockdown, in percentage points; 0 = experiment average) versus off-target burden across 120,517 standard 2’-MOE and cEt gapmers with cell-line expression profiles, stratified by chemistry (rows) and on-target binding strength (columns). Binding strength is the unmodified DNA:RNA nearest-neighbor duplex free energy (ΔG, kcal/mol; more negative = stronger), binned into terciles within each chemistry (ranges and *n* shown per panel). Within each panel, ASOs are split into a zero-burden group and quartiles of positive off-target burden (increasing left to right); the zero-burden group is enriched for weak binders and therefore does not isolate the off-target effect. Bars show mean Δ knockdown ±95% CI; the dashed line marks the experiment mean; burden is computed cell-line-specifically over the top 100 expressed genes at RIsearch cut-off score 800 (Methods). Across all six panels, Q4 shows the lowest mean among ASOs with predicted off-target sites; no strong-binding ASO has zero burden.

### Strong self-structure disproportionately affects free uptake

Free (gymnotic) uptake requires an ASO to engage cell-surface proteins to enter the cell [28]–a step that lipofection and electroporation bypass–and secondary structure reduces that engagement, since phosphorothioates inside a hairpin are less accessible [13]; base-paired, rigid conformations likewise bind proteins less tightly than flexible single strands [29]. Consistent with this mechanism, whole-ASO self-folding free-energy is the single strongest predictor in MAP-GAP (Figure 3b) and shows a sharp delivery-conditional effect (Figure 4a): stronger self-folding lowers knockdown modestly under assisted delivery (5 pp for the strongest folds) but sharply under free uptake (-18 pp).

### Chemistry-dependent optimal hybridization energy windows

ASO:RNA binding affinity exhibits a non-monotonic relationship with potency: weak binding limits target engagement [30], whereas excessively strong binding also reduces knockdown efficacy, suggesting an optimal range of duplex stability. An optimum of this kind has been suggested from chemical-modification panels [4] and rationalized by a kinetic model in which slow release from the cleaved target makes product turnover, rather than binding, rate-limiting [5]. MAP-GAP resolves this asymmetric optimum across both standard chemistries (Figure 4b): knockdown peaks around -25 to -26 kcal/mol for both 2’-MOE and cEt (with cEt modeled via LNA increments), dropping steeply for weaker duplexes (-9 to -16 pp at -21 kcal/mol) and declining more gradually for overly tight duplexes (-4 pp at -33 kcal/mol for 2’-MOE; -9 pp at -36 kcal/mol for cEt). Because the two chemistries rely on distinct parameter sets, each axis is interpreted as a within-chemistry relative index (Methods).

### Different folding dimensions affect ASO inhibition

Local secondary structure of the target RNA is a long-recognized determinant of antisense activity: a base-paired, inaccessible site impedes ASO hybridization and RNase H1 recruitment [6], [7]. We capture it in two complementary ways–the minimum free energy of the local fold and the energetic cost of holding the binding site unpaired–both computed with ViennaRNA [31]. The two are only partly correlated (Pearson *r* = -0.71), and each separates efficacy within levels of the other: sites open by both show the highest Δ knockdown (+3.2 pp), sites buried by both show the lowest (-3.8 pp), and discordant sites fall in between (+0.7 pp for weak local fold / costly opening; +1.3 pp for strong local fold / cheap opening; Figure 4c). The two therefore carry partly independent structural information rather than restating a single quantity.

### Splice junction effect on ASOs

Where an ASO binds along its target transcript strongly shapes its activity [11], [10]. Because RNase H1 is active in both the nucleus and the cytoplasm, gapmers can cleave nuclear pre-mRNA as well as mature mRNA [10]; intronic sites, however, are excised by splicing and therefore available only transiently. Splice junctions are additionally focal points of protein occupancy–the spliceosome assembles across them–which may further limit RNase H1 access nearby. Rather than treating intronic targeting as uniformly unproductive, we asked how efficacy varies with distance to the nearest junction.

Region-level penalties for junction- and intron-targeting ASOs have been reported [22]; here we quantify both how rapidly this proximity penalty decays with distance from the junction and its donor versus acceptor asymmetry (Figure 4d). Near a donor (5’SS), knockdown drops by roughly 20 pp within a few nucleotides on both sides, fading gradually on the intronic side to -2.6 pp around 100 nt and returning to baseline only near ∼700 nt. Near an acceptor (3’SS), the penalty is sharply asymmetric: intronic sites lose 16-20 pp up to ∼50 nt from the junction, whereas exonic sites show no penalty. Much of the apparent inefficiency of junction-proximal targeting–intronic especially–can therefore be avoided by design, by keeping the binding site away from the junction, and in exons specifically away from donor sites.

### A cleavage-preference score derived from H-SPA predicts knockdown

RNase H1 cleaves DNA:RNA hybrids with a local sequence preference at the cut site, rather than uniformly [8]. Scoring each ASO’s DNA gap against the RNase H Sequence Preference Assay (H-SPA) dinucleotide cleavage-preference matrix (R4a log2FC, #3 overall by SHAP; Figure 3b), we find a monotonic relationship with knockdown (Figure 4e): gapmers best matching the preference average +7 pp above their experiment mean versus -5 pp for the poorest matches. These matrices come from a high-throughput assay now under an Expression of Concern: the enzyme was subsequently identified as *E. coli* RNase H rather than the human enzyme, so the preference can no longer be attributed to human RNase H1 (Methods).

### Intermolecular homodimer formation

An ASO can potentially bind a second copy of itself, forming a homodimer. This self-association mechanism is rarely modeled in gapmer design. Once homodimer pairing strengthens below -5 kcal/mol, knockdown declines steadily (Figure 4f), reaching -11.5 pp for the stickiest pairings when mismatches are allowed and -7.6 pp when only perfect Watson-Crick stretches are counted. Unlike the peaked hybridization curve (Figure 4b), knockdown is relatively flat above -5 kcal/mol and declines monotonically below it, suggesting this is not merely a confound of hybridization strength.

### ASO:RNA Duplex shape

RNase H1 recognizes the three-dimensional helical geometry of the ASO:RNA heteroduplex rather than its sequence alone [32], yet sequence-dependent duplex shape has rarely been incorporated into predictive models. Using our MD-derived dinucleotide lookup tables (Methods), helical tip at the 3’ wing/gap junction (shape_htip_j3, rank #19 by SHAP) tracks knockdown cleanly (Figure 4g): ASOs with lower hTip (<1°) average +2 to +3 pp above their experiment mean, whereas those above ∼3° fall 1 to 3 pp below average. The mechanistic basis for this preference remains to be established.

### Predicted RBP occupancy

Sequence-based RBP occupancy predicts an analogous steric-interference signal: among the 159 human RBPs scored across the target window, predicted occupancy by hnRNPA1L2, which is a pre-mRNA binding splicing regulator [33], ranks highest (#22 overall by SHAP), with sites carrying the strongest predicted binding averaging -6 pp below the experiment mean versus +3 pp for the weakest (Figure 4h). This reinforces the role of splicing-related factors and supports the sequence-based RBP occupancy score.

### Off-target burden

Hybridization-dependent off-target activity–an ASO binding a partially complementary RNA that RNase H1 then cleaves–is a well-recognized source of gapmer toxicity [34], [35], [36]. Because RNase H1 is rate-limiting and competed for [14], [37], such off-target binding should also tax on-target activity, though this competition-efficacy link has not been shown directly. Off-target is traditionally scored by mismatch-tolerant complementarity counting [38], yet off-target potency tracks hybridization free energy more than mismatch number [39], motivating our thermodynamic (RIsearch [40]) burden. Because off-target burden is strongly correlated with on-target binding strength (Spearman *ρ* = −0.89 for 2’-MOE, -0.86 for cEt), an unstratified plot obscures its effect. Stratifying by chemistry and into three equal-sized binding-strength bins (terciles) using cell-line-specific burden, over 100 genes with cutoff score 800, we show that within every stratum, the highest burden quartile (Q4) yields the lowest knockdown among ASOs with predicted off-targets (Figure 5: -1.4 and -2.2 pp in moderate binders; -5.5 and -9.4 pp in strong binders for 2’-MOE and cEt). The decline among strong and moderate binders can reflect overly tight binding. However, in the weak-binder tercile, where tighter binding should raise inhibition as it approaches the optimum, knockdown drops in Q4 relative to Q1-Q3 (-4.6 pp vs. -0.1 to +1.1 pp in 2’-MOE; -0.9 pp vs. +3.6 to +5.2 pp in cEt), pointing to a modest hybridization-independent off-target penalty. This modest effect might also explain the relative underperformance of the family, ranking as the 10th most important family out of 14 determinant families.

## Validation

### Experimental validation of MAP-GAP-predicted ASOs

To evaluate MAP-GAP, we tested predicted gapmers in two settings (Methods): a head-to-head comparison against OligoAI targeting the benchmark lncRNA *MALAT1* in A549 cells, a gene and cell line present in the dataset, and a stricter test targeting *DIAPH3* in OVCAR-8 cells (both absent from training and testing datasets). *DIAPH3* encodes a formin-family protein whose overexpression causes autosomal dominant auditory neuropathy (AUNA1), making ASO-mediated knockdown a potential therapeutic avenue against hearing loss [41], [42] (see more details regarding the target selection rationale in Supplementary Note 3).

Against *MALAT1*, all three MAP-GAP-prioritized ASOs achieved potent knockdown, reducing expression by 73%, 67% and 89% relative to lipofection-only controls (ACTB-normalized; Figure 6a) – whereas none of the three top-ranked OligoAI candidates inhibited the target (-52%, -107% and -15%). Under the deployed model’s rankings across the six tested ASOs, MAP-GAP reaches an average precision of 0.92 for ranking active ahead of inactive candidates versus 0.38 for OligoAI (random expectation 0.65; exact p=0.10 given the six-ASO panel size; full rankings and matching GAPDH-normalized results in Supplementary Table S5 and Supplementary Figure S1).

**Figure 6.**
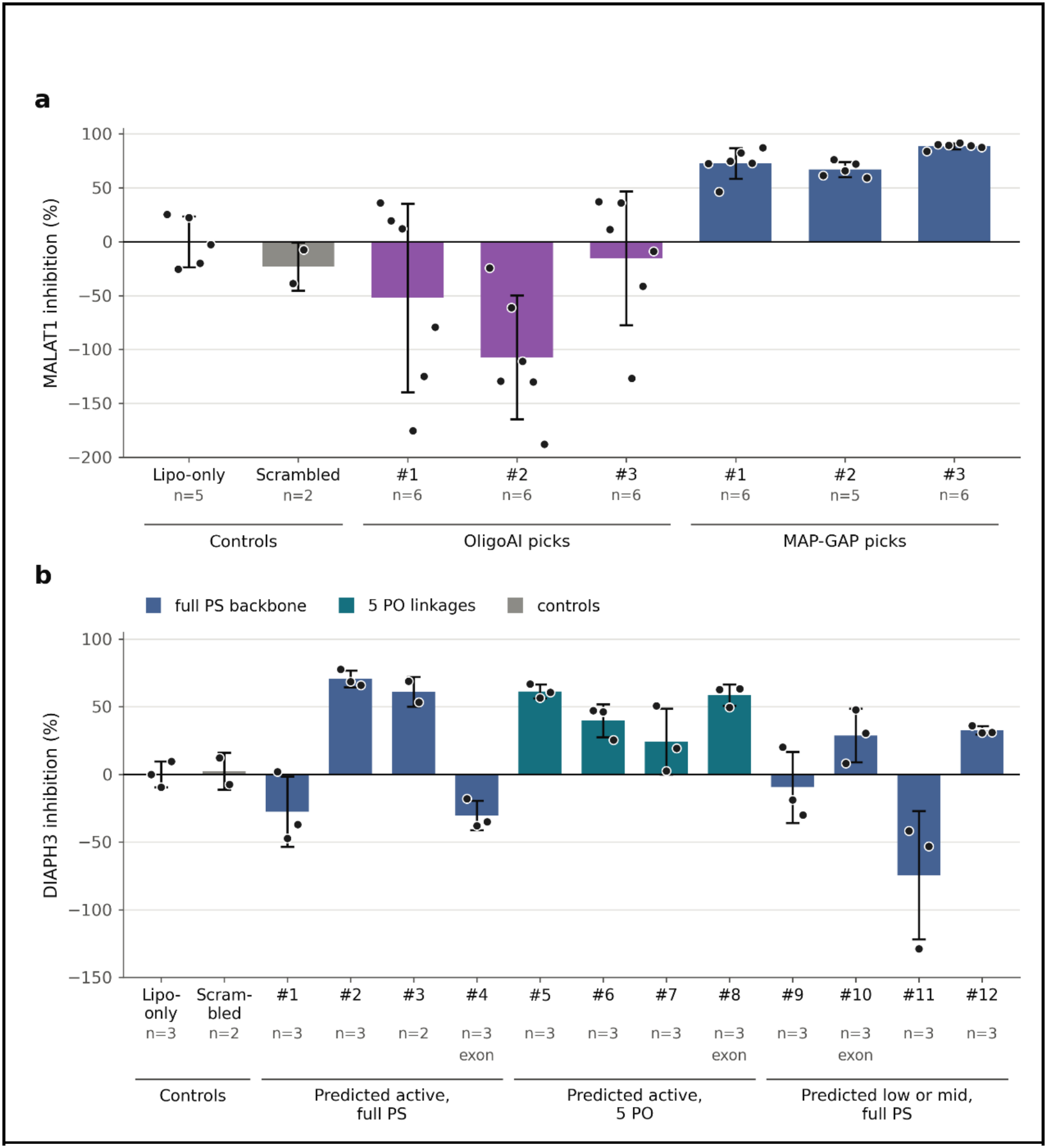
Experimental validation of MAP-GAP-prioritized ASOs normalized to ACTB. Bars show mean target inhibition (%) across biological replicates relative to lipofection-only controls (negative values indicate higher target expression than in lipofection-only cells). Points are individual biological replicates (each the mean of three technical qPCR wells); *n* is indicated under each bar, and error bars show ±1 SD. (a) *MALAT1* knockdown in A549 cells comparing MAP-GAP picks against OligoAI picks; one failed MAP-GAP #2 replicate and one scrambled outlier were excluded (Methods). (b) *DIAPH3* knockdown in OVCAR-8 cells across 12 MAP-GAP-selected candidates: blue bars denote fully PS gapmers (#1-4 predicted active; #9-12 predicted low or intermediate), teal bars denote partial-PS gapmers with five PO wing linkages (#5-8, predicted active), and gray bars denote controls; exonic target sites are marked. ASO #3 and the scrambled control have *n* = 2 due to one missing/failed replicate each. Matching *GAPDH*-normalized results are shown in Supplementary Figure S1.

Against *DIAPH3* in OVCAR-8 cells, we tested 12 MAP-GAP-selected gapmers spanning eight predicted-active designs (four fully PS, #1–4; four partial-PS carrying five PO wing linkages, #5–8) and four fully PS designs predicted to show low (#9–10) or intermediate (#11–12) activity (Figure 6b). Normalized to ACTB, among the eight fully PS candidates, the two strongest inhibitors were both predicted active – #2 (71%) and #3 (61%) – ahead of the two predicted low/intermediate ASOs that showed moderate knockdown (#10: 29%, #12: 33%), while two predicted-active (#1, #4) and two predicted low/intermediate (#9, #11) candidates showed little or no knockdown (≤ 0%). In the partial-PS (five-PO) group, all four predicted-active candidates achieved knockdown, with #5 and #8 inhibiting strongly (61% and 59%) and #6 and #7 inhibiting moderately (40% and 24%). Across all twelve DIAPH3 candidates, the four strongest inhibitors (#2, #3, #5 and #8) all came from the eight predicted-active designs (one-sided exact *p* = 0.14), and GAPDH normalization showed the same ranking (Spearman *ρ* = 0.96; Supplementary Figure S1).

### MAP-GAP software and web application

MAP-GAP is available as both a Python package with a command-line interface (freely available for non-commercial use; Code Availability) and as an installation-free web application at map-gap.com. Through the web interface, users select a human gene or paste/upload a custom target sequence and choose a gapmer architecture, which defaults to the well-calibrated 5-10-5 2’-MOE and 3-10-3 cEt fully PS designs, with customizable sugar and backbone patterns – alongside optional assay parameters (delivery route, cell line, dose, and seeding density). MAP-GAP tiles and scores all candidate ASOs across the pre-mRNA and emails a link to an interactive results view displaying predicted rankings, toxicity/liability flags, Bowtie-based off-target summaries, and per-candidate feature contributions explaining why top sequences were prioritized.

## Discussion

We have demonstrated that MAP-GAP is the best-performing published gapmer ASO ranker on standard 5-10-5 2’-MOE and 3-10-3 cEt architectures, outperforming every tool we evaluated on our primary ranking metrics. Prospective wet-lab testing supports these predictions: against *MALAT1* in A549 cells, the three MAP-GAP prioritized ASOs outperformed the benchmark picks, and against *DIAPH3* in OVCAR-8 cells – a gene and cell line both absent from the dataset – the four strongest inhibitors among the twelve tested candidates were all among the eight predicted active.

Most importantly, the mechanistic basis of MAP-GAP reveals a richer picture of the biophysics governing gapmer activity. Even after aggressive feature elimination down to 15-20 features, nine distinct families remain represented, indicating that a multi-mechanism picture is necessary to explain potency – and helping explain why a compact biophysical model outperforms much larger sequence-only architectures, including OligoAI’s 650-million-parameter language model. This interpretable structure allows us to make mechanistic claims about the nature of gapmers, and a summary of those claims is in Table 2. These claims can be used in the future as guidelines for ASO design and as hypotheses for further experimental and computational studies. They can also teach us about the biophysical aspects of ASO-based RNA degradation and some of the determinants may also be at least partially relevant to other RNA-targeting modalities such as siRNA and miRNA.

**Table 2:** Summary of key mechanistic determinants and practical gapmer design takeaways. Core biophysical determinants supported by stratified or cross-chemistry analyses across 132,838 standard 2’-MOE and cEt gapmers, with corresponding figures, mechanistic interpretations, and actionable design guidelines.

| **Determinant (Fig.)** | **Mechanistic interpretation** | **Design takeaway** |
|---|---|---|
| Splice-junction proximity (3b, 4d) | Spliceosome / branch-point occlusion near junctions; co-transcriptional kinetic competition between nuclear RNase H1 and splicing | Avoid sites near splice junctions, especially < 50 nt upstream of 3'SS and both sides of 5'SS; distal intronic sites perform much closer to exons. |
| Self-folding and homodimers (3b, 4a, 4f) | Base-paired rigid structures within an ASO and in between ASOs reduce the interaction with RNA, and in gymnosis delivery also reduce cell-surface protein engagement and delivery. | Avoid ASOs that form stable hairpins, especially for gymnotic delivery, and also homodimers to a lesser extent. |
| On-target hybridization (4b) | Stronger hybridization is better up to a certain optimal point, where slower ASO release is likely to reduce potency. The potency is much worse for weaker than stronger energies. | Aim for optimal on-target hybridization energy and prefer stronger rather than weaker energies. |
| Target RNA accessibility (3b, 4c) | Paired target regions impede hybridization and RNase H1 recruitment, both MFE and local opening costs matter. | Score the target RNA with both local fold stability (MFE) and site opening energy and prefer sites that are accessible in both metrics. |
| Off-target burden (5) | Hybridization-dependent competition is a measurable effect, distinct from general stickiness of an ASO. | For a given energy level, prefer ASOs with the least off-target burden. Use tools such as RIsearch for thermodynamic off-target scoring rather than mismatch counts alone. |
| Sequence composition (3b) | Higher base diversity (Shannon entropy) avoids low-complexity and non-specific motifs, and is predictive in itself | Favor higher entropy sequences. |
| Wing-gap GC contrast (3b) | Strong wing anchoring and flexible DNA gap improve ASO potency | Prefer ASOs with a high GC content in the wings relative to the gap. |

Transcript context emerges as the strongest family overall, showing that splice-junction distance is an overlooked determinant that explains much of the difference between exonic and intronic efficiency. Its sharp donor-acceptor asymmetry points directly to splicing biology: the ∼50 nt intronic dead zone upstream of 3’ splice sites coincides with the branch point (rank #13) and early spliceosome assembly zone, whereas exonic sites downstream of 3’ splice sites show no penalty. At 5’ splice sites, sharp boundary drops on both sides are consistent with spliceosome assembly across the exon-intron junction while slow intronic recovery to ∼700 nt likely reflects kinetic competition between nuclear RNase H1 cleavage and intron excision. The high ranking of predicted occupancy by the splicing regulator hnRNPA1L2 further supports steric competition with splicing factors and validates our RBP-occupancy scoring.

Intramolecular self-folding and intermolecular homodimers are likewise often overlooked yet rank among the strongest determinants, indicating that self-sequestration degrades potency independently of on-target affinity alone. Crucially, the self-folding penalty triples under gymnosis compared to assisted transfection, suggesting that self-structure may be even more consequential for *in vivo* therapeutic gapmers delivered without transfection reagents.

Hybridization and off-target binding likewise reveal new details. Across both 2’-MOE and cEt gapmers, the optimal hybridization window is markedly asymmetric: overly weak duplexes incur a much steeper penalty than overly tight ones, indicating that failing to engage the target degrades potency far more severely than slow ASO release during catalytic turnover. Moreover, although off-target burden correlates strongly with binding affinity, stratifying by hybridization strength shows that high off-target load still lowers knockdown among weak binders – where tighter binding should otherwise help – demonstrating that hybridization-dependent off-target is a real, potentially predictable effect, distinct from general hybridization stickiness.

Cellular and experimental context also shapes ASO performance in ways that sequence-only tools ignore. Because MAP-GAP is trained on within-experiment demeaned knockdown, variables that are constant within experiments (such as delivery route, assay conditions, cellular gene expression, and transcript half-life) cannot shift baseline predictions directly and can contribute only through interactions with ASO-level features. Their non-zero SHAP contributions (Figure 3a; Methods), exemplified by the drastic self-folding penalty under gymnosis (Figure 4a), show that these often-overlooked cellular and experimental factors interact directly with ASO biophysics and can substantially alter which candidates perform best, especially across cell types and assay protocols. MAP-GAP incorporates 31 such cellular and experimental context variables (26 expression and half-life, 5 delivery and assay).

Incorporating atomic-resolution molecular dynamics into large-scale ASO prediction also proved informative. By distilling 1,920 simulations of chemistry-specific duplexes into nearest-neighbor base-pair step lookup tables, MAP-GAP brings sequence- and sugar-dependent 3D geometry into a fast predictor. Combined with the published MD-derived 2’-MOE hybridization parameters [43], this demonstrates the value of molecular dynamics for uncovering structural determinants and opens the door to richer simulations that generate biophysical features *in silico* which are impractical to measure at scale *in vitro*.

This work has several limitations. Because training data are patent-derived and restricted to *in vitro* human cell lines, selection bias and *in vivo* generalization to animals and humans remain to be established. Within-experiment doses are constant, limiting dose-response calibration, and lower performance on non-standard gapmers likely reflects both their sparse representation (7% of the corpus) and chemistry-specific mechanics.

Furthermore, separating nuclear cleavage of unspliced primary transcripts from cytoplasmic cleavage of spliced RNAs remains an open challenge. Although an unspliced primary transcript is transcribed uniformly in the nucleus, spliced RNAs vary across alternatively spliced isoforms in both relative abundance and exon–exon connectivity, altering the local sequence context around the ASO target so that RNA accessibility, RBP occupancy, and other features differ across cell types. Capturing isoform-resolved folding and abundance across cell types will require dedicated transcript-level modeling; overcoming this challenge would directly disentangle nuclear versus cytoplasmic ASO activity, which has not yet been specifically addressed.

Future work could integrate dose-response and toxicity models, isoform-resolved targets and richer MD features. Taken together, interpretable design both clarifies the biophysics of gapmer activity and sets a new performance benchmark. MAP-GAP is an openly available tool for prioritizing gapmers and a step towards understanding the different determinants of RNase H1-mediated degradation.

## Methods

### Dataset and preprocessing

MAP-GAP was trained on the ASO Atlas [22], starting from the released OligoAI *in vitro* subset (2025-08-21 flank-50 release; 178,624 entries carrying sequence, chemistry, target gene, cell line, assay conditions, and qRT-PCR percent mRNA inhibition).

Targets were mapped to GRCh38.p13 and GENCODE release 38 [44]. Patent gene annotations (or *target_mrna* aliases when *target_gene* was blank, e.g. *PKK* to *KLKB1*) were canonicalized using a manually curated correction map built with Bowtie [45], *gffutils* v0.13 [46] and PyRanges v0.1.4 [47] as alignment diagnostics. All 24 flagged patent-versus-alignment conflicts (11,320 measurements) were resolved against the source patents (11 corrected, including 2,848 *UBE3A*-annotated entries reassigned to *SNHG14*; 11 retained; 2 dropped as unrecoverable), and 1,950 unannotated entries were recovered, yielding 37 reassigned gene labels (plus 4 dropped unresolvable or viral groups; 41 rows in Supplementary Table S2). Binding sites were located by exact reverse-complement match in the assigned pre-mRNA, and cell-line names were standardized (e.g. “A-431” to “A431”).

From the 178,624 entries (0 steric blockers, 0 missing inhibition), we sequentially removed entries with no resolvable human canonical gene (3,483; 3,255 targeting viral HBV and 228 from three unrecoverable patent tables; Supplementary Table S2), missing cell-line metadata (6,702; also lacking dose, density, and delivery), mixmers carrying multiple modified sugars or sugars other than 2’-MOE/cEt (17,707; excluded to simplify hybridization and duplex-shape modeling), and sequences not mapping exactly to the target pre-mRNA (6,964; largely ASOs targeting exon-exon junctions). Averaging replicates (identical across all non-inhibition fields; 515 rows consolidated) yielded 143,253 unique entries (132,561 sequences, 291 patents, 260 genes, 37 cell lines, 1,795 experiments).

### Composition

Reported inhibitions span 0-100% (median 45%; 13,240 [9.2%] floored at 0% in the original patents). No single gene × cell-line cohort exceeds 3.8% of the corpus (top five: 15.4%), whereas cell lines are concentrated (top five carry 69.2%: A431 29.3%, HepG2 12.6%, SH-SY5Y 11.5%, Hep3B 9.2%, A549 6.6%). Oligo lengths span 13-21 nt, dominated by 20-mers (56.8%) and 16-mers (39.3%).

Chemistry is dominated by 5-10-5 2’-MOE and 3-10-3 cEt gapmers, with PO linkages largely confined to the wings (Table 1), and rarely varies within an experiment: only 278 out of 1,795 experiments (15.5%) vary sugar or backbone pattern at all, only 40 (2.2%) mix both standard architectures (5-10-5 2’-MOE and 3-10-3 cEt), and 131 (7.3%) vary PO fraction. Delivery is recorded for 91.4% of measurements – electroporation (77,033; 53.8%), gymnosis (47,490; 33.2%), and lipofection (6,358; 4.4%) – with 12,372 (8.6%) unrecorded (“other”). Doses span 2 nM – 20 *μ*M (median 4 *μ*M for gymnosis and electroporation; 100 nM for lipofection) and are missing for 6.9% of rows, while seeding density is missing for 9.3% (13,279); overall 10.0% miss at least one assay field, which was retained as missing rather than imputed.

### Feature Engineering

Each candidate ASO is represented by 679 features grouped into 14 mechanistic families of Figure 3a (ordered below by SHAP contribution). Full derivations and missing-value handling are described in Supplementary Methods 1 and all 679 features are catalogued in Supplementary Table S1.

**1. Transcript context (47 features).** Binding sites are indexed by the midpoint of their first exact match in the GRCh38 / GENCODE v38 [44] canonical pre-mRNA and annotated for region membership (intron, exon, CDS, 5’/3’ UTR), transcript position, host exon/intron length, canonical and all-isoform start/stop codon distances, on-target sequence duplications, ±20-nt flanking GC content / AT skew, side-split and all-isoform splice-junction distances (linear, log, and signed log), predicted intronic branch points, and MaxEntScan [48] cryptic splice-site scores within ±50 nt.
**2. Self-structure and self-association (17 features).** Intra- and intermolecular ASO folding are captured via ViennaRNA 2.7.2 [31] whole-ASO RNA self-folding MFE, nearest-neighbor scans for the most stable Watson-Crick hairpin and perfect/mismatched homodimers (SantaLucia DNA stacking [49] with heuristic modified-sugar increments), and an explicit perfect-homodimer × gymnosis interaction term.
**3. Sequence and motifs (192 features).** Computed from the ASO sequence alone: one-hot base encoding across the 10 terminal nucleotides at each end (80 features, non-overlapping for short ASOs), gap-anchored regional dinucleotide enrichment across five gapmer zones (80 features), base counts / fractions and strand skews, repeat runs, Shannon entropies, dinucleotide diversity, purine-pyrimidine transitions, short palindromes, terminal GC clamps, flexible TA/AT fractions, and ASO length.
**4. Target accessibility (32 features).** Pre-mRNA local structure around the binding site is quantified with ViennaRNA 2.7.2 [31] in two complementary ways:
a. Multi-scale sliding window MFE (six window/flank scales plus terminal profile and spread).
b. *RNAplfold* ensemble opening energy across nine opening lengths (4-32nt) under 5’- and 3’- anchored windows, and intrinsic MFE of the isolated binding site.
**5. RBP binding (161 features)**. All 159 human RNA-binding proteins in ATtRACT [50] are scored across the target site plus 5-nt flanks via log-odds PWM scanning combined per protein by noisy-OR occupancy probability, alongside two window summaries (expected total bound RBPs and the entropy of occupancy of different RBPs).
**6. ASO:RNA duplex shape (90 features).** Nine dinucleotide base-pair step observables (hX, hY, hIncl, hTip, hRise, hTwist, Slide, Shift, Zp) defined in the standard reference frame [51] that passed nearest-neighbor predictability (*R*^2^ > 0.4) and non-redundancy screening across all chemistries (Supplementary Table S3) are looked up from our MD-derived 16-dinucleotide chemistry/junction tables (Molecular dynamics) and summarized by mean and spread across five gapmer regions (5’/3’ wings, gap, and 5’/3’ wing/gap junctions).
**7. Hybridization (18 features).** Nearest-neighbor on-target duplex free energies at 37℃ span unmodified DNA:RNA [52], DNA:DNA [49], phosphorothioate [53], cEt (modeled via LNA increments [54], [55]), and MD-derived 2’-MOE (MM-GBSA/PBSA [43]) parameters – both whole-ASO and split by 5’/3’ wings, omitting helix-initiation terms, plus whole-transcript RIsearch [40] Boltzmann hybridization energy and effective site counts, using DNA:RNA weights [52].
**8. Expression and half-life (26 features).** Per-cell-line mRNA abundances (*log*_2_ (*TPM* + 1)) from DepMap Public 25Q3 [56] capture target expression, canonical-isoform fraction, and 23 protein-proxy genes spanning RNase H1, uptake/endosomal trafficking, nuclear retention, heteroduplex competitors (e.g. *XRCC5/6*, *NONO*/ *SFPQ*), and *TLR9* signaling; baseline human mRNA half-lives come from TTDB [57] (cell-specific geometric mean with gene-level fallback, clipped at 48 h).
**9. RNase H1 cleavage motifs (12 features).** The DNA gap is scored against position-specific and dinucleotide *log*_2_ *FC* and *k_rel_* cleavage-preference matrices across three H-SPA constructs (R4a, R4b, R7) [8]. Note that the source study carries an Expression of Concern [58] identifying the assayed enzyme as *E. coli* RNase H rather than human RNase H1.
**10. Off-target burden (36 features).** Thermodynamic off-target search using our SIMD-accelerated RIsearch [40] rewrite (*pyrisearch_tauso*) sums Boltzmann partition weights *Z* across pre-mRNA at three score cut-offs (800, 1000, 1200), weighted by DepMap [56] expression as ∑ *ln* (1 + *TPM*) ⋅*ln* (*Z*) over the top 50/100/200 general and cell-line-specific genes (18 features), plus unweighted *Z* against four cytoplasmic rRNAs (and their sum) and *RNASEH1* (18 features).
**11. Chemistry (15 features).** Captures sugar-modification generation (DNA vs. 2’-MOE vs. cEt), block architecture, PS / PO counts and terminal/regional distributions across wings and gap, gap GC content and wing-minus-gap GC difference.
**12. Translational context (21 features).** For sites centered in the canonical CDS, ENC, cell-line specific DepMap [56] CAI (with pan-cancer fallback), and human GtRNAdb [59] tAI are computed via *codonbias* [60] over six in-frame spliced windows (±20 to ±70 nt) and the full CDS.
**13. Delivery and assay (5 features).** Delivery route indicators (gymnosis, lipofection, electroporation; missing if unrecorded), ASO dose (nM), and cell seeding density (cells/well).
**14. Toxicity and liability (7 features).** CpG and PS-CpG counts, TLR9 motif (GTCGTT), GGGG run count, maximum G4Hunter [61] G-quadruplex score, and 3’-end guanine-content/G-free-length indicators.

### Model

MAP-GAP predicts relative gapmer efficacy within an experiment by training on each ASO’s deviation from its experiment mean, subtracting the mean inhibition of its *custom_id* (the set of ASOs assayed together). This matches within-target ranking and removes between-experiment baseline shifts driven by dose, cell line, protocol, and laboratory. Compared against an identical model trained on raw knockdown across both narrow and wide hyperparameter search regimes, demeaning improved Spearman correlation on gene-grouped CV (0.5828 vs. 0.5731 wide) and the held-out test set (0.6151 vs. 0.6006 within experiments; 0.5464 vs. 0.5060 across cohorts; Supplementary Table S4). Because this gain extends from within experiment to cross-experiment cohort ranking, demeaning provides a consistently stronger ranking objective.

### Data splitting

For a like-for-like benchmark against OligoAI, we adopted its published patent-level split across the 291 patents: 230 patents (108,260 measurements; 75.6%) for training, 32 (13,311; 9.3%) for validation, and 29 (21,682; 15.1%) held out for testing. Our training set was the joint training + validation sets.

Because patents focus on specific targets, only 5 of 29 test genes appear in training (79.1% of the full 21,682-ASO test set, and 79.8% of the 21,041-ASO canonical benchmark, are on unseen genes). All 679 features are computed strictly from external physical and genomic resources without using knockdown labels, and the test set was held out throughout model selection. Within the combined training + validation pool (121,571 measurements, 236 genes) models were compared by repeated 3 × 5-fold (15-split) cross-validation grouped by canonical gene (scikit-learn GroupKFold plus two random gene orderings) to prevent target context leakage; simultaneous cell-line grouping is infeasible because five cell lines represent 69.2% of the data.

### Hyperparameter search and the deployed model

Nine XGBoost hyperparameters were tuned with Optuna [62] (TPE sampler, ≥ 300 trials per search, warm started from earlier iterations) minimizing 3 × 5-fold CV RMSE across narrow (max depth 3-8) and wide (max depth 4-18) regimes for both demeaned and raw targets (full search ranges and final configurations in Supplementary Table S4). The deployed model was trained with XGBoost 3.2.0 [25] (histogram tree construction) on train + validation using all 679 features: 9,829 trees, learning rate 0.00794, max depth 10, min child weight 53, subsample 0.962, colsample_bytree 0.172, gamma 18.8, L2 = 270, and L1= 15.6 (3 × 5-fold CV median within-experiment Spearman = 0.5828; CV RMSE = 19.12). To design ASOs for a new target, MAP-GAP tiles the pre-mRNA with a sliding window (defaulting to 20-mer 2’-MOE and 16-mer cEt gapmers, or custom architectures), computes all 679 features, flags toxicity liabilities and Bowtie-based off-target hits, and ranks candidates by predicted knockdown.

### Feature attribution and parsimony

Feature contributions on the held-out test set (*n* = 21,682) were computed via exact TreeSHAP (XGBoost *pred_contribs*; Figure 3a, b). Each family’s aggregate contribution is the mean across test ASOs of the absolute sum of its signed member SHAP values (allowing opposing within-family effects to cancel), whereas per-feature density uses mean absolute SHAP values without cancellation. Separately from the deployed 679-feature model, we evaluated feature redundancy by iterative step-down elimination: removing the lowest normalized-gain features (averaged over the 15 gene-grouped CV fits) five at a time from 679 to 100 and one at a time from 100 to 10 (207 subsets), refitting with deployed hyperparameters except adaptive *colsample_bytree* = *max*(0.172, *min*(1, 40/*n*)) so small subsets are not penalized. Each subset was refitted on train + validation across three seeds and scored on the full held-out test set (Figure 3c).

Two observations stand out from Figure 3a. First, family rankings are not simply driven by feature count: compact families such as self-structure (3.33 pp of predicted knockdown from 17 features) and target accessibility (2.92 pp from 32 features) outrank or match far larger families such as sequence & motifs (3.01 pp from 192 features) and RBP binding (2.53 pp from 161 features). Second, because the model is trained on knockdown demeaned within each experiment – where gene, cell line, dose, seeding density, delivery route, and often chemistry are constant – those variables can contribute only through interactions with ASO-level features. The contributions of expression & half-life (1.46 pp, 26 features) and delivery & assay (0.33 pp, 5 features) therefore show that the model has learned genuine context-dependent interactions.

### Evaluation

All performance metrics were computed on the held-out test set. Primary evaluation metrics are the median Spearman correlation (*ρ*) and squared Pearson correlation (*r*^2^, linear variance explained) between predicted and measured inhibition within each experiment (custom_id) and within each gene × cell-line cohort – a strict cross-experiment test, as 50.2% of measurements lie in cohorts spanning multiple architectures and 39.8% spanning multiple doses. Shortlist quality is measured by the median across experiments of the mean measured inhibition of each experiment’s top-5% picks (*k* = *max* (1, *round*(0.05*n*))). Experiments with zero variance in measured inhibition are excluded; correlation metrics require at least *m* scored ASOs per experiment (*m* = 3 for the canonical benchmark in Figure 2 [260/274 experiments, 21,017 of 21,041 ASOs]; *m* = 5 for model-selection and DNA evaluations [266/278 experiments, 21,682 ASOs]). Confidence intervals are 95% percentile intervals from 2,000 bootstrap resamples of experiments or cohorts.

### Molecular Dynamics

To generate sequence- and chemistry-dependent ASO:RNA duplex shape lookup tables without simulating every candidate, we simulated 384 purpose-designed 16-bp duplexes paired against complementary RNA across four uniform sugar states (2’-deoxy D:R, 2’-MOE M:R, cEt E:R, and RNA reference R:R; 48 sequences each) and four wing/gap junction states (5’-modified-to-DNA and DNA-to-3’-modified for both 2’-MOE and cEt; 192 gapmer duplexes, 6 per dinucleotide per junction).

Phosphorothioate (PS) linkages were omitted because each PS linkage creates a chiral stereocenter (2^15^-2^19^ stereoisomers per stereorandom gapmer); using standard phosphodiester backbones instead isolates sequence- and sugar-dependent duplex geometry, which still predicts knockdown of PS gapmers in cells (Figure 3a, b; Figure 4g). Canonical A-form models were built in NAB [63] with 5-methylcytosine on the ASO strand and modXNA [64] (commit 25bfe95) parameters for 2’-MOE and cEt, using OL21 [65] (DNA), OL3 [66] (RNA), and OPC water [67] (10 Å buffer, 150 mM NaCl) in AmberTools 25.2 / Amber 24 (pmemd.cuda) [68]. Following two-stage minimization, heating to 310 K, and 0.5 ns NPT equilibration (310 K, 1 bar, SHAKE [69], 2 fs timestep), each duplex was simulated for five independent 4 ns production replicates (1,920 trajectories total). Discarding the first 1 ns (1,500 frames retained per run), base-pair step parameters were extracted with CPPTRAJ *nastruct* [70] in the Olson reference frame [51], excluding two terminal steps per end to avoid fraying. Pooling interior steps into 16-dinucleotide tables per chemistry and junction state, nine of 13 step observables met nearest-neighbor predictability (*R*^2^ > 0.4 in every uniform state; ≥ 0.50 in junctions) and non-redundancy (|*r*| ≤ 0.90; Supplementary Table S3) and were mapped across five gapmer regions to yield 90 features (full protocol in Supplementary Methods 2).

### Competitor scoring

All tools were benchmarked on the held-out test partition restricted to the two canonical gapmer architectures (3-10-3 cEt 16-mers and 5-10-5 2’-MOE 20-mers) scored by OligoAI: 21,041 measurements across 28 genes, 274 experiments, and 30 gene × cell-line cohorts, with every tool returning a score for every ASO. The curated gene assignments (Dataset and preprocessing) were applied before evaluation so all methods are scored against identical target labels and inhibition measurements; OligoGym baselines were trained on the same curated split as MAP-GAP. Because the patent split separates genes imperfectly, five test genes (*C9orf72*, *GCGR*, *GHR*, *LRRK2* and *MALAT1;* 4,240 measurements across 59 experiments) also appear in training via unrelated patents; performance is reported separately for seen and unseen genes (Results).

### Tools and scoring

OligoAI [22] was run using the authors’ inference script and trained checkpoint, and bundled scaler, taking predicted inhibition as the score. OligoWalk [16] (RNAstructure [71]) was run on an 800-nt pre-mRNA window centered on each binding site in mode 2 (*-d -m 2 -s 2*: DNA parameters, partition-function target refolding), scoring four outputs separately (overall score, duplex free energy, ASO self-structure energy, and melting temperature). Sfold [15] was run on each binding site with 50-nt flanks, taking the mean single-strandedness probability across the site. PFRED [18] – widely used for ASO design [19] – was run in its released container, scoring both trained antisense predictors (partial-least-squares and support vector regression in *c_a_thermo* mode, fitted on 346 mostly first-generation PS-DNA ASOs across 30 AOBase targets [20]); miRanda [17] was run against the target pre-mRNA under strict seed pairing (score ≥ 50, energy ≤ 0), retaining the lowest hybridization energy per ASO (perfect-match alignment score depends solely on length and was excluded). For OligoGym [24], we trained baselines for all three sequence-and-chemistry featurizers (k-mers, one-hot, thermodynamic) on the identical train + validation split across four model families (ridge, KNN, random forest, XGBoost) and two targets (raw and demeaned inhibition), keeping the highest test-scoring model per featurizer (demeaned XGBoost in all three cases; test-set selection makes these baselines optimistic). All other tools were run at default settings without retraining on ASO Atlas data, none of the rule-based or AOBase-trained tools models sugar or backbone modifications, and all scores were oriented so higher values predict stronger knockdown (inverting OligoWalk’s overall score).

### Inclusion and confidence intervals

Under the *m* = 3 rule (Evaluation), 260 of 274 canonical test experiments (21,017 of 21,041 ASOs) and 29 of 30 gene × cell-line cohorts (21,040 ASOs) contribute to Figure 2a-e (3 rankable DNA experiments with *m* ≥ 5 in Figure 2f), with 95% bootstrap percentile CIs from 2,000 resamples of experiments or cohorts (noting clustering across 29 test patents; formal paired *P*-values across clustered experiments are omitted).

### Wet lab

#### ASO Selection and synthesis

For *MALAT1* (A549), we tested the three highest-ranked 20-mer 5-10-5 2’-MOE fully PS gapmers from MAP-GAP (version in use at selection; final model ranks 5, 9, and 186 of 8,810) against the three top-ranked OligoAI candidates (100 nM, lipofection). For *DIAPH3* (OVCAR-8, absent from the dataset), we selected 12 20-mer 5-10-5 2’-MOE gapmers (from 489,337 unique pre-mRNA 20-mers): four predicted-active fully PS (#1-4; three top overall non-overlapping plus top exonic), four predicted active with five PO wing linkages at positions 2, 3, 4, 16, and 17 (#5-8, chosen identically), and four fully PS gapmers ranked low (#9-10) or intermediate (#11-12). All ASOs (and scrambled controls) were synthesized by IDT; 2’-MOE cytosines were 5-methylated throughout, while DNA-gap cytosines were 5-methylated in *MALAT1* ASOs and unmethylated in *DIAPH3* and scrambled ASOs (Supplementary Tables S5-S7).

### Cell lines and culture conditions

A549 human lung adenocarcinoma cells (ATCC, CCL-185) and OVCAR-8 human ovarian carcinoma cells (Cellosaurus accession CVCL_1629), kindly provided by the Anat Globerson-Levin Laboratory at Ichilov Medical Center, were maintained in Dulbecco’s Modified Eagle Medium (DMEM) supplemented with 10% fetal bovine serum (FBS), 1% penicillin–streptomycin–nystatin, and L-glutamine. Cells were cultured at 37°C in a humidified atmosphere containing 5% CO₂. Cells were routinely passaged upon reaching approximately 80–90% confluence using trypsin-EDTA solution and subcultured according to their growth rates.

### ASO Transfection Procedure

ASO transfections were performed using Lipofectamine™ MessengerMAX Transfection Reagent (Thermo Fisher Scientific) according to the manufacturer’s protocol. One day prior to transfection, cells were seeded at a density of 2-3×10^5^ cells per well in a 24-well plate, corresponding to a final confluency of approximately 70–80% at the time of treatment. ASOs and Lipofectamine were diluted in Opti-MEM™ Reduced Serum Medium and combined to allow complex formation prior to addition to the cells. For transfection, 50 µL of the ASO-Lipofectamine complex was added to 450 µL of antibiotic-free culture medium in each well, resulting in a final volume of 500 µL per well and a final ASO concentration of 100 nM. Cells were incubated with the ASOs for 48 h prior to harvesting and downstream analysis. Experimental controls included Lipofectamine-only treated cells to assess nonspecific effects associated with the transfection procedure. ASO sequences are provided in the Supplementary Information.

### RNA Measurement

Total RNA was isolated using the Quick-RNA™ Miniprep Kit (Zymo Research, Cat. No. R1054) according to the manufacturer’s protocol. RNA concentration and purity were assessed using a NanoDrop spectrophotometer. cDNA was synthesized from up to 1 µg of total RNA in a 20 µL reaction using the qScript™ cDNA Synthesis Kit (Quantabio, Cat. No. 95047-100), according to the manufacturer’s protocol.

Quantitative PCR (qPCR) was performed using Fast SYBR™ Green Master Mix (Applied Biosystems, Thermo Fisher Scientific, Cat. No. 4385612) in a total reaction volume of 20 µL containing 10 µL of 2× Master Mix, forward and reverse primers at a final concentration of 0.5 µM each, <100 ng of cDNA template, and nuclease-free water. Reactions were run on a QuantStudio™ 5 Real-Time PCR System (Applied Biosystems). Thermal cycling consisted of an initial enzyme activation step at 95°C for 20 s, followed by 40 cycles of denaturation at 95°C for 3 s and annealing/extension at 60°C for 30 s. Primer sequences are provided in the Supplementary Information.

Relative expression was calculated per technical well as 2^−*Ct*^, averaged across three technical replicates, normalized to *ACTB* (primary) or *GAPDH* (Supplementary Figure S1) within each sample, and divided by the mean of that experiment’s lipofection-only controls (% inhibition = 100 ×[1 – relative ratio], negative values retained). Biological replicates from two independent experiments per gene were pooled after per-experiment normalization. Samples with absent reference-gene amplification were excluded (one MAP-GAP #2 replicate in *MALAT1* experiment 1 and the failed second replicate block of *DIAPH3* experiment 1), along with one scrambled outlier in *MALAT1* experiment 2 (∼1-cycle shift in both reference genes).

## Data availability

The original ASO dataset (before curation) that was used is archived at Zenodo https://zenodo.org/records/20794660 and also in the original GitHub of OligoAI (link in Zenodo). The exact feature set used for the model is stored at Zenodo (https://doi.org/10.5281/zenodo.24633887).

## Code availability

MAP-GAP is available at https://github.com/RedPenguin100/TAUSO under CC BY-NC 4.0. The version used for the analysis reported here is release v1.0.0. Our SIMD rewrite of RIsearch (pyrisearch_tauso) is available at https://github.com/RedPenguin100/risearch.

## Acknowledgements

We thank the Anat Globerson-Levin Laboratory at Ichilov Medical Center for kindly providing the A549 and OVCAR-8 cell lines and access to laboratory facilities, Professor Jack Cohen for helpful insights, and Professor Rodrigo Galindo-Murillo for guidance on the molecular dynamics analysis.

## Author contributions

Conceptualization, M.K. and T.T.; methodology, M.K., A.N., N.D., R.Z., I.E.G., M.L., T.T., and T.G.; software, M.K. and A.N. (molecular dynamics); formal analysis, M.K.; data curation, M.K. and M.L.; investigation, S.S., E.L., D.D., T.T., and G.A.; validation, S.S., E.L., D.D., and T.T.; resources, M.K., D.D., and T.T.; visualization, M.K.; project administration, M.K. and T.T.; supervision, T.T. and D.D.; writing–original draft, M.K.; writing–review and editing, M.K. and T.T.

