## Supplementary information for "A Comprehensive Biophysical-Machine Learning Framework for Understanding Antisense Oligonucleotide Activity for its Efficient Rational Design"

Corresponding author: tamirtul@gmail.com

    - Off-target burden ... 51
    - Sequence features ... 52
    - Toxicity features ... 54
    - Chemistry ... 55
    - Delivery and Assay ... 56
    - RBP binding ... 56
    - Expression & half-life ... 57
    - Duplex Shape ... 58
  - Supplementary Methods 2 - Molecular dynamics simulations ... 60
- Supplementary References ... 63

### Supplementary Table S1 – Definitions and missingness of the 679 model features

**Definitions of the 679 model features.** Features are grouped by mechanistic family; the family counts are those plotted in Figure 3a. Percentages are the fraction of the 143,253 measurements for which the feature is undefined, and the superscript refers to the numbered legend below the table. Feature names are the exact column names used in the released code (v1.0.0) and in the deposited feature matrix (DOI 10.5281/zenodo.24633887).

**Expression and half-life (26 features)**

| Feature | Definition | Units | Missing (%) | Missing (n) |
| --- | --- | --- | --- | --- |
| expr_target | Gene-level expression of the target gene | $log_2 (TPM + 1)$ | 8.86[1] | 12,695[1] |
| expr_target_canonical_fraction | Fraction of the canonical target transcript out of all the transcripts | $[0,1]$ | 8.86[1] | 12,695[1] |
| expr_rnase_transcript | RNASEH1 isoform mRNA expression | $log_2 (TPM + 1)$ | 8.86[1] | 12,695[1] |
| expr_<gene> | Gene-level expression of <gene> | $log_2 (TPM + 1)$ | 8.86[1] | 12,695[1] |
| halflife_value | Transcript half-life from the Transcriptome Turnover Database; fits with $R^2 < 0.7$ discarded, non-positive values removed, replicates aggregated by geometric mean, clipped at 48h. Cell-line specific where measured, otherwise gene-level geometric mean (all 260 corpus genes are present in TTDB). | hours | 0 | 0 |

Genes that are included in <gene>:

- Uptake and endosomal release - STAB1, STAB2, EGFR, AP2M1, EEA1, RAB5C, RAB7A, M6PR, ANXA2, STX5
- Innate sensing via TLR9 - TLR9, MYD88, UNC93B1, SEC23A, SEC31A, STX6
- Nuclear retention - SSB, NPM1
- Competition with RNase H1 for the heteroduplex - XRCC5, XRCC6, NONO, SFPQ

**Delivery and assay (5 features)**

| Feature | Definition | Units | Missing (%) | Missing (n) |
| --- | --- | --- | --- | --- |
| transfection_gymnosis | Indicator that the experiment used unassisted (gymnotic) uptake | {0,1} | 8.64[2] | 12,372[2] |
| transfection_lipofection | Indicator that the experiment used lipofection | {0,1} | 8.64[2] | 12,372[2] |
| transfection_electroporation | Indicator that the experiment used electroporation | {0,1} | 8.64[2] | 12,372[2] |
| volume_nm | ASO concentration in the culture medium | nM | 6.92[3] | 9,918[3] |
| density_cells_per_well | Seeding density of the assay | cells per well | 9.27[4] | 13,279[4] |

#### Toxicity (7 features)

| Feature | Definition | Units | Missing (%) | Missing (n) |
| --- | --- | --- | --- | --- |
| tox_g4hunter_max | Maximum G4Hunter score over a sliding window | score | 0 | 0 |
| tox_gggg_motif_count | Number of GGGG tracts | count | 0 | 0 |
| tox_3prime_g_fraction | Fraction of guanines among the four 3’-terminal bases | 0-1 | 0 | 0 |
| tox_3prime_g_free_len | Length of the guanine-free stretch at the 3’ terminus | nt | 0 | 0 |
| tox_cpg_count | Number of CpG dinucleotides | count | 0 | 0 |
| tox_cpg_ps_count | Number of CpG dinucleotides whose internal linkage is PS | count | 0 | 0 |
| tox_tlr9_gtcgtt | Number of occurrences of the human optimal CpG-B hexamer GTCGTT | count | 0 | 0 |

#### RNase H1 cleavage motifs (12 features)

| Feature | Definition | Units | Missing (%) | Missing (n) |
| --- | --- | --- | --- | --- |
| rnase_score_R4a_dynamic | Single-nucleotide score, R4a construct | $log_2$FC (fold change) | 0 | 0 |
| rnase_score_R4b_dynamic | Single-nucleotide score, R4b construct | $log_2$FC | 0 | 0 |
| rnase_score_R7_dynamic | Single-nucleotide score, R7 | $log_2$FC | 0 | 0 |

| | | | | |
|---|---|---|---|---|
| | construct | | | |
| rnase_score_dinucleotide_R4a_dinuc_dynamic | Dinucleotide score, R4a construct | $log_2$FC | 0 | 0 |
| rnase_score_dinucleotide_R4b_dinuc_dynamic | Dinucleotide score, R4b construct | $log_2$FC | 0 | 0 |
| rnase_score_dinucleotide_R7_dinuc_dynamic | Dinucleotide score, R7 construct | $log_2$FC | 0 | 0 |
| rnase_krel_score_R4a_krel_dynamic | Single-nucleotide score, R4a construct | k_rel (Relative rate constant) | 0 | 0 |
| rnase_krel_score_R4b_krel_dynamic | Single-nucleotide score, R4b construct | k_rel | 0 | 0 |
| rnase_krel_score_R7_krel_dynamic | Single-nucleotide score, R7 construct | k_rel | 0 | 0 |
| rnase_krel_dinucleotide_score_R4a_krel_dinuc_dynamic | Dinucleotide score, R4a construct | k_rel | 0 | 0 |
| rnase_krel_dinucleotide_score_R4b_krel_dinuc_dynamic | Dinucleotide score, construct R4b | k_rel | 0 | 0 |
| rnase_krel_dinucleotide_score_R7_krel_dinuc_dynamic | Dinucleotide score, construct R7 | k_rel | 0 | 0 |

#### Chemistry (15 features)

| Feature | Definition | Units | Missing (%) | Missing (n) |
|---|---|---|---|---|
| chem_1st_gen | Presence of first-generation chemistry (Measured by lack of sugar modifications) | {0,1} | 0 | 0 |
| chem_2nd_gen | Presence of second-generation chemistry (2’-MOE) | {0,1} | 0 | 0 |
| chem_3rd_gen | Presence of third-generation chemistry (cEt or LNA) | {0,1} | 0 | 0 |
| mod_sugar_block_count | Number of contiguous blocks of high-affinity sugar | count | 0 | 0 |
| mod_sugar_max_block_length | Length of the longest contiguous block of high-affinity sugar | nt | 0 | 0 |
| mod_sugar_gap_gc_content | GC content of the deoxy gap | [0,1] | 0 | 0 |
| mod_sugar_wing_gap_gc_d | GC content of the wings minus | [-1,1] | 0 | 0 |

| | | | | |
| --- | --- | --- | --- | --- |
| elta | that of the gap | | | |
| mod_ps_po_percentage | Fraction of linkages that are phosphodiester (not percentage, unlike name) | [0,1] | 0 | 0 |
| mod_ps_max_consecutive_po | Longest run of consecutive phosphodiester linkages | count | 0 | 0 |
| mod_ps_end_score | Length of the leading PS run plus the length of the trailing PS run in the same linkage string; in a fully PS ASO these are the same run and the value is twice the number of linkages | count | 0 | 0 |
| mod_ps_gap_count | Number of PS linkages within the longest deoxy gap; equals the total PS count for an all-DNA oligo and 0 for a fully modified one | count | 0 | 0 |
| mod_ps_wing5_count | Number of PS linkages in the 5’ wing | count | 2.12[5] | 3,044[5] |
| mod_ps_wing3_count | Number of PS linkages in the 3’ wing | count | 2.12[5] | 3,044[5] |
| mod_ps_frac_mod | Fraction of high-affinity-sugar positions carrying a PS linkage on their 3’ side | [0,1] | 2.12[5] | 3,044[5] |
| mod_ps_frac_dna | Fraction of deoxy positions (unmodified sugar) carrying a PS linkage on their 3’ end | [0,1] | 0 | 0 |

#### Hybridization (18 features)

| Feature | Definition | Units | Missing (%) | Missing (n) |
| --- | --- | --- | --- | --- |
| hybr_dna_rna_dg | Energies of the ASO/RNA duplex, simulating ASO weights as DNA | kcal/mol | 0 | 0 |
| hybr_dna_dna_dg | Energies of the ASO/RNA duplex, simulating ASO and RNA weights as DNA (useful for interactions) | kcal/mol | 0 | 0 |
| hybr_dna_dna_minus_dna_rna_dg | DNA/DNA - DNA/RNA interaction term | kcal/mol | 0 | 0 |
| hybr_ps_delta_dg | PS destabilization increment, summed over the PS linkages of the ASO | kcal/mol | 0 | 0 |
| hybr_ps_dna_rna_dg | DNA/RNA + PS_DELTA | kcal/mol | 0 | 0 |

| | | | | |
|---|---|---|---|---|
| | interaction term | | | |
| hybr_cet_dna_rna_dg | cEt increments (LNA parameters) added to the DNA/RNA baseline, whole nucleotide | kcal/mol | 61.95[6] | 88,739[6] |
| hybr_cet_wing5_dg | As above, over the 5’ wing only (0 when wing missing) | kcal/mol | 61.95[6] | 88,739[6] |
| hybr_cet_wing3_dg | As above, over the 3’ wing only (0 when wing missing) | kcal/mol | 61.95[6] | 88,739[6] |
| hybr_moe_md_gb_dg | 2’-MOE:RNA duplex energy from molecular dynamics, generalized-Born solvent | kcal/mol | 40.06[7] | 57,387[7] |
| hybr_moe_md_pb_dg | As above, Poisson-Boltzmann solvent | kcal/mol | 40.06[7] | 57,387[7] |
| hybr_moe_wing5_dg | 2’-MOE contribution over the 5’ wing (0 when missing) | kcal/mol | 40.06[7] | 57,387[7] |
| hybr_moe_wing3_dg | 2’-MOE contribution over the 3’ wing (0 when missing) | kcal/mol | 40.06[7] | 57,387[7] |
| on_target_total_hybridization_800 | Boltzmann sum over all RIsearch hits on the target transcript retained at score ≥800 | dimensionless | 0 | 0 |
| on_target_total_hybridization_1000 | As above, cut-off 1000 | dimensionless | 0 | 0 |
| on_target_total_hybridization_1200 | As above, cut-off 1200 | dimensionless | 0 | 0 |
| on_target_log_number_of_sites_800 | Natural log of the effective number of RIsearch sites on the target transcript (0 when one site dominates), cut-off 800 | ln(count) | 0 | 0 |
| on_target_log_number_of_sites_1000 | As above, cut-off 1000 | ln(count) | 0 | 0 |
| on_target_log_number_of_sites_1200 | As above, cut-off 1200 | ln(count) | 0 | 0 |

#### Target accessibility (32 features)

| Feature | Definition | Units | Missing (%) | Missing (n) |
|---|---|---|---|---|
| fold_mfe_win25_flank30_step4 | Local fold stability (ViennaRNA): windows folded independently, each MFE divided by its length and spread | kcal/mol/nt | 0 | 0 |

| | | | | |
| --- | --- | --- | --- | --- |
| | over the positions it covers, averaged over the target-site positions. Window 25, flank 30, step 4. | | | |
| fold_mfe_win40_flank30_step5 | Window 40, flank 30, step5 | kcal/mol/nt | 0 | 0 |
| fold_mfe_win55_flank60_step5 | Window 55, flank 60, step5 | kcal/mol/nt | 0 | 0 |
| fold_mfe_win70_flank60_step5 | Window 70, flank 60, step5 | kcal/mol/nt | 0 | 0 |
| fold_mfe_win100_flank120_step7 | Window 100, flank 120, step 7 | kcal/mol/nt | 0 | 0 |
| fold_mfe_win150_flank120_step10 | Window 150, flank 120, step 10 | kcal/mol/nt | 0.34[8] | 489[8] |
| fold_mfe_aso5end | Mean of the 40/30/5 MFE profile over the six terminal positions of the target site at the end contacted by the ASO’s 5’ terminus | kcal/mol/nt | 0 | 0 |
| fold_mfe_aso3end | As above, at the end contacted by the ASO’s 3’ terminus. | kcal/mol/nt | 0 | 0 |
| fold_mfe_std | Standard deviation of the 40/30/5 MFE profile across the target site | kcal/mol/nt | 0 | 0 |
| access_f60_sinf_u4_a5 | Site opening energy (RNAplfold): $-RT \ln(P(unpaired))$ for a 4-nt stretch, averaged over windows whose start lies inside the site, which therefore overhangs its 3’ edge. Folded with 60 nt flank, no base-pair span limit | kcal/mol | 0 | 0 |
| access_f60_sinf_u4_a3 | As above, but with windows whose end lies inside the site overhanging its 5’ edge instead | kcal/mol | 0 | 0 |
| access_f60_sinf_u6_a5 | Opening length 6, windows start inside the site | kcal/mol | 0 | 0 |
| access_f60_sinf_u6_a3 | Opening length 6, windows end inside the site | kcal/mol | 0 | 0 |
| access_f60_sinf_u8_a5 | Opening length 8, windows start inside the site | kcal/mol | 0 | 0 |
| access_f60_sinf_u8_a3 | Opening length 8, windows end inside the site | kcal/mol | 0 | 0 |
| access_f60_sinf_u10_a5 | Opening length 10, windows start inside the site | kcal/mol | 0 | 0 |

| | | | | |
| --- | --- | --- | --- | --- |
| access_f60_sinf_u10_a3 | Opening length 10, windows end inside the site | kcal/mol | 0 | 0 |
| access_f60_sinf_u13_a5 | Opening length 13, windows start inside the site | kcal/mol | 0 | 0 |
| access_f60_sinf_u13_a3 | Opening length 13, windows end inside the site | kcal/mol | 0 | 0 |
| access_f60_sinf_u16_a5 | Opening length 16, windows start inside the site | kcal/mol | 0 | 0 |
| access_f60_sinf_u16_a3 | Opening length 16, windows end inside the site | kcal/mol | 0 | 0 |
| access_f60_sinf_u20_a5 | Opening length 20, windows start inside the site | kcal/mol | 0.03[9] | 49[9] |
| access_f60_sinf_u20_a3 | Opening length 20, windows end inside the site | kcal/mol | 0.01[10] | 16[10] |
| access_f60_sinf_u26_a5 | Opening length 26, windows start inside the site | kcal/mol | 0.17[9] | 243[9] |
| access_f60_sinf_u26_a3 | Opening length 26, windows end inside the site | kcal/mol | 0.05[10] | 68[10] |
| access_f60_sinf_u32_a5 | Opening length 32, windows start inside the site | kcal/mol | 0.32[9] | 460[9] |
| access_f60_sinf_u32_a3 | Opening length 32, windows end inside the site | kcal/mol | 0.08[10] | 120[10] |
| access_f60_sinf_u6_aso5end | Opening energy of the single 6-nt window flush with the site end contacted by the ASO’s 5’ terminus | kcal/mol | 0 | 0 |
| access_f60_sinf_u6_aso3end | As above, at the end contacted by the ASO’s 3’ terminus | kcal/mol | 0 | 0 |
| access_f60_sinf_u6_a5_std | Standard deviation of the 6-nt opening energies over windows starting inside the site | kcal/mol | 0 | 0 |
| access_f60_sinf_u6_a3_std | Standard deviation of the 6-nt opening energies over windows ending inside the site. | kcal/mol | 0 | 0 |
| sense_internal_fold | Self-folding free energy of the target (sense) sequence | kcal/mol | 0 | 0 |

### Transcript context (47 features)

| Feature | Definition | Units | Missing (%) | Missing (n) |
| --- | --- | --- | --- | --- |
| struct_sense_in_intron | Binding-site center lies in a canonical intron | {0,1} | 0 | 0 |
| struct_sense_in_5utr | Binding-site center lies in the canonical 5’UTR | {0,1} | 0 | 0 |
| struct_sense_in_3utr | Binding-site center lies in the canonical 3’UTR | {0,1} | 0 | 0 |
| struct_sense_in_utr | Binding-site center lies in either canonical 3’UTR or 5’UTR | {0,1} | 0 | 0 |
| struct_sense_in_exon | Binding-site center lies in a canonical exon and **outside every UTR** | {0,1} | 0 | 0 |
| struct_sense_in_exon_non_exclusive | Binding-site center lies in a canonical exon, including UTRs | {0,1} | 0 | 0 |
| struct_sense_in_cds | Same as **in_exon**, but 0 for non coding | {0,1} | 0 | 0 |
| struct_sense_in_cds_non_exclusive | Same as **in_exon_non_exclusive** but 0 for non coding | {0,1} | 0 | 0 |
| structure_sense_start | Distance from the binding-site center to the 5’ start of the gene span | nt | 0 | 0 |
| structure_sense_start_from_end | Distance from the binding-site center to the 3’ end of the gene span | nt | 0 | 0 |
| structure_sense_start_norm | sense_start / (gene length) | [0,1] | 0 | 0 |
| structure_sense_start_from_end_norm | sense_start_from_end / (gene length) | [0,1] | 0 | 0 |
| structure_sense_dist_to_canonical_start | Distance from the binding-site center to the canonical start codon midpoint | nt | 3.96[11] | 5,676[11] |
| structure_sense_dist_to_closest_start | As above, but to nearest start codon across all isoforms | nt | 3.96[11] | 5,676[11] |
| structure_sense_dist_to_canonical_stop | Distance from the binding-site center to the canonical stop codon midpoint | nt | 3.96[11] | 5,676[11] |
| structure_sense_dist_to_closest_stop | As above, but to nearest stop codon across all isoforms | nt | 3.96[11] | 5,676[11] |

| | | | | |
|---|---|---|---|---|
| structure_sense_mrna_dist_to_canonical_stop | Distance from the binding-site center to the canonical stop codon **along the spliced mRNA** | nt | 58.53[12] | 83,847[12] |
| structure_sense_mrna_dist_to_closest_stop | All-isoform variant, along the spliced mRNA | nt | 58.53[12] | 83,847[12] |
| structure_sense_host_exon_log_length | ln(length) of the canonical exon containing the binding-site center | ln(nt) | 57.28[13] | 82,052[13] |
| structure_sense_host_intron_log_length | ln(length) of the canonical intron containing the binding-site center | ln(nt) | 43.87[14] | 62,851[14] |
| structure_sense_dist_to_splice_junction_exonic | Distance from the binding-site center to the nearest splice site junction (exon-intron boundary); defined for exonic sites only | nt | 57.36[15] | 82,164[15] |
| structure_sense_dist_to_splice_junction_intronic | Same as above, only for introns | nt | 43.87[16] | 62,851[16] |
| structure_sense_dist_to_closest_splice_junction | Distance from the binding-site center to the nearest splice site junction across all isoforms, intron/exon agnostic | nt | 0.08[17] | 112[17] |
| structure_sense_junction_logdist_exonic | ln(1+exonic junction distance) | ln(nt) | 57.36[15] | 82,164[15] |
| structure_sense_junction_logdist_intronic | ln(1+intronic junction distance) | ln(nt) | 43.87[14] | 62,851[14] |
| structure_sense_junction_logdist_closest | ln(1+ all-isoform junction distance) | ln(nt) | 0.08[17] | 112[17] |
| structure_sense_branch_point_offset | Distance of the predicted branch adenosine upstream of the intron’s 3’ splice site, found by scoring the yUAy consensus motif at every A in the 18-44 nt window before it and keeping the best one | nt | 45.07[21] | 64,566[21] |
| structure_sense_branch_point_score | Motif score of that branch adenosine, out of 4 | {1,2,3,4} | 45.07[21] | 64,566[21] |
| structure_sense_branch_point_strong_count | Number of candidates in the window scoring 4 | count | 43.87[14] | 62,851[14] |
| structure_sense_branch_point_signed_dist | Distance from the sense_start to that branch adenosine; positive where the target lies 5’ of it in transcript orientation | nt (signed) | 45.07[21] | 64,566[21] |
| structure_sense_branch_point_signed_logdist | Distance from the target to that branch adenosine; positive | signed log(nt) | 45.07[21] | 64,566[21] |

| | | | | |
|---|---|---|---|---|
| | where the target lies 5’ of its transcript orientation. | | | |
| structure_sense_cryptic_donor_max | Best 5’ splice-donor score among the 9-nt k-mers starting within 50 nt either side of the target | score | 0 | 0 |
| structure_sense_cryptic_acceptor_max | Best 3’ splice-acceptor score among the 23-nt k-mers in the same window | score | 0 | 0 |
| structure_sense_local_donor_mean | Mean donor score over that window | score | 0 | 0 |
| structure_sense_local_acceptor_mean | Mean acceptor score over that window | score | 0 | 0 |
| structure_sense_cryptic_donor_delta | Best local donor score minus the host intron’s own donor score - how competitive the strongest nearby cryptic site is against the real one | score | 43.87[14] | 62,851[14] |
| structure_sense_cryptic_acceptor_delta | The same as above, but for acceptor | score | 43.87[14] | 62,851[14] |
| structure_sense_junction_signed_logdist_exonic | Signed $ln\ (d + 1)$ to the nearest canonical-transcript intron boundary, for targets lying in an exon; positive where the junction lies 5’ of the targets’ center, and negative otherwise | signed log nt | 57.36[15] | 82,164[15] |
| structure_sense_junction_signed_logdist_intronic | The same but for targets lying in an intron | signed log nt | 43.87[14] | 62,851[14] |
| structure_sense_signed_dist_to_canonical_start | Distance from the target to the canonical transcript’s start codon; positive where the codon lies 5’ of the target | nt (signed) | 3.96[11] | 5,676[11] |
| structure_sense_signed_dist_to_canonical_stop | The same as above but for stop codon | nt (signed) | 3.96[11] | 5,676[11] |
| structure_sense_signed_dist_to_closest_start | The same, to the nearest start codon across all annotated isoforms rather than the canonical one | nt (signed) | 3.96[11] | 5,676[11] |
| structure_sense_signed_dist_to_closest_stop | The same, to the nearest stop codon across all annotated isoforms | nt (signed) | 3.96[11] | 5,676[11] |
| flank_gc_content_20 | GC content of the $\pm$20 nt pre-mRNA flanks around the target site | [0,1] | 0 | 0 |

| | | | | |
|---|---|---|---|---|
| flank_at_skew_20 | AT skew, $\frac{A-T}{A+T}$ over the same flanks as above | [-1,1] | 0 | 0 |
| on_target_duplication_exact | Number of exact copies of the binding site within the target gene | count | 0 | 0 |
| on_target_duplication_near1 | Number of copies within one mismatch within the target gene | count | 0 | 0 |

#### Off-target burden (36 features)

| Feature | Definition | Units | Missing (%) | Missing (n) |
|---|---|---|---|---|
| off_target_score_general_BOLTZ_n50_c800 | RIsearch score of the cumulative burden against a general gene set; Top 50 expressed genes, cut-off 800 | weighted log-sum score | 0 | 0 |
| off_target_score_general_BOLTZ_n50_c1000 | Same as above, cutoff 1000 | weighted log-sum score | 0 | 0 |
| off_target_score_general_BOLTZ_n50_c1200 | Same as above, cutoff 1200 | weighted log-sum score | 0 | 0 |
| off_target_score_general_BOLTZ_n100_c800 | Same as above, top 100 genes cutoff 800 | weighted log-sum score | 0 | 0 |
| off_target_score_general_BOLTZ_n100_c1000 | Same as above, top 100 genes cutoff 1000 | weighted log-sum score | 0 | 0 |
| off_target_score_general_BOLTZ_n100_c1200 | Same as above, top 100 genes cutoff 1200 | weighted log-sum score | 0 | 0 |
| off_target_score_general_BOLTZ_n200_c800 | Same as above, top 200 genes, cutoff 800 | weighted log-sum score | 0 | 0 |
| off_target_score_general_BOLTZ_n200_c1000 | Same as above, top 200 genes, cutoff 1000 | weighted log-sum score | 0 | 0 |
| off_target_score_general_BOLTZ_n200_c1200 | Same as above, top 200 genes, cutoff 1200 | weighted log-sum score | 0 | 0 |
| off_target_score_specific_BOLTZ_n50_c800 | RIsearch score of the cumulative burden against the target cell expression set; Top 50 expressed genes, cut-off 800 | weighted log-sum score | 8.86[1] | 12,695[1] |
| off_target_score_specific_BOLTZ_n50_c1000 | Same as above, cut-off 1000 | weighted log-sum score | 8.86[1] | 12,695[1] |
| off_target_score_specific_BOLTZ_n50_c1200 | Same as above, cut-off 1200 | weighted log-sum score | 8.86[1] | 12,695[1] |

| | | | | |
|---|---|---|---|---|
| off_target_score_specific_BOLTZ_n100_c800 | Same as above, top 100 genes, cut-off 800 | weighted log-sum score | 8.86[1] | 12,695[1] |
| off_target_score_specific_BOLTZ_n100_c1000 | Same as above, top 100 genes, cut-off 1000 | weighted log-sum score | 8.86[1] | 12,695[1] |
| off_target_score_specific_BOLTZ_n100_c1200 | Same as above, top 100 genes, cut-off 1200 | weighted log-sum score | 8.86[1] | 12,695[1] |
| off_target_score_specific_BOLTZ_n200_c800 | Same as above, top 200 genes, cut-off 800 | weighted log-sum score | 8.86[1] | 12,695[1] |
| off_target_score_specific_BOLTZ_n200_c1000 | Same as above, top 200 genes, cut-off 1000 | weighted log-sum score | 8.86[1] | 12,695[1] |
| off_target_score_specific_BOLTZ_n200_c1200 | Same as above, top 200 genes, cut-off 1200 | weighted log-sum score | 8.86[1] | 12,695[1] |
| off_target_single_RNASEH1_c800 | Boltzmann sum over RIsearch hits on the RNASEH1 pre-mRNA retained at score ≥800 | dimensionless | 0 | 0 |
| off_target_single_RNASEH1_c1000 | Same as above, cut-off 1000 | dimensionless | 0 | 0 |
| off_target_single_RNASEH1_c1200 | Same as above, cut-off 1200 | dimensionless | 0 | 0 |
| off_target_single_rRNA_18S_c800 | Same as above, target gene rRNA 18S, cut-off 800 | dimensionless | 0 | 0 |
| off_target_single_rRNA_18S_c1000 | Same as above, target gene rRNA 18S, cut-off 1000 | dimensionless | 0 | 0 |
| off_target_single_rRNA_18S_c1200 | Same as above, target gene rRNA 18S, cut-off 1200 | dimensionless | 0 | 0 |
| off_target_single_rRNA_28S_c800 | Same as above, target gene rRNA 28S, cut-off 800 | dimensionless | 0 | 0 |
| off_target_single_rRNA_28S_c1000 | Same as above, target gene rRNA 28S, cut-off 1000 | dimensionless | 0 | 0 |
| off_target_single_rRNA_28S_c1200 | Same as above, target gene rRNA 28S, cut-off 1200 | dimensionless | 0 | 0 |
| off_target_single_rRNA_5_8S_c800 | Same as above, target gene rRNA 5.8S, cut-off 800 | dimensionless | 0 | 0 |
| off_target_single_rRNA_5_8S_c1000 | Same as above, target gene rRNA 5.8S, cut-off 1000 | dimensionless | 0 | 0 |
| off_target_single_rRNA_5_8S_c1200 | Same as above, target gene rRNA 5.8S, cut-off 1200 | dimensionless | 0 | 0 |
| off_target_single_rRNA_5S_c800 | Same as above, target gene rRNA 5S, cut-off 800 | dimensionless | 0 | 0 |
| off_target_single_rRNA_5S_c1000 | Same as above, target gene rRNA 5S, cut-off 1000 | dimensionless | 0 | 0 |

| | | | | |
|---|---|---|---|---|
| off_target_single_rRNA_5S_c1200 | Same as above, target gene rRNA 5S, cut-off 1200 | dimensionless | 0 | 0 |
| off_target_single_rRNA_total_c800 | Interaction feature, sum of 4 rRNA off-target terms with cut-off 800 | dimensionless | 0 | 0 |
| off_target_single_rRNA_total_c1000 | Same as above, cut-off 1000 | dimensionless | 0 | 0 |
| off_target_single_rRNA_total_c1200 | Same as above, cut-off 1200 | dimensionless | 0 | 0 |

#### Translational context (21 features)

| Feature | Definition | Units | Missing (%) | Missing (n) |
|---|---|---|---|---|
| cai_score_20 | For coding exonic targets only, the CAI score over the binding site extended by ±20 flanks | score | 76.76[18] | 109,964[18] |
| cai_score_30 | Same as above but flank = 30 | score | 76.76[18] | 109,964[18] |
| cai_score_40 | Same as above but flank = 40 | score | 76.76[18] | 109,964[18] |
| cai_score_50 | Same as above but flank = 50 | score | 76.76[18] | 109,964[18] |
| cai_score_60 | Same as above but flank = 60 | score | 76.76[18] | 109,964[18] |
| cai_score_70 | Same as above but flank = 70 | score | 76.76[18] | 109,964[18] |
| enc_score_20 | For coding exonic targets only, the ENC score over the binding site extended by ±20 flanks | score | 76.76[18] | 109,964[18] |
| enc_score_30 | Same as above but flank = 30 | score | 76.76[18] | 109,964[18] |
| enc_score_40 | Same as above but flank = 40 | score | 76.76[18] | 109,964[18] |
| enc_score_50 | Same as above but flank = 50 | score | 76.76[18] | 109,964[18] |
| enc_score_60 | Same as above but flank = 60 | score | 76.76[18] | 109,964[18] |
| enc_score_70 | Same as above but flank = 70 | score | 76.76[18] | 109,964[18] |

| | | | | |
|---|---|---|---|---|
| tai_score_20 | For coding exonic targets only, the tAI score over the binding site extended by ±20 flanks | score | 76.76[18] | 109,964[18] |
| tai_score_30 | Same as above but flank = 30 | score | 76.76[18] | 109,964[18] |
| tai_score_40 | Same as above but flank = 40 | score | 76.76[18] | 109,964[18] |
| tai_score_50 | Same as above but flank = 50 | score | 76.76[18] | 109,964[18] |
| tai_score_60 | Same as above but flank = 60 | score | 76.76[18] | 109,964[18] |
| tai_score_70 | Same as above but flank = 70 | score | 76.76[18] | 109,964[18] |
| cai_score_global | CAI score over the full canonical CDS | score | 3.96[11] | 5,676[11] |
| enc_score_global | ENC score over the full canonical CDS | score | 3.96[11] | 5,676[11] |
| tai_score_global | tAI score over the full canonical CDS | score | 3.96[11] | 5,676[11] |

#### Sequence & motifs (192, including OHE and dinucleotide composition)

| Feature | Definition | Units | Missing (%) | Missing (n) |
|---|---|---|---|---|
| seq_a_count | Number of A nucleotides in the ASO | count | 0 | 0 |
| seq_c_count | Number of C nucleotides in the ASO | count | 0 | 0 |
| seq_g_count | Number of G nucleotides in the ASO | count | 0 | 0 |
| seq_t_count | Number of T/U nucleotides in the ASO | count | 0 | 0 |
| seq_gc_content | Fraction of GC nucleotides out of the ASO’s sequence | [0,1] | 0 | 0 |
| seq_gc_content_3prime_end | Fraction of GC nucleotides out of the ASO’s 3’-terminal window sequence | [0,1] | 0 | 0 |
| seq_purine_content | Fraction of purines (A, G) out of the ASO’s sequence | [0,1] | 0 | 0 |
| seq_terminal_gc_fraction | Fraction of the four terminal bases (first two | [0,1] | 0 | 0 |

| | | | | |
|---|---|---|---|---|
| | plus last two) that are G or C out of the ASO’s sequence | | | |
| seq_5_prime_clamp | The 5’-terminal base is G or C | {0,1} | 0 | 0 |
| seq_3_prime_clamp | The 3’-terminal base is G or C | {0,1} | 0 | 0 |
| seq_gc_skew | $\frac{\#G-\#C}{\#G+\#C}$ fraction from the ASO’s sequence | [-1,1] | 0 | 0 |
| seq_at_skew | $\frac{\#A-\#T}{\#A+\#T}$ fraction from the ASO’s sequence (T interchangeable with U) | [-1,1] | 0 | 0 |
| seq_keto_amino_skew | $\frac{\#K-\#M}{\#K+\#M}$ fraction from the ASO’s sequence, where K is G/T/U and amino is A/C | [-1,1] | 0 | 0 |
| seq_gc_skew_ends | GC-content difference between the 5’ and 3’ 5nt terminal windows | [-1,1] | 0 | 0 |
| seq_gc_longest | Longest consecutive G/C run, divided by sequence length | [0,1] | 0 | 0 |
| seq_at_rich_longest | Longest consecutive A/T/U run, divided by sequence length | [0,1] | 0 | 0 |
| seq_poly_pyrimidine_longest | Longest consecutive C/T/U run, divided by sequence length | [0,1] | 0 | 0 |
| seq_at_rich_run_count | Number of A/T/U runs over 4 nt, divided by sequence length | per-nt | 0 | 0 |
| seq_poly_pyrimidine_run_count | Number of C/T/U runs over 4nt, divided by sequence length | per-nt | 0 | 0 |
| seq_homooligo_count | Fraction of the ASO lying inside homopolymer runs of three or more identical bases | [0,1] | 0 | 0 |
| seq_cg_dinucleotide_fraction | Fraction of CG dinucleotides | [0,1] | 0 | 0 |
| seq_ta_dinucleotide_fraction | Fraction of TA/UA dinucleotides | [0,1] | 0 | 0 |
| seq_flexible_dinucleotide_fraction | Fraction of AT and TA dinucleotides | [0,1] | 0 | 0 |

| | | | | |
| --- | --- | --- | --- | --- |
| seq_ry_transition_fraction | Fraction of adjacent steps alternating between purine and pyrimidine | [0,1] | 0 | 0 |
| seq_entropy | Normalized Shannon entropy of single-base frequencies | [0,1] | 0 | 0 |
| seq_dinucleotide_entropy | Normalized Shannon entropy of dinucleotide frequencies | [0,1] | 0 | 0 |
| seq_dinucleotide_diversity | Number of distinct dinucleotides present, divided by 16 | [0,1] | 0 | 0 |
| seq_4_palindromic | Fraction of 4-nt windows that are palindromic | [0,1] | 0 | 0 |
| seq_6_palindromic | Fraction of 6-nt windows that are palindromic | [0,1] | 0 | 0 |
| seq_tandem_repeats_score | Count of 2-6 nt motifs repeating consecutively, normalized by length | per-nt | 0 | 0 |
| seq_dispersed_repeats_score | Excess occurrences of 2-6 nt motifs appearing more than once, not necessarily consecutively, per nucleotide of ASO length | per-nt | 0 | 0 |
| structure_sense_length | ASO length | nt | 0 | 0 |

##### One hot encoded (80/192 sequence features)

| Feature | Definition | Units | Missing (%) | Missing (n) |
| --- | --- | --- | --- | --- |
| ohe_pos<num>_<nuc> | One hot encoding of the <nuc> base in the <num> position, relative to the 5’ end of the ASO | {0,1} | varies[19] | varies[19] |
| ohe_3p<num>_<nuc> | One hot encoding of the <nuc> base in the <num> position, relative to the 3’ end of the ASO | {0,1} | varies[19] | varies[19] |

The nucleotides for ohe_pos and ohe_3p are A,C,G and T/U (T and U interchangeable), the possible positions for the numbers are 0,1,2,..9. In total 40 features for each end, and 80 features total.

##### Dinucleotide composition (80/192 sequence features)

| Feature | Definition | Units | Missing (%) | Missing (n) |
| --- | --- | --- | --- | --- |
| dinuc_<XY>_wing5 | Frequency of XY dinucleotide among the steps lying entirely within the 5’ wing, minus its frequency among the steps outside that region | $[-1,1]$ | 2.10[20] | 3,007[20] |
| dinuc_<XY>_wing3 | Frequency of XY dinucleotide among the steps lying entire within the 3’ wing, minus its frequency among the steps outside that region | $[-1,1]$ | 2.11[20] | 3,021[20] |
| dinuc_<XY>_gap | Frequency of XY among the steps lying entirely within the DNA gap, minus its frequency among the steps outside that region | $[-1,1]$ | 2.01[20] | 2,873[20] |
| dinuc_<XY>_j5 | 1 if the 5’ junction dinucleotide is XY and 0 otherwise, minus the frequency outside | $[-1,1]$ | 2.03[20] | 2,901[20] |
| dinuc_<XY>_j3 | 1 if the 3’ junction dinucleotide is XY and 0 otherwise, minus the frequency outside | $[-1,1]$ | 2.11[20] | 3,016[20] |

The dinucleotides for dinuc_<XY> features are all 16 possible dinucleotides: AA, AC, AG, AT, …, TC, TG, TT. In total, 80 features.

#### Self-structure and self-association (17 features)

| Feature | Definition | Units | Missing (%) | Missing (n) |
| --- | --- | --- | --- | --- |
| selfaso_hp_dg | Free energy of the best stem-loop the ASO folds into on its own; the stem may not contain a mismatch | kcal/mol | 0 | 0 |
| selfaso_hp_dg_per_nt | As above, divided by the ASO’s length | kcal/mol/nt | 0 | 0 |
| selfaso_hp_stem | Stem length of the above hairpin | nt | 0 | 0 |
| selfaso_hp_modpairs | Number of 2’-modified nucleotides in the above hairpin | count | 0 | 0 |
| selfaso_homodimer_perfect_dg | Free energy of the best | kcal/mol | 0 | 0 |

| | | | | |
|---|---|---|---|---|
| | Watson-Crick helix between the ASO and a second copy of itself, searched over every register; mismatches forbidden | | | |
| selfaso_homodimer_perfect_dg_per_nt | As above, divided by ASO length | kcal/mol/nt | 0 | 0 |
| selfaso_homodimer_perfect_helix | Helix length of the above dimer | nt | 0 | 0 |
| selfaso_homodimer_perfect_modpairs | Number of 2’-modified nucleotides in that helix, counting both strands | count | 0 | 0 |
| selfaso_homodimer_perfect_minus_hp | Dimer free energy minus hairpin free energy; negative where ASO prefers pairing with a copy of itself over folding onto itself. | kcal/mol | 0 | 0 |
| selfaso_homodimer_mismatched_dg | Free energy of the entire overlapping region at the best register, with mismatched pairs paying a cost instead of ending the helix. | kcal/mol | 0 | 0 |
| selfaso_homodimer_mismatched_dg_per_nt | As above, divided by ASO length | kcal/mol/nt | 0 | 0 |
| selfaso_homodimer_mismatched_len | Length of that overlap of the best mismatched dimer | nt | 0 | 0 |
| selfaso_homodimer_mismatched_nmm | Number of mismatched steps at the best mismatched dimer | count | 0 | 0 |
| selfaso_homodimer_mismatched_full_dg | Free energy of the entire ASO:ASO dimer, taking the entire length and not the best energy | kcal/mol | 0 | 0 |
| selfaso_homodimer_mismatched_full_nmm | Number of mismatched steps at the fully overlapped dimer | count | 0 | 0 |
| interaction_selfaso_homodimer_perfect_dg_gymnosis | Same as selfaso_homodimer_perfect_dg but only when gymnosis delivery is present, and 0 otherwise | kcal/mol | 0 | 0 |
| seq_internal_fold_rna | Self-structure $\Delta G$ of the ASO folded with RNA (Turner 2004) parameters, reads 5’ $\rightarrow$ 3’ with T mapped to U | kcal/mol | 0 | 0 |

#### Duplex Shape (90 features)

| Feature | Definition | Units | Missing (%) | Missing (n) |
| --- | --- | --- | --- | --- |
| shape_<obs>_wing5 | <obs>, 5’wing: mean | degrees or Å | 2.74[22] | 3,919[22] |
| shape_<obs>_wing5_spread | <obs>, 5’wing: spread (SD) | degrees or Å | 2.74[22] | 3,919[22] |
| shape_<obs>_gap | <obs>, DNA gap: mean | degrees or Å | 0.69[23] | 993[23] |
| shape_<obs>_gap_spread | <obs>, DNA gap: spread (SD) | degrees or Å | 0.69[23] | 993[23] |
| shape_<obs>_wing3 | <obs>, 3’ wing: mean | degrees or Å | 2.76[24] | 3,956[24] |
| shape_<obs>_wing3_spread | <obs>, 3’ wing: spread (SD) | degrees or Å | 2.76[24] | 3,956[24] |
| shape_<obs>_j5 | <obs>, 5’ junction: mean | degrees or Å | 2.72[25] | 3,894[25] |
| shape_<obs>_j5_spread | <obs>, 5’ junction: spread (SD) | degrees or Å | 2.72[25] | 3,894[25] |
| shape_<obs>_j3 | <obs>, 3’ junction: mean | degrees or Å | 2.76[26] | 3,952[26] |
| shape_<obs>_j3_spread | <obs>, 3’ junction: spread (SD) | degrees or Å | 2.76[26] | 3,952[26] |

There are nine observables for the duplex shape family. The three that have degrees as units are hincl, htip and htwist, and the rest have their units as Å: hy, hx, hrise, shift, slide, zp. All are across 5 gapmer regions (wing5, wing3, gap, j5, j3) and two statistics (mean, spread), giving $9 \times 5 \times 2 = 90$ features.

#### RNA binding proteins (RBP) (161 features)

| Feature | Definition | Units | Missing (%) | Missing (n) |
| --- | --- | --- | --- | --- |
| rbp_<protein>_aff_5 | Probability that the named protein occupies at least one site in the target window (binding site plus 5 nt of the pre-mRNA flank on each side) | [0,1] | 0 | 0 |
| rbp_interaction_total_5_generic | Sum of the 159 per-protein probabilities - the expected number of proteins occupying the site | expected count | 0 | 0 |
| rbp_diversity_global_5_generic | Shannon entropy of the 159 probabilities expressed as fractions of their sum; high when predicted binding is spread across many | Nats (natural log units of information) | 0 | 0 |

| | |
| --- | --- |
| | proteins, low when one dominates |

The proteins for the RBP are:

A1CF, ACO1, ADAR, AGO1, AGO2, AKAP1, ANKHD1, CELF1, CELF2, CELF4, CELF5, CELF6, CMTR1, CNOT4, CPEB1, CPEB2, CPEB4, CSTF2, DAZAP1, DDX19B, DDX58, DHX58, DHX9, EIF4A3, EIF4B, ELAVL1, ELAVL2, ELAVL3, ELAVL4, ENOX1, ERI1, ESRP1, ESRP2, F2, FMR1, FUS, FXR1, FXR2, G3BP1, G3BP2, GRSF1, HNRNPA0, HNRNPA1, HNRNPA1L2, HNRNPA2B1, HNRNPA3, HNRNPAB, HNRNPC, HNRNPCL1, HNRNPD, HNRNPDL, HNRNPF, HNRNPH1, HNRNPH2, HNRNPH3, HNRNPK, HNRNPL, HNRNPLL, HNRNPM, HNRNPU, IFIH1, IGF2BP1, IGF2BP2, IGF2BP3, IGHMBP2, KHDRBS1, KHDRBS2, KHDRBS3, KHSRP, LIN28A, MATR3, MBNL1, MSI1, NELFE, NONO, NOVA1, NOVA2, NUDT21, NXF1, OAS1, PABPC1, PABPC3, PABPC4, PABPC5, PABPN1, PCBP1, PCBP2, PHAX, PIWIL1, PPIE, PPRC1, PTBP1, PTBP2, PUM1, PUM2, QKI, RALY, RBFOX1, RBFOX2, RBM14, RBM24, RBM25, RBM28, RBM3, RBM4, RBM41, RBM42, RBM46, RBM5, RBM6, RBM8A, RBMS1, RBMS3, RBMX, RBMY1A1, RC3H1, RNASEL, SAMD4A, SART3, SF1, SFPQ, SNRNP70, SNRPA, SNRPB2, SRP14, SRP19, SRP54, SRP68, SRSF1, SRSF10, SRSF11, SRSF2, SRSF3, SRSF4, SRSF5, SRSF6, SRSF7, SRSF9, SSB, SUPV3L1, SYNCRIP, TARDBP, TIA1, TIAL1, TRA2A, TRA2B, TUT1, U2AF2, XPO5, YBX1, YBX2, YTHDC1, ZC3H10, ZCRB1, ZFP36, ZFP36L2, ZNF346, ZNF638, ZRANB2

[1] Missing values are due to the corresponding cell line having no expression profile in DepMap Public 25Q3 dataset. 12 cell line names carry no DepMap model identifier (12,564 measurements); two more, HK-2 and SW872, map to an identifier absent from the stranded expression matrix (131 measurements).

[2] Delivery is reported as “other”. The three delivery indicators are then set to NaN. On every other measurement, exactly one is set to 1 while the others are set to 0.

[3] Dose not reported. 184 of 1,795 experiments record no dose for any ASO, and no experiment has a dose for some of its ASOs and not others.

[4] Cell density per well not reported. 240 of 1,795 experiments report no density, in the same all-or-nothing manner as in dosage.

[5] The ASO has no wing-gap-wing structure; all-DNA with no sugar wings at all (2,873), missing 3’ sugar wing (143), or missing 5’ sugar wing (28).

[6] For ASOs that carry no cEt residue or mixed residues, we set the result as NaN.

[7] For ASOs that carry no 2’-MOE residue or mixed residues, we set the result as NaN.

[8] The 150-nt folding window does not fit. The target sits close enough to an end of the gene that the 120-nt-flanked cut-out around it is shorter than the window, so no window can be placed (489 measurements). The five other window sizes are 100 nt or less and are never affected.

[9] The target is too close to the 3' end of the gene span for a window that starts inside the site to fit: 49, 243 and 460 measurements for the windows of 20, 26 and 32 nt.

[10] The target is too close to the 5' end of the gene span for a window that ends inside the site to fit: 16, 68 and 120 measurements for the windows of 20, 26 and 32 nt.

[11] The target gene has no annotated CDS, so it has no start or stop codon and no coding sequence to score. All such measurements are in the two long non-coding genes *MALAT1* (2,905) and *SNHG14* (2,771), 5,676 in total.

[12] The distance is measured along the spliced mRNA, so it is defined only where the binding-site center falls in a canonical exon of a coding gene. It is NaN where the center is not in a canonical exon (82,052) or the site is in a canonical exon but the gene has no annotated CDS (1,795), 83,847 in total.

[13] The binding site center does not lie in a canonical exon, so there is no host exon. It lies in a canonical intron (80,402) or in unannotated sequence, in neither a canonical exon nor a canonical intron (1,650), 82,052 in total.

[14] The binding site center does not lie in a canonical intron, so there is no host intron and no intronic junction to measure to, no branch point and no host splice sites to compare with. It lies in a canonical exon (61,201) or in unannotated sequence (1,650), 62,851 in total.

[15] The distance is defined for exonic sites only. It is NaN for the 82,052 measurements whose center is not in a canonical exon, and for a further 112 that are exonic but lie in a gene with no splice junction in any annotated isoform - 82,164 in total.

[16] The binding-site center does not lie in a canonical intron (see note 14), so there is no intronic junction to measure to.

[17] The gene has a single exon in every annotated isoform, so no splice junction exists anywhere in it. All measurements are in NANOS1 (75) and CENPB (37), 112 in total.

[18] The score requires a reading frame, so it is defined only where the binding-site center lies in a canonical coding sequence, outside both UTRs.

[19] The position lies outside the half of the ASO its window covers. Each terminal window encodes only its own half, so the two never encode the same base twice: for a 13-nt ASO the 5’ window covers positions 0-6 and the 3’ window positions 0-5, together covering all 13 bases exactly once, and ohe_pos7 and ohe_3p6 onward are undefined. Exact missing are described in the table below:

| Position | End | Missing (%) | Missing (n) |
| --- | --- | --- | --- |

| | | | |
|---|---|---|---|
| 7 | 5' | 0.41 | 592 |
| 8 | 5' | 39.74 | 56,922 |
| 9 | 5' | 42.98 | 61,573 |
| 6 | 3' | 0.03 | 41 |
| 7 | 3' | 0.43 | 612 |
| 8 | 3' | 40.63 | 58,207 |
| 9 | 3' | 43.20 | 61,882 |

[20] The ASO has no such region. An all-DNA ASO has no gap and no wings (2,873); the wing and junction regions are also missing for ASOs without a wing on that side or with a wing too short to hold a complete step.

[21] The branch point belongs to the intron being spliced, so it exists only where the center lies in a canonical intron (note 14), and only where the 18-44 nt window upstream of the 3' splice site holds an adenosine: 62,851 measurements are not intronic and a further 1,715 lie in introns whose window holds none, 64,566 in total.

[22-26] The corresponding region does not exist for duplex shape features. ASOs with multiple disjoint DNA runs lack a single contiguous gap, leaving all five regions undefined – the sole cause of missingness for *gap* (23; 993), since all-DNA ASOs form a single contiguous gap. All-DNA ASOs (2,873) and single-gap ASOs lacking a 5’ (28) or 3’ (86) wing are additionally missing *j5* (25; 3,894) and *j3* (26; 3,952) respectively. A junction must have 1 nucleotide in the wing and one in the gap, requiring a single nucleotide in the wing, while a wing feature requires 2 nt, causing the difference between *j5* and *wing5*, and for 3’ respectively.

### Supplementary Table S2 – Gene-label corrections to the ASO Atlas

Gene-label corrections to the ASO Atlas. Aligned is the number of measurements whose ASO sequence is found by exact match within the assigned gene’s pre-mRNA - the same criterion used to locate binding sites. It falls short of measurements mainly for ASOs that span an exon junction, which have no contiguous match in the unspliced sequence.

Each corrected or excluded entry is assigned a category:

**Category -** the likely explanation for why the original label was wrong

- Mislabel - a valid symbol, but incorrect
- Rename - was the official symbol, but it was changed
- Alias - a real name, but not canonical
- Unannotated - no symbol / placeholder
- Unrecovered - we did not recover that piece of data

| Patent label | Assigned gene | Category | Evidence | Aligned | Measurements | Patent name | Link |
| --- | --- | --- | --- | --- | --- | --- | --- |
| UBE3A | SNHG14 | Mislabel | Patent targets UBE3A-ATS, the antisense part of SNHG14, to up-regulate *UBE3A* | 2,848 | 2,848 | US2021/0277397A1 | https://patents.google.com/patent/US20210277397A1/en |
| NRF1 | NKRF | Mislabel | Patent targeting the NF-$\kappa$B repressing factor | 74 | 78 | US2004/0110156A1 | https://patents.google.com/patent/US20040110156A1/en |
| NFKBIL1 | TONSL | Mislabel | Patent names NFKBIL2, since renamed to TONSL | 56 | 77 | US2003/0105040A1 | https://patents.google.com/patent/US20030105040A1/en |
| RASD1 | RASD2 | Mislabel | Patent claims RASD1, lists TEM2, which is an alias of RASD2; 0/77 of ASOs align to RASD1 vs 76 to RASD2 | 76 | 77 | US2004/0005706A1 | https://patents.google.com/patent/US20040005706A1/en |
| PTPRJ | PTPRF | Mislabel | Likely confusion, patent mentions PTPRF | 59 | 71 | US2004/0023905A1 | https://patents.google.com/patent/US20040023905A1/en |
| SFRS10 | TRA2B | Rename | - | 32 | 37 | US2003/0232977A1 | https://patents.google.com/patent/US20030232977A1/en |
| SENP2 | SUMO2 | Mislabel | Sentrin-2 is a historical name for SUMO2 | 28 | 37 | US2004/0110151A1 | https://patents.google.com/patent/US200401 |

| | | | | | | | |
|---|---|---|---|---|---|---|---|
| | | | | | | | 10151A1/en |
| SRC | CSK | Mislabel | Patent targets C-terminal Src kinase (CSK) and names c-src as its substrate | 36 | 37 | US2004/0101850A1 | https://patents.google.com/patent/US20040101850A1/en |
| BRCA2 | N4BP2L2 | Mislabel | Patent targets BRCA2 region transcription unit CG005, which is N4BP2L2 | 35 | 37 | US2004/0097442A1 | https://patents.google.com/patent/US20040097442A1/en |
| MAPK6 | MAPK12 | Mislabel | Patent targets ERK6; accession X79483 is MAPK12 | 24 | 37 | US2005/0153911A1 | https://patents.google.com/patent/US20050153911A1/en |
| THRAP3 | ZNHIT3 | Mislabel | Patent targets TRIP3=ZNHIT3; 0 of 37 align to THRAP3, 35 align to ZNHIT3 | 35 | 37 | US2004/0137441A1 | https://patents.google.com/patent/US20040137441A1/en |
| PKK | KLKB1 | Alias | - | 444 | 467 | US2017/0002359A1 | https://patents.google.com/patent/US20170002359A1/en |
| GCCR | NR3C1 | Alias | - | 148 | 148 | US2013/0150425A1 | https://patents.google.com/patent/US20130150425A1/en |
| Estrogen-responsive finger protein | TRIM25 | Alias | - | 73 | 78 | US2004/0110159A1 | https://patents.google.com/patent/US20040110159A1/en |

| | | | | | | | |
|---|---|---|---|---|---|---|---|
| KOX1 | ZNF10 | Alias | - | 72 | 78 | US2003/0232438A1 | https://patents.google.com/patent/US20030232438A1/en |
| ABC transporter MHC 1 | TAP1 | Alias | - | 73 | 78 | US2003/0134809A1 | https://patents.google.com/patent/US20030134809A1/en |
| HIP-1 protein interactor | IFT57 | Alias | Target is HIPPI, the HIP1 interactor = IFT57 - not HIP1 itself | 75 | 78 | US2004/0096834A1 | https://patents.google.com/patent/US20040096834A1/en |
| zinedin | STRN4 | Alias | - | 68 | 78 | US2004/0110701A1 | https://patents.google.com/patent/US20040110701A1/en |
| Cytokine-inducible kinase | PLK3 | Alias | Patent names PLK3; 0 ASOs align to PIM1, the other kinase with this description | 61 | 78 | US2004/0101857A1 | https://patents.google.com/patent/US20040101857A1/en |
| NAC | NLRP1 | Alias | - | 63 | 78 | US2003/0092648A1 | https://patents.google.com/patent/US20030092648A1/en |
| B7H | ICOSLG | Alias | B7-H2/ICOS ligand = ICOSLG | 66 | 78 | US2004/0102398A1 | https://patents.google.com/patent/US20040102398A1/en |
| PAZ/PIWI domain-containing | AGO3 | Unannotated | FLJ12765 = AGO3 | 67 | 78 | US2003/0232442A1 | https://patents.google.com/ |

| | | | | | | | |
|---|---|---|---|---|---|---|---|
| protein | | | | | | | patent/US20030232442A1/en |
| PPAR binding protein | MED1 | Alias | - | 72 | 77 | US2004/0101855A1 | https://patents.google.com/patent/US20040101855A1/en |
| Fetoprotein transcription factor | NR5A2 | Alias | - | 66 | 75 | US2004/0110143A1 | https://patents.google.com/patent/US20040110143A1/en |
| B-cell associated protein | PHB2 | Alias | - | 65 | 75 | US2003/0144224A1 | https://patents.google.com/patent/US20030144224A1/en |
| Endothelial differentiation gene 2 | LPAR1 | Rename | - | 67 | 72 | US2004/0092462A1 | https://patents.google.com/patent/US20040092462A1/en |
| jumonji | JARID2 | Rename | - | 33 | 37 | US2004/0097440A1 | https://patents.google.com/patent/US20040097440A1/en |
| E2-EPF | UBE2S | Alias | - | 32 | 37 | US2003/0232436A1 | https://patents.google.com/patent/US20030232436A1/en |
| FBP-interacting repressor | PUF60 | Alias | - | 32 | 37 | US2004/0096833A1 | https://patents.google.com/patent/US20040096833A1 |

| | | | | | | | |
|---|---|---|---|---|---|---|---|
| | | | | | | | /en |
| jerky-like 1 | JRKL | Alias | - | 37 | 37 | US2004/0097443A1 | https://patents.google.com/patent/US20040097443A1/en |
| kinesin-like 1 | KIF11 | Alias | - | 33 | 37 | US2010/0240738A1 | https://patents.google.com/patent/US20100240738A1/en |
| RE2 | GPR161 | Alias | G-protein-coupled receptor RE2 = GPR161 | 35 | 37 | US2004/0091871A1 | https://patents.google.com/patent/US20040091871A1/en |
| Human hypothetical protein 669 | KYAT3 | Unannotated | LOC56267 = KYAT3 (CCBL2/KAT3) | 23 | 37 | US2004/0102399A1 | https://patents.google.com/patent/US20040102399A1/en |
| LOC51249 | TMEM69 | Unannotated | Entrez 51249 is TMEM69 | 26 | 26 | US2004/0002150A1 | https://patents.google.com/patent/US20040002150A1/en |
| PKC (table 12) | PRKCE | Alias | Table 12 is PKC-$\varepsilon$ | 17 | 18 | US2003/0148989A1 | https://patents.google.com/patent/US20030148989A1/en |
| PKC (table 14) | PRKCZ | Alias | Table 14 is PKC-$\zeta$ | 14 | 16 | US2003/0148989A1 | https://patents.google.com/patent/US20030148989A1/en |
| PKC | PRKCD | Alias | Table 11 is | 12 | 15 | US2003/ | https://pa |

| | | | | | | | |
|---|---|---|---|---|---|---|---|
| (table 11) | | | PKC-$\delta$ | | | 0148989A1 | tents.google.com/patent/US20030148989A1/en |
| NAIP | *dropped* | Unrecovered | Only 3 of 76 ASOs align to NAIP; not recovered for this release | - | 76 | US2004/0102395A1 | https://patents.google.com/patent/US20040102395A1/en |
| RHO | *dropped* | Unrecovered | The patent targets a mutant allele that cannot be mapped to the GRCh38 human reference genome | - | 75 | US2018/0169131A1 | https://patents.google.com/patent/US20180169131A1/en |
| *missing* | *dropped* | Unrecovered | The patent targets ANGPTL3 but the annotations are missing, and 69/77 sequences do not map | - | 77 | US2013/0023579A1 | https://patents.google.com/patent/US20130023579A1/en |
| HBV | *dropped* | Unrecovered | Patent targets HBV (viral genome); excluded as the sole non-human target in the dataset | - | 3,255 | US2014/0107184A1<br>US2014/0357701A1<br>US2016/0046945A1 | https://patents.google.com/patent/US20140107184A1/en<br><br>https://patents.google.com/patent/US20140357701A1/en<br><br>https://patents.google.com/patent/US20160046945A1/en |

### Supplementary Table S3 - Screening of the 13 dinucleotide base-pair step parameters

| Observable | D:R NN | D:R GC | M:R NN | M:R GC | E:R NN | E:R GC | Result |
| --- | --- | --- | --- | --- | --- | --- | --- |
| hIncl | 0.90 | 0.00 | 0.84 | 0.00 | 0.72 | 0.01 | Kept |
| hTip | 0.79 | 0.00 | 0.73 | 0.03 | 0.71 | 0.03 | Kept |
| hRise | 0.85 | 0.07 | 0.78 | 0.03 | 0.64 | 0.08 | Kept |
| hX | 0.65 | 0.09 | 0.81 | 0.09 | 0.71 | 0.02 | Kept |
| hTwist | 0.52 | 0.02 | 0.90 | 0.00 | 0.69 | 0.00 | Kept |
| Shift | 0.50 | 0.02 | 0.53 | 0.00 | 0.82 | 0.01 | Kept |
| hY | 0.41 | 0.01 | 0.66 | 0.03 | 0.53 | 0.01 | Kept |
| Slide | 0.48 | 0.17 | 0.86 | 0.08 | 0.77 | 0.03 | Kept |
| Zp | 0.45 | 0.32 | 0.63 | 0.16 | 0.70 | 0.07 | Kept |
| Roll | 0.89 | 0.00 | 0.86 | 0.00 | 0.73 | 0.01 | Dropped (redundant with hIncl) |
| Tilt | 0.75 | 0.00 | 0.72 | 0.03 | 0.71 | 0.02 | Dropped (redundant with hTip) |
| Twist | 0.31 | 0.06 | 0.90 | 0.01 | 0.65 | 0.00 | Dropped ($R^2 < 0.40$ in D:R) |
| Rise | 0.47 | 0.31 | 0.72 | 0.15 | 0.34 | 0.07 | Dropped ($R^2 < 0.40$ in E:R) |

Screening of the 13 dinucleotide base-pair step parameters across the three uniform ASO:RNA duplex states. D:R, 2’-deoxy DNA:RNA; M:R, 2’-MOE:RNA; E:R, cEt:RNA. NN is the fraction of between-step variance ($R^2$) explained by the 16 dinucleotide means (computed on five-replicate averages per duplex position); GC is the composition control explained by the dinucleotide’s G+C count (three levels, 0, 1, 2). Parameters were retained if they met $R^2 > 0.40$ in every uniform state and were not redundant with a helical-frame counterpart ($|r| > 0.90$ across all three states): Roll and Tilt were dropped as redundant with hIncl and hTip ($|r| \geq 0.99$), Twist for

$R^2 < 0.40$ in D:R, and Rise for $R^2 < 0.40$ in E:R. All nine retained parameters also achieved $R^2 \geq 0.50$ across the four wing/gap junction states.

### Supplementary Table S4 – Model target comparison and hyperparameter optimization

| Model | CV RMSE | CV experiment Spearman | CV cohort Spearman | Test experiment Spearman | Test cohort Spearman |
| --- | --- | --- | --- | --- | --- |
| Demeaned / narrow | 19.137 | 0.5811 | 0.4356 | 0.6114 | 0.5448 |
| Demeaned / wide (deployed) | **19.119** | **0.5828** | **0.4362** | **0.6151** | **0.5464** |
| Raw / narrow | 24.153 | 0.5804 | 0.4354 | 0.5874 | 0.5148 |
| Raw / wide | 24.029 | 0.5731 | 0.4302 | 0.6006 | 0.5060 |

Supplementary Table S4a: *Training target comparison (demeaned vs. raw knockdown) across narrow and wide hyperparameter search regimes.* Models were evaluated by repeated 3 $\times$ 5-fold gene-grouped cross-validation on the training + validation pool ($n = 121{,}571$ ASOs, 236 genes) and on the held-out test partition ($n = 21{,}682$ ASOs; $m = 5$ ASOs /experiment). Experiment and cohort Spearman values are medians across experiments and gene $\times$ cell-line cohorts, respectively. CV RMSE is reported in percentage points of each model’s own target (demeaned knockdown for *Demeaned*, raw percent inhibition for *Raw*), so RMSE is directly comparable between search regimes within a training target but not across. Hyperparameter searches were run iteratively on earlier feature-set iterations; the Demeaned / wide configuration (bold) was selected for the deployed MAP-GAP model, achieving 0.6126 median within-experiment Spearman across all test designs when refitted on the final 679-feature set (Figure 3c).

| XGBoost parameter | Demeaned (narrow) | Raw (narrow) | Demeaned (wide) | Raw (wide) |
| --- | --- | --- | --- | --- |
| num_boost_round | 7,788 | 6,629 | **9,829** | 8,549 |
| learning_rate | 0.00691 | 0.00835 | **0.00794** | 0.0110 |
| max_depth | 8 | 8 | **10** | 18 |
| min_child_weight | 2 | 30 | **53** | 55 |

| | | | | |
|---|---|---|---|---|
| subsample | 0.803 | 0.698 | **0.962** | 0.632 |
| colsample_bytree | 0.2000 | 0.163 | **0.172** | 0.152 |
| gamma | 8.34 | 3.30 | **18.8** | 37.1 |
| reg_lambda | 58.5 | 44.9 | **270** | 397 |
| reg_alpha | 4.42 | 3.65 | **15.6** | 37.5 |

Supplementary Table S4b: *Winning XGBoost hyperparameters across training targets and Optuna search regimes (bold: deployed MAP-GAP configuration).* Four TPE searches ran on 48 parallel workers (300+ each), sampling learning_rate on a log-scale and all other parameters uniformly over the following narrow (wide) bounds: num_boost_round 2,000-8,000 (500-14,000), learning_rate 0.003-0.030 (0.0005-0.050), max_depth 3-8 (4-18), min_child_weight 1-60 (1-500), subsample 0.60-0.98 (0.40-1.0), colsample_bytree 0.15-0.70 (0.05-1.0), gamma 0-12 (0-40), reg_lambda 0-60 (0-400), and reg_alpha 0-10 (0-40).

### Supplementary Table S5 – MALAT1 wet-lab validation rankings and knockdown

| ASO | Start | Region | MAP-GAP rank (production) | OligoAI rank | Measured inhibition % (ACTB) | Measured inhibition % (GAPDH) |
|---|---|---|---|---|---|---|
| MAP-GAP #1 | 4,637 | exon | 5 | 24 | $73 \pm 14$ | $71 \pm 9$ |
| MAP-GAP #2 | 5,346 | exon | 9 | 669 | $67 \pm 7$ | $72 \pm 10$ |
| MAP-GAP #3 | 5,762 | exon | 186 | 400 | $89 \pm 3$ | $88 \pm 4$ |
| OligoAI #1 | 8,664 | exon | 205 | 1 | $-52 \pm 87$ | $-48 \pm 74$ |
| OligoAI #2 | 6,984 | intron | 117 | 2 | $-107 \pm 58$ | $-98 \pm 64$ |
| OligoAI #3 | 8,729 | exon | 426 | 3 | $-15 \pm 62$ | $-16 \pm 37$ |

Supplementary Table S5: *MALAT1 wet-lab validation rankings and knockdown in A549 cells.* Six 20-mer 5-10-5 2'-MOE gapmers (three prioritized by MAP-GAP and the top three ranked by OligoAI) were tested at 100 nM via lipofection (Methods).

Ranks reflect the deployed MAP-GAP model (out of 8,810 candidate 20-mers tiled across *MALAT1*) and OligoAI. Although the MAP-GAP candidates were originally selected using an earlier pre-deployment model version and subsequent pipeline updates shifted individual ranks (placing the three picks at #5, #9 and #186), the deployed model still ranks two of the three potent inhibitors within the top 10 and places all three active ASOs (>50% knockdown) ahead of OligoAI #1 (#205) and #3 (#426) (average precision 0.92 vs. 0.38 for OligoAI), whereas OligoAI ranks the three inactive ($\leq$ 0%) candidates #1-#3 while placing two of the three active inhibitors at #669 and #400. Measured inhibition is reported as mean $\pm$ SD across biological replicates normalized to *ACTB* or *GAPDH* relative to lipofection-only controls (one failed MAP-GAP #2 replicate and one scrambled outlier excluded; Methods).

### Supplementary Table S6 – DIAPH3 wet-lab validation rankings and knockdown

| ASO | Backbone | Group | Start | MAP-GAP rank (production / old) | Measured inhibition % (ACTB) | Measured inhibition % (GAPDH) |
| --- | --- | --- | --- | --- | --- | --- |
| 1 | full | high | 2,937 | 12 (1) | -27$\pm$26 | 20$\pm$20 |
| 2 | full | high | 70,661 | 14 (2) | 71$\pm$6 | 84$\pm$6 |
| 3 | full | high | 390,571 | 1 (3) | 61$\pm$11 | 78$\pm$17 |
| 4 | full | high (exonic) | 51,873 | 122 (35) | -30$\pm$11 | 36$\pm$37 |
| 5 | 5 PO | high | 333,138 | 41 (6) | 61$\pm$5 | 70$\pm$1 |
| 6 | 5 PO | high | 84,661 | 31 (7) | 40$\pm$12 | 55$\pm$9 |
| 7 | 5 PO | high | 71,602 | 3 (8) | 24$\pm$24 | 47$\pm$12 |
| 8 | 5 PO | high (exonic) | 498,107 | 20 (17) | 59$\pm$8 | 68$\pm$4 |
| 9 | full | low | 9,945 | 370,326 (376,967) | -10$\pm$26 | 39$\pm$23 |
| 10 | full | low (exonic) | 247,680 | 341,837 (310,561) | 29$\pm$20 | 67$\pm$11 |
| 11 | full | intermediate | 128,095 | 25,181 (31,039) | -74$\pm$47 | -21$\pm$21 |

| | | | | | | |
|---|---|---|---|---|---|---|
| 12 | full | intermediate | 86,006 | 119,900 (116,889) | 33±3 | 58±14 |

Supplementary Table S6: *DIAPH3 wet-lab validation rankings and knockdown in OVCAR-8 cells.* Twelve 20-mer 5-10-5 2'-MOE gapmers (eight fully PS, #1-#4 and #9-#12; four partial-PS carrying five PO wing linkages, #5-#8) were tested at 100 nM via lipofection (Methods). Ranks are reported out of 489,337 unique 20-mers tiled across the *DIAPH3* pre-mRNA for both the deployed model ("production") and the earlier pre-deployment model ("old"). Because full-PS and 5-PO backbones were scored separately across all candidates, ranks for ASOs #1-#4 and #9-#12 are directly comparable to one another but not to ASOs #5-#8, which were ranked separately. Measured inhibition is reported as mean ± SD across biological replicates normalized to *ACTB* or *GAPDH* relative to lipofection-only controls (Methods).

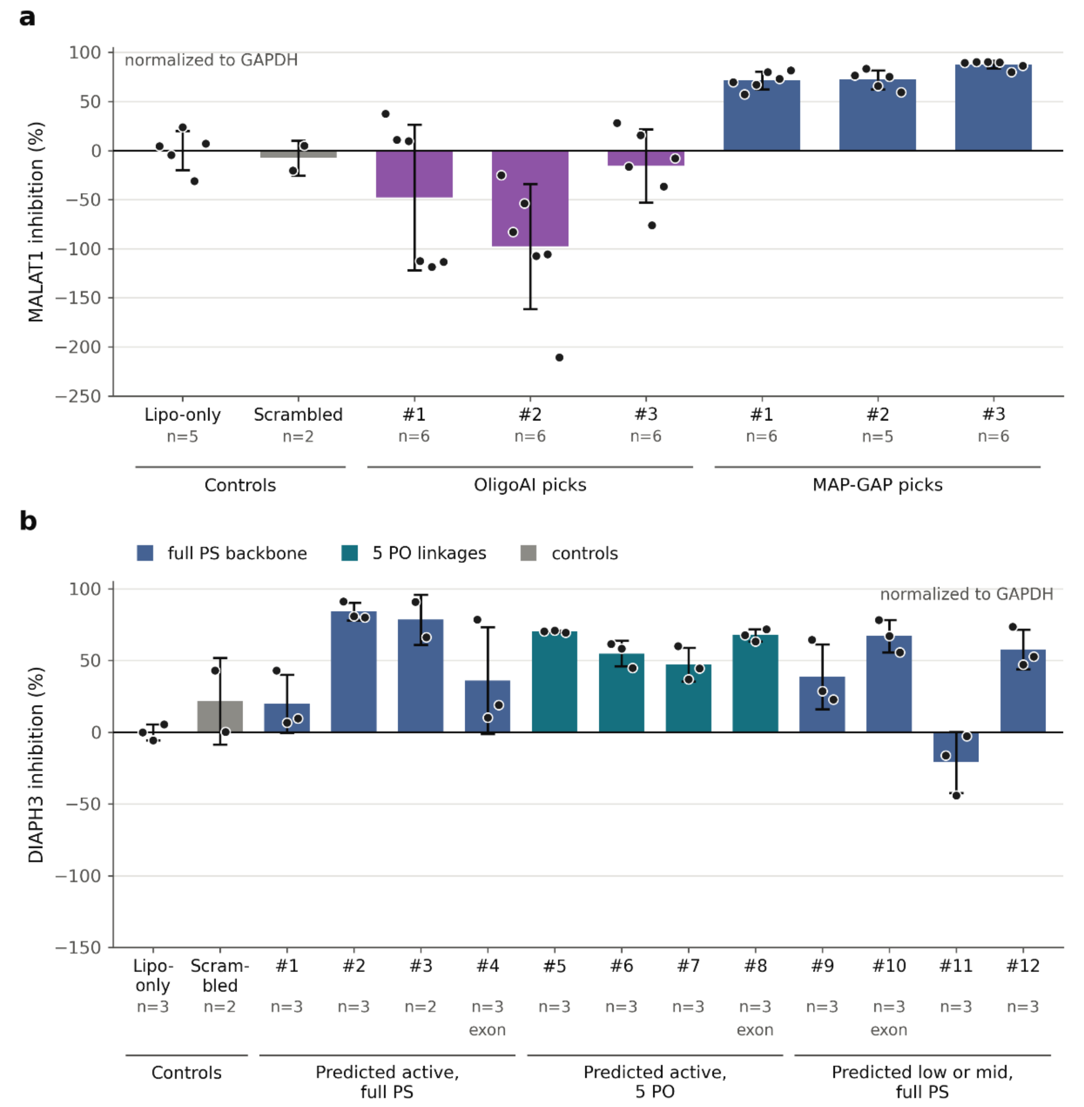

Supplementary Figure S1 – *Experimental validation of MAP-GAP-prioritized ASOs normalized to GAPDH*. Same as main Figure 6, normalized to *GAPDH* instead of *ACTB* for **(a)** *MALAT1* in A549 cells and **(b)** *DIAPH3* in OVCAR-8 cells (rank correlation with *ACTB*-normalized *DIAPH3* inhibition, Spearman $\rho = 0.96$; GAPDH normalization shows a uniform upward baseline shift relative to ACTB across treatments while preserving candidate ranking).

### Supplementary Table S7 - Wet-lab ASO and qPCR primer sequences

| Target | ASO | Backbone | DNA-gap 5mC | Sequence (5’ → 3’) |
|---|---|---|---|---|
| MALAT1 | MAP-GAP #1 | Full PS | Yes | GCCACTTCCTTT |

| | | | | |
|---|---|---|---|---|
| | | | | GCTCTGCA |
| MALAT1 | MAP-GAP #2 | Full PS | Yes | TCTCATTTATTT<br>CGGCTTCT |
| MALAT1 | MAP-GAP #3 | Full PS | Yes | CCTTAGTTGGC<br>ATCAAGGCA |
| MALAT1 | OligoAI #1 | Full PS | Yes | GCAGTTATATT<br>AGGTTCTCG |
| MALAT1 | OligoAI #2 | Full PS | Yes | GGAATGTTTCTT<br>GTCACTGA |
| MALAT1 | OligoAI #3 | Full PS | Yes | GTTAAGTTTTCA<br>GCAGTAGG |
| DIAPH3 | #1 | Full PS | No | GCCAACTTTAA<br>CAGGACTCA |
| DIAPH3 | #2 | Full PS | No | AGCCACTATTA<br>TGTACCTTG |
| DIAPH3 | #3 | Full PS | No | GCACAGGTTTT<br>TCTCTCAGT |
| DIAPH3 | #4 | Full PS | No | GTTCATTCTCTG<br>ACAGTGGC |
| DIAPH3 | #5 | 5 PO | No | GGTCATTTTTTG<br>GAACAATA |
| DIAPH3 | #6 | 5 PO | No | GTTCAATATTA<br>GGCTTTCCA |
| DIAPH3 | #7 | 5 PO | No | GGCAATTAGTA<br>TCAGTATCA |
| DIAPH3 | #8 | 5 PO | No | TGGCAATTTTAT<br>CTCAGAGT |
| DIAPH3 | #9 | Full PS | No | CCTAAGAAAGC<br>TTCAGAAAC |
| DIAPH3 | #10 | Full PS | No | GAAAAGAGCTC<br>AGGAAGATT |
| DIAPH3 | #11 | Full PS | No | GAGGTACAAGT<br>AGGCACATC |
| DIAPH3 | #12 | Full PS | No | TAGACTAGCCT<br>ATAAGGAGA |

| | | | | |
|---|---|---|---|---|
| Control | Scrambled | Full PS | No | ACGATGGTCCT<br>TCTTGTGAC |

Supplementary Table S7a. *Tested 20-mer 5-10-5 2’-MOE gapmer ASO sequences (5’→3’).* All 2’-MOE wing cytosines are 5-methylated. DNA-gap cytosines are 5-methylated in MALAT1 ASOs and unmethylated in DIAPH3 and scrambled ASOs. Full PS: all 19 linkages phosphorothioate. 5 PO: phosphodiester linkages at positions 2, 3, 4, 16, and 17 (5’ → 3’) and PS elsewhere.

| Gene | Forward primer (5’ → 3’) | Reverse primer (5’ → 3’) |
|---|---|---|
| MALAT1 | CACCGAAGGCTTAAA<br>GTAGGACA | GCTGACACTTCTCTTG<br>ACCTTAG |
| DIAPH3 | GATCAGACCTCATGA<br>AATGACTG | CTGAATCATAGACTC<br>TGCCAACCG |
| ACTB | CATGTACGTTGCTAT<br>CCAGGC | CTCCTTAATGTCACG<br>CACGAT |
| GAPDH | GGAGCGAGATCCCTC<br>CAAAAT | GGCTGTTGTCATACTT<br>CTCATGG |

Supplementary Table S7b. *qPCR primer pairs used in the wet-lab validation experiments (5’→3’). MALAT1* and *DIAPH3* are target genes; *ACTB* and *GAPDH* are reference genes.

### Supplementary Note 1 – Step-down parsimony feature selection

Under step-down gain elimination (Methods), the 40-feature model retains a held-out test median within-experiment Spearman correlation of 0.56 (0.50 at 20 features, 0.45 at 15, and 0.37 at 10) and spans **11 of the 14 mechanistic families** (only chemistry, translational context, and toxicity/liability have no member remaining by $K = 40$). Below are the 40 surviving features grouped by family, with the smallest feature count $n$ at which each feature is retained in parentheses. We did not continue after 10, so “(10)” means that the feature survived until the very last model. Feature definitions can be looked up in Supplementary Table S1.

- **Transcript context (10):** `structure_sense_dist_to_splice_junction_exonic` (10), `structure_sense_signed_dist_to_canonical_start` (10), `structure_sense_start_from_end` (10), `structure_sense_branch_point_signed_dist` (11), `structure_sense_signed_dist_to_closest_stop` (14), `structure_sense_junction_logdist_intronic` (20), `structure_sense_start` (22), `structure_sense_local_donor_mean` (28), `structure_sense_dist_to_closest_start` (30), `structure_sense_junction_signed_logdist_intronic` (35).

- **ASO:RNA duplex shape (5):** `shape_slide_wing5` (10), `shape_htip_j3` (23), `shape_hrise_gap_spread` (24), `shape_hincl_wing3_spread` (26), `shape_zp_wing5` (34).
- **RBP binding (5):** `rbp_igf2bp2_aff_5` (10), `rbp_hnrnpa1l2_aff_5` (12), `rbp_hnrnpll_aff_5` (32), `rbp_hnrnpu_aff_5` (33), `rbp_msi1_aff_5` (40).
- **Expression & half-life (4):** `expr_target_canonical_fraction` (10), `expr_xrcc5` (18), `expr_target` (25), `expr_egfr` (38).
- **Self-structure (4):** `selfaso_homodimer_mismatched_dg` (10), `selfaso_hp_dg_per_nt` (27), `selfaso_homodimer_perfect_dg` (37), `seq_internal_fold_rna` (39).
- **Hybridization (3):** `hybr_dna_dna_minus_dna_rna_dg` (10), `hybr_ps_dna_rna_dg` (16), `hybr_moe_wing5_dg` (19).
- **Target accessibility (3):** `fold_mfe_aso5end` (10), `access_f60_sinf_u13_a5` (13), `fold_mfe_win25_flank30_step4` (29).
- **RNase H1 motifs (2):** `rnase_score_dinucleotide_R4a_dinuc_dynamic` (15), `rnase_krel_dinucleotide_score_R4a_krel_dinuc_dynamic` (31).
- **Sequence & motifs (2):** `seq_gc_content` (10), `seq_entropy` (17).
- **Off-target burden (1):** `off_target_score_specific_BOLTZ_n100_c800` (21).
- **Delivery & assay (1):** `volume_nm` (36).

### Supplementary Note 2 – Vocabulary and abbreviations

#### Vocabulary

Key terms and dataset-specific conventions used throughout the manuscript and Supplementary Information are defined below.

**Branch point** - the branch point adenosine is a conserved adenine nucleotide located within an intron, typically 18 to 40 nucleotides upstream of the 3’ splice site, that acts as the nucleophile in the first catalytic step of the pre-mRNA splicing.

**Dinucleotide** - a pair of adjacent nucleotides within a strand, read 5’ to 3’; there are sixteen variants (AA, AC, AG, … TT).

**Junction** - If a gapmer contains a typical wing-gap-wing structure, a junction is the step where the sugar changes between neighboring nucleotides. For example, for a typical 2'-MOE gapmer: MMMMMddddddddddMMMMM, the dinucleotides of the Md and the dM sugars are the junctions.

**Gene / Pre-mRNA -** the gene’s full genomic span, introns included, read in the transcribed 5’ to 3’ orientation, used throughout as a stand-in for the unspliced primary transcript. “Pre-mRNA” is loose here, and also refers to non-coding genes.

**Mixmer** - defined as an ASO containing more than one type of high-affinity sugar chemistry.

**Gymnosis / free-uptake** - delivery of the ASO to the cell without external substances.

#### MAP-GAP specific

**Sense start -** the index of the 5’ most nucleotide in the target gene that makes contact with the ASO, with respect to the beginning of the annotated gene. If we could not assign the ASO to the target gene, we assign this as -1.

**Experiment** - a set of ASOs surveyed together from the ASO Atlas. The same dose, seeding density, target cell, target gene, and transfection method. Oftentimes the chemistry is constant, but not always (indexed by custom_id in the code).

**Cohort** - a set of ASOs from the ASO Atlas that share the same target gene and cell line. Those do not necessarily share the same experiment, and can mimic more experimental conditions.

**Chemical pattern -** A notation for the sugar modifications of a given ASO, where d represents deoxy sugar, M represents 2'-MOE, C is cEt, and L is LNA (although LNA is missing from the data).

**Linkage string** - A notation for the linkage modifications of a given ASO, where d represents a phosphodiester linkage and * represents a phosphorothioate.

**Missing / NaN / left missing** – undefined feature values are encoded as Not a Number (NaN) and handled natively by XGBoost as missing rather than imputed.

**Percentage point (pp) –** arithmetic difference between two percentages (e.g. moving from +40% to +50% would be +10 pp).

### Supplementary Note 3 – Selection of *DIAPH3* as a validation target

Diaphanous Related Formin 3 (DIAPH3) is a member of the Formin family of cytoskeleton-organizing proteins, and one of three human orthologs of the *Drosophila diaphanous* gene. A nucleation and elongation factor that assembles unbranched actin filaments, it is involved in a variety of cellular processes including cytokinesis, cell movement, endocytosis and chromosome segregation. *DIAPH3* is associated with autosomal dominant auditory neuropathy 1 (AUNA1), a genetic disease which causes progressive hearing loss leading to deafness. AUNA1, as well as other autosomal dominant genetic diseases which lead to hearing loss, is thought to be caused by overexpression or unregulated activation of *DIAPH3* or its paralog, *DIAPH1* [1].

One particular mutation in the 5' UTR of *DIAPH3*, c.-172G>A, was shown to be a direct cause of AUNA1 in an American family [2]. This mutation occurs within a conserved GC box element thought to be related to transcription regulation, and was demonstrated to cause 2-3 fold overexpression of *DIAPH3* mRNA.

To identify additional non-coding variants with potential effects on gene regulation, we screened GRChh38 ClinVar variants [3] using a pathogenicity prioritization model based on Enformer and CADD. For each variant, matched 196,608-bp reference and alternate genomic sequences were generated with the variant positioned at the center. Enformer predictions [4] were generated for both sequences in the forward and reverse-complement orientations, averaged across orientations, and summed over five 128-bp output bins centered on the variant. CAGE outputs were transformed as $\log_{10}(1 + prediction)$, and the alternate-minus-reference difference was calculated for each of 638 CAGE tracks. An XGBoost classifier [5] was trained on ClinVar variants labeled as pathogenic or benign to estimate the probability of pathogenicity from Enformer-derived track-difference features. This probability was combined with the CADD PHRED score [6] using logistic regression to produce a final pathogenicity prioritization score. Variants were retained if they had a final score of at least 0.99 and a maximum absolute CAGE difference greater than 1. The magnitude of each CAGE effect was also compared with that of all analyzed ClinVar variants in the same genomic-context category, with empirical $p$ values adjusted using the Benjamini-Hochberg procedure [7].

This screen prioritized the adjacent *DIAPH3* 5' UTR variant c.-173C>T (ClinVar ID 1686855; GRCh38 chr13:60163939G>A), which had a combined pathogenicity score of 0.9958 and a maximum positive CAGE difference of 2.548. This difference was significant relative to other promoter variants (empirical $p = 0.00158$; FDR-adjusted $p = 0.01245$), supporting a predicted positive transcriptional effect at the *DIAPH3* locus consistent with increased *DIAPH3* expression. The c.-173C>T variant was previously identified in a Spanish family suffering from AUNA1 [8], but the mechanism linking the mutation to the disease has yet to be studied. The possibility that the c.-173C>T mutation also causes overexpression of *DIAPH3* is consistent with the fact that it is located within the same GC box as the c.-172G>A mutation. Knockdown of *DIAPH3* may therefore be useful as a general approach to treating AUNA1, regardless of the causative mutation [9].

### Supplementary Methods 1 - Detailed feature engineering

We describe each candidate ASO with features that map onto the known and hypothesized biology of gapmer activity, grouped into mechanistic families of Figure 3a and defined one per subsection below. The goal is a model whose predictions can be read directly in terms of these features rather than the high-dimensional sequence embedding of a language model. Each feature is computed independently per candidate ASO and, where undefined, is left missing (NaN) rather than imputed - except for a few features (half-life, CAI) that fall back to a coarser estimate, as noted.

#### Transcript context features

Where an ASO binds along its target shapes its activity. RNase H1-competent gapmers are active in both the nucleus and the cytoplasm, so they cleave pre-mRNA as well as mature mRNA [10]; intronic sites are therefore accessible, but only transiently, since the intron is excised co-transcriptionally. We annotated each binding site with its position in the gene - the region it occupies, where it sits along the gene, the size of the exon or intron hosting it, and its distance to landmark features - and supplied these annotations to the model as candidate predictors of efficacy. Distances are genomic base pairs, introns included, unless stated otherwise, and features undefined for a given ASO are left missing rather than imputed.

**Binding-site mapping -** Each ASO carries a canonical gene assignment (Dataset and preprocessing). Within that gene the binding site was located in the pre-mRNA - the gene’s full genomic span in the transcribed 5’ → 3’ orientation, introns included - by the exact first match of the target sense sequence. Every feature below classifies the site by a single genomic coordinate, the center of the match, at offset $\lfloor \frac{L-1}{2} \rfloor$ from its 5’ end for an $L$-mer, rounding toward the 5’ side for even lengths. Reducing the site to one coordinate means every ASO receives exactly one region assignment even when its footprint spans a boundary.

**Region, position and landmark annotations.** 22 annotations describe where the site sits. Region membership is taken from the gene’s canonical transcript - the same transcript used for the codon-usage features - as binary flags for intron, 5’ UTR, 3’ UTR and any UTR. Because the untranslated regions lie inside the first and last exons, exonic and coding are not interchangeable: a site in the 3’ UTR is exonic but is never translated. Exon membership is therefore recorded in two forms, one set anywhere inside an exon and one set only outside every UTR - that is, over the coding portion - which agree everywhere except across the UTRs; a second pair repeats them with noncoding genes forced to zero, so that an exonic site in a lncRNA such as *MALAT1* is flagged exonic but not coding. Position is the offset of the site from each end of the gene span, raw and normalized by span length, since the same offset means something different in a 5-kb gene and a 500-kb one. Codon distances are measured to the start and stop codons of the canonical transcript and, separately, to the nearest codon of each type across all annotated isoforms, which makes them robust to which isoform is designated canonical; for the stop codon we additionally measure the distance along the spliced mRNA, defined only for exonic sites. Each codon distance is recorded both as a magnitude and as a signed value, since a site 100 nt upstream and 100 nt downstream sit in different regulatory contexts. These are exploratory annotations; each is defined in Supplementary Table S1.

**Host exon and intron size.** For a site inside an exon we record the log length of that exon, and for a site inside an intron the log length of that intron - two features each defined only on its own side, following the same convention as the junction distances below. Exon and intron lengths span several orders of magnitude, and host size sets the scale against which a distance to a junction should be read: 200 nt from a junction is mid-intron in a 400-nt intron and junction-proximal in a 40-kb one.

**Splicing context.** Junction proximity is the one location signal we expected to be mechanistically informative rather than exploratory: splicing in human cells is predominantly co-transcriptional [11] and splicing occurs on a timescale of minutes [12], so intronic sequence adjacent to a junction is short-lived; and junctions are focal points of protein occupancy, with the exon junction complex deposited 20-24 nt upstream of the exon-exon junction [13] and bound proteins known to render an ASO heteroduplex inaccessible to RNase H1 [14].

The first pair is the distance in nucleotides from the binding-site center to the nearest exon-intron boundary of the canonical transcript, recorded in two separate fields: an ASO receives a value in the field matching its side, exonic or intronic, and a missing value in the other. Zero is therefore unambiguous, and the model can fit an independent response on each side. The second pair is the same two quantities as $\ln(1 + d)$. The response varies over the first few hundred nucleotides, mostly on the intron side (Results, Figure 4d), whereas the distances themselves span nearly five orders of magnitude - to roughly 9 kb within exons and 150 kb within large introns - so on a linear scale almost all of the dynamic range lies where the response is already flat; the log form redistributes resolution into the near-junction range that carries the signal, and the offset keeps sites at distance zero defined. The third pair is a side-agnostic distance to the nearest junction across all annotated isoforms, raw and log-transformed. Because that set contains the canonical junctions this distance can never exceed the canonical one, and for a quarter of sites it is strictly smaller: sites that sit beside a boundary present in an alternative transcript but not the canonical one, which the canonical pair alone scores as junction-distant. The side-split log-distances are additionally recorded in signed form, so that the model can distinguish a site lying upstream of a junction from one lying downstream at the same separation.

These 8 features encode proximity only. They cannot separate the mechanisms that could produce a distance-dependent effect - co-transcriptional removal of the intron, occupancy by the spliceosome or the exon junction complex, or a shorter local lifetime of the nascent transcript - and we therefore treat the relationship they capture as an empirical one, examined in Results (Figure 4d).

**Branch point.** The junction distances above locate the splice site itself, but the spliceosome also engages the branch point, which lies a short distance upstream of the 3’ splice site and is bound by U2 snRNP during intron recognition [15]. It is therefore a distinct site of protein occupancy that a distance to the junction does not resolve. For each intron, we score every adenosine 18-44 nt upstream of the 3’ splice site against the motif yUAy (score 1-4; differing from the canonical yUnAy consensus) and keep the top candidate. We record the signed distance from the binding site to this branch adenosine (positive when the site lies 5’ of it) and its signed logarithm, together with the branch point’s own offset within the intron, its prediction score, and the number of strong branch points in the host intron - a site may sit near a weak predicted branch point that is never used, and the count distinguishes introns with one dominant branch point from those with several candidates.

**Local splice-site strength**. Distance says where a site is; it does not say whether the surrounding sequence is strongly or weakly recognized as a splice signal. We therefore record the mean predicted donor and acceptor strength in the neighborhood of the binding site, as a measure of how splice-active the local sequence is independently of its distance to an annotated junction.

**Cryptic splice sites.** Sequence that scores well as a splice signal is more likely to be occupied by splicing factors, even where it is not productively spliced, and bound proteins can render an ASO heteroduplex inaccessible to RNase H1 [14]. Using

MaxEntScan (maxentpy) [16], we score every 9-nt donor and 23-nt acceptor window starting within $\pm 50$ nt of the binding-site center, recording the window mean and maximum (4 features) and, for intronic sites, $\Delta$ = window maximum minus the host intron’s own canonical donor/acceptor score (2 features).

**Flanking composition.** Two features describe the sequence immediately surrounding the binding site rather than the site itself: the GC content and the AT skew which is defined as $\frac{\#A-\#T}{\#A+\#T}$ (T interchangeable with U), of the 20 nucleotides on either side. These capture compositional context that the site’s own sequence features do not.

**On-target multiplicity.** These features count how often the binding site recurs within the target gene: the number of exact copies and the number of copies within one mismatch.

All 47 features in this family, with their definitions, are listed in Supplementary Table S1.

#### Hybridization

Binding affinity between the ASO and its target is a fundamental determinant of antisense activity [17], but no single nearest-neighbor parameter set covers high-affinity sugar modifications together with a PS backbone in an RNA-bound context. The available sources are heterogeneous - experimental melting data for some modifications, molecular-dynamics estimates for others - and they do not share a reference state. Rather than collapse them into one total, which would mean summing quantities that are not physically commensurate, we give the model the components separately and let it learn how to weight them. All values are $\Delta$G at 37°C (310.15 K), summed 5’ → 3’ over overlapping dinucleotides.

**Unmodified baselines and backbone**. Two baselines are computed from the antisense sequence: the DNA/RNA hybrid [18], which is the duplex the ASO actually forms, and the DNA/DNA duplex [19]. DNA/DNA enters both as a feature in its own right and as the reference state of the sugar increments below, which were measured against a DNA target. We therefore also retain the DNA/DNA - DNA/RNA difference as an explicit reference-state bridge: a sequence-dependent term that lets the model relate DNA-referenced sugar weights to an RNA-bound duplex. For the backbone, a per-linkage destabilization increment derived from PS-versus-PO DNA/DNA melting data [20] is applied only at the linkages that are PS in each oligo’s pattern, and is supplied both alone and added to the DNA/RNA baseline.

**High-affinity sugars.** cEt is modeled with experimental LNA nearest-neighbor increments [21], [22] added to the DNA/RNA baseline; cEt and LNA are close structural analogs and no cEt-specific parameter set has been published. Because those increments were measured with the modified strand paired against a DNA target, transferring them to the A-form, RNA-bound wing assumes that relative nearest-neighbor patterns carry across the two structural contexts - an approximation, and the reason the reference-state bridge above is supplied alongside them. The same increments support LNA, but the ASO Atlas contains no LNA oligos, so no LNA feature enters the model. 2’-MOE is handled differently: the only available parameter set is derived from molecular-dynamics simulations of 2’-MOE:RNA hybrid duplexes [23] and gives absolute energies rather than increments, in two implicit-solvent variants. These are supplied as computed and are *never summed with the experimental weights*, since the two are not on a common scale.

**Wing partitioning**. A gapmer’s high-affinity sugars sit in two flanks around a central deoxy gap that recruits RNase H1, and the flanks need not contribute equally. Each sugar contribution is therefore computed over the whole oligo and, separately, over the 5’ and 3’ wings. The gap is taken as the longest contiguous deoxy run in the chemical pattern, which keeps the definition well posed for the non-canonical architectures present in the dataset, and each overlapping dinucleotide is attributed to the region containing its 5’ base, so the three regions partition the total exactly.

**Initiation and terminal terms are excluded** from every nearest-neighbor sum, including the terminal parameter of the PS model [20] that plays the role of a conventional initiation term. These corrections are confounded with terminal-base identity and oligo length and have no counterpart in the DNA/RNA baseline set, so imposing them would be reference-inconsistent; length and terminal composition reach the model directly through the sequence features instead.

**Whole-transcript on-target hybridization.** Finally, the thermodynamic search used for off-target burden (Off-target features) is also run against the ASO’s own target transcript at the three score cut-offs, recording both total Boltzmann hybridization energy and the log effective number of sites across the target pre-mRNA (6 features) to capture secondary binding on the target itself.

The 18 features in this family are listed in Supplementary Table S1.

#### Self-structure and self-association

An ASO that folds on itself or pairs with a second copy is less available to hybridize with its target [24]. We search three structures over the ASO: the most stable Watson-Crick (WC) hairpin; the most stable WC duplex between the ASO and a second copy of itself, over every window; and, at each window, the free energy of the entire overlapping region, with mismatches.

For each search we recorded the total and per nucleotide free energy, and when a structure was found - stem length and helix length. For the hairpin and the WC duplex we additionally count pairs involving a modified sugar, and we record the difference between the duplex and the hairpin energies.

Stacking energies are based on SantaLucia’s [19] unified DNA/DNA nearest-neighbor set at 37 ℃. Because complete self-pairing tables do not exist for modified sugars, each modified nucleotide contributes a heuristic stabilizing constant (-0.8 kcal/mol for 2’-MOE and -2.5 kcal/mol for cEt). Carrying a mismatched pair through a helix costs a constant 0.4 kcal/mol. Helix initiation and the hairpin loop penalty come from SantaLucia as well, and are chemistry blind.

Alongside the search we include the whole-ASO RNA self-folding MFE computed with ViennaRNA [25] (T reads as U) and an explicit delivery-conditional interaction [24], [26], [27]. (Palindrome proxies are grouped under Sequence features.)

**Delivery-conditional self-structure.** Free uptake requires the ASO to engage cell-surface proteins in order to enter the cell [26], [28] - a step that lipofection and electroporation bypass - and secondary structure reduces that engagement [27]. The mechanism has not been established: phosphorothioates sequestered inside an intramolecular fold may be less available to bind, and base-paired, rigid conformations may bind proteins less tightly than flexible single strands. We therefore supply an explicit interaction term: the ASO’s perfect-homodimer free energy taken under gymnotic delivery and set to zero otherwise, so that the model can fit a self-structure penalty specific to free uptake rather than one averaged across delivery routes.

The 17 features in this family are listed in Supplementary Table S1.

#### Target accessibility

An ASO must compete with the local structure of its target to hybridize, so a site sequestered in a stable stem is bound less readily than an open one [29], [30]. We describe this in two complementary ways: the stability of the local fold around the site (minimum free energy, MFE) and the energetic cost of holding the site itself unpaired so the ASO can hybridize to it (opening energy). Because the length scale of an occluding structure is not known a priori, each quantity is computed over several folding scales, and each scale enters the model as its own feature. Both quantities are additionally read at each end of the site and as a spread across it. Both are computed on the pre-mRNA sequence, with the target site padded by flanking context on either side.

**Local folding stability**. MFE was computed with ViennaRNA (2.7.2) [25] by a sliding-window procedure: overlapping windows are folded independently, each window’s MFE is divided by its length to give a per-nucleotide energy and spread evenly across the positions it covers, positions covered by more than one window are averaged, and the feature is the mean over the positions of the target site. Six configurations of window size, flanking context and step are used, spanning tight-local to long-range folding - 25/30/4, 40/30/5, 55/60/5, 70/60/5, 100/120/7 and

150/120/10 nucleotides (window/flank/step). More negative values indicate more stable local structure.

Three further features are taken from the 40/30/5 profile. Two are the mean over the six terminal positions at each end of the target site, one at the end contacted by the ASO’s 5’ terminus and one at the 3’ end. The third is the standard deviation of the profile across the target.

**Site opening energy.** Accessibility was computed with the RNAplfold routines of the ViennaRNA package [25]. Unlike MFE it is an ensemble quantity: the probability that a stretch of the target is unpaired is summed over every structure the folded region can adopt, each weighted by its Boltzmann factor, and is converted to the free energy needed to hold that stretch single-stranded as $-RT \ln P(unpaired)$, with $RT = 0.616$ kcal/mol at 37°C [31]. The target site is folded together with 60 nucleotides of flanking context on either side, and base pairs are not restricted to a maximum span, so the partition function covers the whole folded region.

Two axes vary within this family. Nine opening lengths: 4, 6, 8, 10, 13, 16, 20, 26 and 32 nucleotides - run from local single-stranded openings to stretches longer than the oligo itself. Each length is anchored twice: once at the 5’ end, overhanging past the 3’; and once at the 3’ end, overhanging past the 5’ edge instead. The two selections overlap while the window is shorter than the site and become disjoint once it is longer, so at 26 and 32 nucleotides they read different flanking sequences. Each feature is the mean opening energy over the windows its anchoring selects. Opening energy cost is non-negative, so lower values indicate a more accessible site.

Four further features are taken at a six-nucleotide opening length: a single window flush with each end of the target site, and the spread of the per-window opening energies across it under each anchoring.

**Target self-structure.** The self-folding free energy of the target (sense) strand at the binding site, folded with RNA parameters and no flanking context, as a measure of intrinsic local structure independent of the surrounding transcript.

The 32 features in this family are listed in Supplementary Table S1.

#### Translational context

This family tests a single hypothesis: that the translational state of the target region - how fast ribosomes traverse it and how densely they occupy it - modulates the accessibility of the binding site, and so how readily an ASO can hybridize and recruit RNase H1. Occupancy could act in either direction, sterically competing with hybridization or marking regions that are more open than a folding algorithm predicts, so these are supplied as exploratory predictors and the direction is left to the model. Both descriptions concern the target’s coding context rather than the oligonucleotide.

**Codon usage**. Three standard indices were computed with the codonbias package [32]: the effective number of codons (ENC) [33], the codon adaptation index (CAI) [34] and the tRNA adaptation index (tAI) [35], the last combining human tRNA gene copy numbers [36] with the yeast-derived wobble weights of dos Reis et al. [35]; Because they are defined on in-frame codons, they were evaluated on the spliced coding sequence of the target gene’s canonical transcript - the same annotation used for the transcript-context features - over local windows spanning the ASO footprint extended by $\pm 20$ to $\pm 70$ nucleotides in steps of ten, each aligned to the reading frame and clipped at the CDS boundaries, and over the full CDS as a gene-level summary: three indices across seven scopes, twenty-one features. Local indices are defined only for ASOs whose binding site lies within the canonical CDS. CAI additionally requires a reference set of highly expressed genes, which we built per cell line from the 300 most highly expressed genes in DepMap [37], falling back to a cancer-cell consensus reference where cell-line expression was unavailable.

The 21 features in this family are listed in Supplementary Table S1.

#### RNase H1 cleavage motifs

RNase H1 recognizes the geometry of an RNA:DNA hybrid rather than a specific sequence, but its cleavage is not uniform along the duplex: both the efficiency and the position of cleavage depend on which bases flank the bond being cut [38]. Because a gapmer recruits the enzyme only across its central DNA gap - the 2’-MOE or cEt flanks do not form a cleavable hybrid - we scored that gap against experimentally derived cleavage-preference matrices and supplied the scores to the model.

**Source matrices**. The matrices come from the high-throughput RNase H sequence-preference assay (H-SPA) of [38], in which randomized RNA:DNA hybrids were subjected to limited digestion and the surviving uncleaved molecules from treated and untreated samples compared by deep sequencing, giving the depletion or enrichment of each base at each position relative to the cut site. We used both the position-specific enrichment matrices and their dinucleotide counterparts, which capture local pairwise context, and both weighting matrices the authors report - the $log_2$ fold change and the relative processing rate $k_{rel}$ - for each of their three construct designs (R4a, R4b, R7). Three constructs, two encodings and two metrics give twelve features.

**Scoring window and flank masking.** Each matrix is applied to the target RNA, defined as the reverse complement of the ASO, and scoring is restricted to the DNA gap. For each ASO the longest contiguous deoxy run is identified and mapped onto the target as an interval; ASOs whose gap is shorter than eight nucleotides score zero.

Because a matrix window (12-16 positions, set by the matrix) typically exceeds the ~10-nucleotide gap, valid placements are those that fully span the gap, and where a matrix is shorter than the gap, placements fully contained within it are used instead. Within each placement, the score is the sum of the matrix weight at the aligned target bases; only positions overlapping the gap contribute, positions over the modified flanks contribute zero, the sum is divided by the full window length, and the feature is the maximum over valid placements.

**A caveat on the weights**. The authors subsequently issued an expression of concern [39], reporting that the enzyme, sold as recombinant human RNase H1, was in fact *E. coli* RNase H. The measured preferences were reproduced across two enzyme sources and two reaction buffers and so remain robust determinants of *E. coli* RNase H cleavage; what is no longer supported is their attribution to the human enzyme, not the preferences themselves. The assay also used a PO DNA strand, whereas therapeutic gapmers carry a PS backbone and modified flanks; the authors themselves note that the probed substrates have an unnatural structure, the R4a and R4b constructs carrying 2’-O-Me nucleotides in the cleaved strand. We therefore treat these matrices as empirical predictors rather than mechanistically human-specific quantities, retained because the underlying base preferences may still carry signal for human RNase-H-mediated cleavage.

The 12 features are listed in Supplementary Table S1.

#### Off-target burden

Hybridization-dependent off-target effects are usually discussed as a source of gapmer toxicity [40], [41], but they should also tax on-target activity: transcripts other than the target compete for the ASO, and because RNase H1 is rate-limiting [42], [43] off-target duplexes that occupy the enzyme reduce the potency of the intended one. We therefore model off-target burden as an efficacy feature rather than only a safety filter, computed against abundant cellular transcripts, against ribosomal RNA, and against the RNASEH1 transcript itself.

**Thermodynamic scoring.** Off-target potential is traditionally scored by mismatch-tolerant sequence comparison [44], [45] but sequence identity predicts hybridization poorly, and off-target potency tracks relative hybridization free energy more closely than mismatch count [46]. We therefore used pyrisearch_tauso (Code Availability), our C++ SIMD rewrite (~50x faster) of RIsearch [47] using Sugimoto DNA:RNA parameters (no G:U wobble, 0.3 penalty) reoriented to the ASO:RNA duplex configuration. This does not model the PS backbone or the sugar modifications, and is an approximation in that respect. Searches were run against the unspliced primary transcript of each gene - the genomic span, introns included - with hits retained above three RIsearch score cut-offs (800, 1000 and 1200), and the energies of the retained sites on a transcript aggregated into a Boltzmann sum, $Z_{gene} = \sum_i \quad exp\,(-\frac{E_i}{RT})$, with $RT =$0.616 kcal/mol at 37°C.

**Cumulative burden.** To summarize competition across the transcriptome we aggregated $Z$ over the most highly expressed genes in the cell, always excluding the ASO’s own target gene, as $S_{total} = \sum_{gene} \ln(TPM_{gene} + 1) \cdot \ln(Z_{gene})$. Expression values were back-transformed from DepMap’s $log_2\,(TPM + 1)$ to linear TPM for this sum. Both TPM and Z span many orders of magnitude, so logging each keeps the sum from being dominated by a single strong off-target or a single abundant transcript; transcripts with no hits above cut-off contribute zero. Two gene sets were used: a general set, pooled across cell lines and applied uniformly, and a specific set, taken from the most highly expressed genes of each individual cell line, left missing where expression data were unavailable. Each was computed over the 50, 100, and 200 most expressed genes and at each of the three score cut-offs. The two quantities combined here are measured on different molecular species: $Z$ is computed over the unspliced primary transcript, whereas TPM quantifies mature mRNA. The weight is therefore more appropriate for off-target sites in exons but overstates those in introns. Per-cell-line pre-mRNA abundance is not published by DepMap or any comparable resource, so mature abundance is used as a proxy for transcript availability.

**Single-transcript scores.** Two transcripts were scored individually, without expression weighting. Ribosomal RNA is scored separately because the mature rRNA species are absent from the GRCh38 assembly and depleted from the RNA-seq data used above, yet constitute the large majority of cellular RNA, so even weak per-copy affinity could sequester an appreciable fraction of the ASO; the four cytoplasmic species (18S, 5.8S, 28S and 5S) and their total are scored at each cut-off, using RefSeq [48] records archived at doi:10.5281/zenodo.21071791. The RNASEH1 transcript is scored on the hypothesis that an ASO partially hybridizing to it could lower enzyme availability and so reduce its own efficacy.

The 36 features in this family are listed in Supplementary Table S1.

#### Sequence features

These features are computed from the ASO sequence alone, with no reference to the target. They fall into three parts: a position-resolved encoding of the bases at each end of the ASO, a gap-anchored description of dinucleotide composition, and a panel of derived descriptors covering composition, repetitiveness, terminal context, and local flexibility. Composition and repeat descriptors are reported as length-normalized fractions, skews in $[-1,1]$, entropies rescaled to $[0,1]$; per-base counts are raw integers. The dinucleotide regions are defined by the DNA gap and so are the one part of this family that reads the chemistry.

**Position-specific base identity.** Duplex ends fray, nucleate pairing, and are the first point of contact for nucleases and for binding proteins, so the identity of individual bases near the termini may matter in ways that aggregate composition cannot express. We therefore one-hot encode the base at each of the first ten positions from the 5’ end and the first ten from the 3’ end - four indicators per position, eighty features total - leaving the interior of the oligonucleotide described only by the aggregate descriptors below for oligonucleotides exceeding 20 nt (which are rare in the corpus and sparsely sampled). Positions are counted inward from each terminus, so the encoding is comparable across the 16- and 20-mer architectures in the dataset; where an oligonucleotide is shorter than 20 nt, each base is encoded once by its nearest terminus (odd middle base assigned to the 5’ block) and unused inner positions are left missing (NaN).

**Regional dinucleotide composition.** Stacking, duplex stability and the sequence preferences of RNase H1 are properties of adjacent base pairs rather than of single bases, and a gapmer is not uniform along its length: cleavage occurs within the DNA gap, while the wings carry the modified sugars and make the first contact with nucleases and binding proteins. Where a dinucleotide sits relative to the gap may therefore matter, and this is the axis the terminal encoding above cannot express.

Wing length varies between ASOs, so we therefore describe composition against the gap boundary rather than against the termini. An ASO of length $L$ has $L - 1$ overlapping steps, each spanning two adjacent bases, and the longest DNA gap partitions these into five regions: the 5’ wing, the step crossing into the gap, the gap, the step crossing out, and the 3’ wing. For each region and each of the sixteen dinucleotides we take its frequency among that region’s steps minus its frequency among all steps outside the region - 80 features. Contrasting against the steps outside, rather than against the whole ASO, keeps a region from forming part of its own reference; by construction the sixteen values (one per dinucleotide) within a region sum to zero, so each feature expresses regional enrichment rather than absolute content. Where the contrast may not be formed, the feature is missing, such as in all-DNA oligos or wings shorter than 2 nucleotides.

**Composition and strand asymmetry.** Base composition sets the stability and melting behavior of the ASO-RNA duplex [18], and compositional asymmetry can bias folding and pairing. We include GC and purine content and the four raw per-base counts; three strand asymmetry skews (GC, AT and keto-amino) and the 5’-to-3’ difference in terminal GC content; and the CpG dinucleotide fraction, included because CpG content is associated with innate-immune activation [49]. The specific immunostimulatory motifs are scored separately under the liability features.

**Repetitiveness and complexity.** Specific repeated motifs are associated with reduced antisense activity [50], and low-complexity sequence is routinely excluded in ASO design because it accumulates perfect off-target matches [17], [51]. Repetition can also promote alternative structures. We measure runs of identical bases, the longest G/C run, tandem and dispersed repeats of short motifs, and - for AT-rich and for pyrimidine stretches - both the number of runs of four or more and the length of the longest run. We add compact measures that generalize these motif counts: the Shannon entropy of single-base and of dinucleotide frequencies, and how often neighboring bases switch between purine and pyrimidine. The entropies summarize in one continuous value the compositional skew that discrete low-complexity motifs capture only at a threshold [50]; the last counts pyrimidine-purine steps, the most deformable steps in duplex nucleic acid [52], and so tracks the local helical geometry that governs recognition of the heteroduplex by RNase H1 [53]. To our knowledge these particular encodings have not previously been evaluated against gapmer potency. Guanine runs and G-quadruplex motifs, which can directly reduce knockdown [50], are scored under the liability features.

**Terminal context and local flexibility.** The ends of the oligonucleotide influence the stability of the duplex termini and the nucleation of pairing: we record whether the 5’ and 3’ terminal bases are G or C, the GC content of the 3’-terminal pentamer, and the GC fraction of the four outermost bases. Separately, AT and TA dinucleotide steps stack weakly [54], contributing local flexibility. We record the fraction of AT or TA steps and, separately, the fraction of TA steps, a pyrimidine-purine step and the most deformable class in duplex nucleic acid [52]. We also include the oligonucleotide length and palindrome counts at two motif lengths (4 and 6 nt) as pattern proxies for self-complementarity.

The 192 features in this family are listed in Supplementary Table S1.

#### Toxicity features

These features flag motifs linked to known ASO safety liabilities - innate-immune stimulation, G-quadruplex formation and acute neurotoxicity - computed from the ASO sequence and, where the mechanism requires it, from the backbone pattern. Toxicity is a separate axis from potency: a sequence can be immunostimulatory and still silence its target efficiently. We therefore supply these as exploratory predictors of knockdown rather than expected ones, and treat whether any of them tracks efficacy as an empirical question. The exception is the G-quadruplex set, which can plausibly affect both, since self-aggregation removes oligonucleotides from the solution.

**Immune stimulation.** Unmethylated CpG motifs are immunostimulatory [49], through recognition by TLR9 [55]. We record three increasingly specific descriptors: the total CpG count; the count of CpG whose flanking linkages are PS - whole-molecule PS raises immunostimulation through improved stability and uptake, but TLR9 recognition itself favors a PO backbone at the CpG dinucleotide [56], so this feature records PS status at the CpG linkage and leaves the direction to the model;

and the count of the human-optimal CpG-B hexamer GTCGTT [57], characterized on PO backbone and therefore, like the CpG counts above, of uncertain relevance to PS gapmers.

**G-quadruplex and aggregation.** G-rich oligonucleotides can fold into G-quadruplexes and aggregate. We score the maximum G4Hunter [58] value over a sliding window and, as a complementary literal flag, the number of GGGG tracts, which a window mean can underweight; GGGG tracts are also empirically associated with low antisense activity [50], and runs of four or more guanines are routinely excluded at the design stage [45].

**Acute neurotoxicity.** Guanines near the 3’ end, and a short 3’-terminal G-free stretch, predict acute neurotoxicity after intracerebroventricular injection in mice [59]. We record the G fraction of the 3’-terminal bases and the length of the 3’-terminal G-free stretch.

The seven features in this family are listed in Supplementary Table S1.

#### Chemistry

Chemical modifications set an ASO’s hybridization affinity and nuclease resistance [60], its ability to recruit RNase H1 [61], and its protein binding [60], and their arrangement along the oligonucleotide shapes potency and tolerability. The MAP-GAP model focuses on sequence design rather than chemical design, and we use these features to let the model condition on the existing chemical architecture of a candidate, and not propose a new one. We encode each oligonucleotide of length $L$ by a per-nucleotide sugar string - $d$ for 2’-deoxyribose and $M$, $C$, or $L$ for the high-affinity sugars 2’-MOE, cEt and LNA - and by a per-linkage backbone string of $L - 1$ characters, * for PS and $d$ for PO, each linkage attributed to the nucleotide on its 5’ side, similar to the ASOptimizer notation [62]. Every feature below is a function of these two strings and, where noted, also of the sequence.

**Sugar architecture.** Three indicators flag the presence of each successive modification generation: first (2'-deoxy with a PS backbone), second (2’-MOE) and third (cEt or LNA). Two further descriptors summarize the layout - the number of separate modified blocks, two for a canonical gapmer, and the length of the longest such block.

**Backbone and its placement.** Three features describe the linkage pattern alone: the PO fraction, the combined length of the 5’- and 3’- terminal PS runs as a measure of exonuclease end-protection, and the longest contiguous PO run. Five more locate the PS within the gapmer architecture: their counts in the 5’ wing, the gap and the 3’ wing, and the fraction of the wing or gap nucleotides that are PS-linked, which captures a gap in which some linkages have been reverted to PO. Wing features are defined only for proper gapmers - both flanks contiguously modified around a contiguous deoxy gap - and are missing otherwise: the two wing counts and the modified-sugar PS fraction are undefined for the 3,044 measurements (2.1%) whose design lacks a wing on one or both sides. The gap count and the deoxy PS fraction are computed for every chemistry; for an all-DNA oligo the whole sequence is the gap, so the gap count equals the total number of PS linkages.

**Regional composition.** Two features combine the sequence with the chemical partition: the GC content of the DNA gap, and the difference in GC content between the wings and the gap.

The 15 features in this family are listed in Supplementary Table S1.

#### Delivery and Assay

Efficacy measured in a cell culture depends not only on the ASO but on how it was delivered and under what conditions. We encode the delivery route as three indicators - gymnosis (free uptake), lipofection and electroporation - with experiments whose route is unrecorded, or reported as “other”, left missing on all three; and two continuous assay variables, the ASO concentration in nanomolar and the seeding density in cells per well.

The five features in this family are listed in Supplementary Table S1.

#### RBP binding

A protein already bound at the target site may block hybridization or prevent RNase H1 from engaging the duplex. We therefore estimated, for each ASO, the predicted occupancy of sequence-specific RBPs over its binding site. Motifs were taken from ATtRACT [63] for all 159 human RBPs it contains, using every motif reported for each protein, with no information-content filtering applied.

**Scoring**. Each motif was parsed as a position-probability matrix and converted to a log-odds matrix against a uniform background (0.25 per base, with a small pseudocount added to the motif probabilities). The matrix was scanned across the target window - the sense pre-mRNA spanning the ASO-targeted site, extended by five nucleotides on each side so that motifs overlapping either boundary are scored. Writing the window sequence as $x_1, \ldots, x_L$ with each nucleotide indexed 0-3, and the $\log_2$-odds matrix of motif $m$ as $W_m$ (of size $4 \times l_m$ where $l_m$ is the motif length), the placement of motif $m$ starting at window position $k$ has score: $s_{mk} = \sum_{u=1}^{l_m} W_m[u, x_{k+u-1}]$ summing the matrix over its own positions $u$. Each placement score is mapped to a per-site occupancy probability, $o_{mk} = \frac{1}{1+2^{-s_{mk}}}$ and the per-RBP feature is the probability that the protein occupies *at least one* site, taken as a noisy-OR over every placement of every motif assigned to it: $p_{RBP} = 1 - \Pi_{m=1}{}^{M} \Pi_{k=1}{}^{L-l_m+1} (1 - o_{mk})$, where $M$ is the number of motifs. The product is evaluated as $\sum \ln(1 - o_{mk})$ and exponentiated, which keeps the value stable when individual occupancies approach one.

**Window summaries.** Two further features describe the window as a whole: the total binding, the sum of the 159 per-RBP probabilities and hence the expected number of proteins occupying the site; and the occupancy diversity, the Shannon entropy of those probabilities expressed as fractions of their sum, high when predicted binding is spread across many proteins and low when one dominates.

These are sequence-based predictions of occupancy rather than measurements, and carry no cell-type information - the same site scores identically in every cell line. The 161 features in this family are listed in Supplementary Table S1.

#### Expression & half-life

Efficacy is shaped not only by the ASO but by the cellular context of its target: how much transcript is present, how quickly it is replaced, and how much of the machinery the ASO depends on is available. Short-lived transcripts may be harder to deplete, since the pool is refreshed faster than it can be cleaved; this has been shown for RISC-mediated knockdown [64].

**Expression**. Per-cell-line mRNA abundance was taken from DepMap Public 25Q3 [37] as $log_2\ (TPM + 1)$ values from the strand-specific pipeline (OmicsExpressionTPMLogp1HumanAllGenesStranded, OmicsExpressionTranscriptTPMLogp1HumanAllGenes), joined on DepMap model identifiers.

We took the target RNA expression and the proportion of the canonical isoform within it as features relating directly to the target transcript. We additionally took RNA expression as a proxy for protein abundance, for proteins reported to determine the fate of a PS ASO inside the cell [65], [66]. These are **RNASEH1**, the cleaving enzyme; **uptake and endosomal trafficking** - ANXA2, STX5, M6PR, AP2M1, EEA1, RAB5C, RAB7A, EGFR, and the delivery-route receptors STAB1 and STAB2 [66]; **nuclear retention** - SSB, NPM1 [65]; **competition for the bound ASO** - XRCC6, XRCC5, NONO, SFPQ, which inhibit activity by competing with RNase H1 for binding to the ASO/RNA heteroduplex [65], and the intracellular components of the TLR9 pathway - TLR9, MYD88, UNC93B1, SEC23A, SEC31A, STX6 [67]. SEC23A and SEC31A, along with STX5 above, are additionally implicated in endosomal release [65].

Two groups were excluded deliberately. We did not include the extracellular carrier proteins (HMGB1, GRN, S100A8/A9, HRG, albumin), because their functional concentration is set by the surrounding medium rather than by the target cell, so the target cell’s transcript level is not a proxy for the quantity that acts. Chaperone and

ESCRT components (HSP90, HSPA8, TCP1/CCT, TSG101, VPS28, ALIX) were also excluded.

All expression features use gene-level expression summed across isoforms except two isoform resolved features: the canonical-isoform fraction of the target and RNASEH1 (RNASEH1-201). For every protein-proxy feature, mRNA abundance stands in for the abundance of the encoded protein, and values resolve only to the level of the cell line. Cell lines absent from DepMap are left missing rather than imputed.

**Half-life**. Transcript half-lives were retrieved from the Transcriptome Turnover Database [68]. Human measurements from baseline experimental arms only were used (TTDB is multi-species and includes stress and treatment conditions; we retained the untreated/control arm of each study). Measurements with a reported decay-fit $R^2$ below 0.7 were discarded (those without a reported $R^2$ retained), non-positive values removed, and each value clipped at 48h to limit the influence of long-half-life fitting artifacts. Because decay rates are approximately log-normally distributed, replicates were aggregated by geometric mean. Each (gene, cell line) pair was then assigned a half-life in two tiers: the cell-specific geometric mean where that gene was measured in that cell line, otherwise the gene-level geometric mean across all available cell lines. Genes absent from TTDB are left missing rather than assigned a global mean.

The 26 features in this family are listed in Supplementary Table S1.

#### Duplex Shape

RNase H1 recognizes the conformation of an ASO:RNA hybrid rather than its sequence, and the gapmer architecture is built around a central deoxy window that preserves a cleavable geometry fully 2’-modified duplexes do not adopt [69]. It is unestablished whether finer, sequence-dependent variation in that geometry further modulates cleavage, and the Duplex Shape features address this. Duplex conformation is not physically measurable at the scale a sequence model requires, so we obtain it from molecular dynamics (MD) simulation. Simulating every ASO in the dataset is infeasible. We therefore designed 384 ASO:RNA duplexes sampling every dinucleotide step in every chemistry context – DNA:RNA, 2’-MOE:RNA and cEt:RNA, together with the wing/gap junctions of the two gapmer chemistries. From these we assembled per-dinucleotide nearest-neighbor lookup tables, from which any ASO can be scored without being simulated. Denoting DNA as D, RNA as R, cEt as E and 2’-MOE as M, the wing and gap features are read from the uniform tables D:R, E:R and M:R, while junction steps are read from separate junction tables that are DE:RR, DM:RR, ED:RR, MD:RR, accounting for both junction directions. All tables hold all 16 dinucleotides, and both carry a mean and a spread per cell.

The design, the simulation protocol and the screen that selected the observables below are given in Supplementary Methods 2.

**Observables**. We used the following nucleic acid structure features as our observables: hX, hY, hIncl, hTip, hRise, Slide, Shift, hTwist, Zp. These are the standard base-pair step parameters that survive two separate cuts, all defined in the reference frame of Olson et al. [70] as implemented in cpptraj’s nastruct. hIncl and hTip are the helical-axis counterparts of Roll and Tilt (which are defined in the local base-pair step frame), so only the helical-frame pair is kept. Rise and Twist are dropped because the nearest-neighbor approximation does not predict them with sufficient accuracy (Supplementary Table S3). The h prefix marks the six measured against a fitted local helical axis; the other three need only the two base pairs. Briefly:

**Slide** - how far one base pair is offset over the next, in the plane of the pairs, along the long axis of the pair.

**Shift** - how far one base pair is offset over the next, in the plane of the pairs, perpendicular to the long axis of the pair - i.e. across the grooves.

**Zp** - the z-coordinate of the step’s backbone phosphorus atoms in the mid-step frame, that is, their height above the plane of the base pairs. It is a standard discriminator between A-form (Zp > 1.5 Å) and B-form (Zp < 0.5 Å) geometry [71].

**Local helical parameters (hX, hY, hIncl, hTip, hRise, hTwist)** – The remaining six observables are defined relative to the local helical axis of each base-pair step $(i, i + 1)$, following Olson et al. [70] as implemented in CPPTRAJ nastruct. The local helical axis is the screw axis of the rigid-body motion carrying base-pair frame $i$ onto frame $i + 1$, with unit direction along the rotation axis. Relative to this axis, hX and hY are the perpendicular displacements (Å) of the base-pair origins from the helical axis along the short (groove-facing; negative toward the minor groove) and long axes, respectively; hIncl and hTip are the inclination and tip angles (°) of the base-pair normal relative to the helical axis about the short and long axes, respectively; and hRise (Å) and hTwist (°) are the translation along and rotation about the helical axis.

**Regions.** Every observable is averaged over five regions of the gapmer rather than the whole duplex: the two 2’-modified wings (wing5, wing3), the deoxy gap (gap), and the two wing/gap junctions (j5, j3). A step belongs to a wing or the gap when it lies wholly inside it. Each junction is the three-step window centered on the step where the sugar changes, so it overlaps its neighbors - the gap still averages all nine steps of a 10-nt gap. A junction is undefined (NaN) when the gap runs to that end of the oligo.

In total, we have 9 quantities, 2 statistics each with 5 regions, giving us 90 features.

### Supplementary Methods 2 - Molecular dynamics simulations

Molecular dynamics (MD) simulations offer a powerful computational approach to study the structural and dynamic behavior of biomolecules at atomic resolution. By numerically solving Newton’s equations of motion for atoms over time, MD enables characterization of molecular conformations, interactions and fluctuations over time under explicitly defined environmental conditions [72]. In this study, MD simulations were used to characterize the conformational properties of ASO:RNA duplexes.

#### Approach

Duplex conformation determines RNase H1 activity, in which a central deoxy window preserves a cleavable geometry that fully 2’-modified duplexes do not adopt [69]. Whether finer, sequence-dependent variation in that geometry further modulates activity is unestablished, and is what these features address.

We therefore exploited the fact that duplex geometry is largely local: we adopt a nearest-neighbor approximation, in which the conformation of a base-pair step is treated as governed by the identities and sugar chemistries of its two constituent base pairs, rather than by the sequence as a whole. This is analogous to the locality assumption that underlies nearest-neighbor thermodynamics. It allows the problem to be inverted: instead of simulating all the ASOs, we simulate a small, purpose-designed set of duplexes that samples every dinucleotide step in every chemistry context, measure the geometry at each step, and assemble per-dinucleotide lookup tables. Any ASO sequence can be scored against those tables without being simulated.

The duplexes were designed to cover the contexts a gapmer actually presents when bound to its target. Each is an ASO strand paired with RNA, since that is the state in which the molecule acts. Four uniform states were simulated - 2’-deoxy (D:R), 2’-MOE (M:R), cEt (E:R) and RNA reference (R:R), each paired against RNA. Most gapmers contain two junctions at the boundaries between the wings and the gap, and the two differ: a modified-deoxy step (2'-MOE - DNA or cEt - DNA), and a deoxy-modified step (DNA-2'-MOE or DNA - cEt). Both directions are therefore simulated separately, for each of the two wing chemistries, giving four junction states. 192 out of 384 duplexes are dedicated to these four states.

Sequences were chosen so that all sixteen dinucleotides are sampled comparably often, so that no cell of the resulting tables rests on markedly fewer observations than any other. Pooling interior steps across both arms and all five replicates, each uniform cell rests on 230-538 steps from 42-98 duplexes (159-169 in R:R), and each junction cell on 29-30 steps from 6 duplexes, since a duplex contributes many interior steps to a uniform table but only one step to each junction table; the junction arm was therefore sampled at twice the per-cell depth to partly offset this.

Each duplex was simulated in 5 independent replicates differing only in initial velocities, giving 1,920 simulations in total.

The scale of the design placed a practical limit on the length of each simulation, and we set out to establish what could be recovered from short (4 ns) trajectories. The observables targeted are local and fast-relaxing, such as base-pair geometry, which fluctuates on sub-nanosecond timescales, so a short trajectory averages a quantity that equilibrates quickly rather than sampling a slow conformational change. We used five independent replicates to measure reproducibility.

The resulting tables were applied to the ASO sequences to generate the duplex-shape features used in the model above.

#### Simulation technical details

Initial models of ASO:RNA duplexes were constructed using the fd_helix canonical A-form fiber model of Nucleic Acid Builder (NAB) [73]. To model chemically modified ASOs, the modXNA [74] (commit 25bfe95) toolkit was employed to generate custom libraries for 2'-MOE and cEt modifications. PS modifications were not included. Cytosine is 5-methylated on every synthetic strand, as a synthetic gapmer carries, while the paired RNA retains unmethylated cytosine. Native residues in the duplex PDBs were renamed to their modified counterparts, and the 2’ oxygen was deleted at 2’-deoxy positions or renamed to the O6’ bridging oxygen at cEt positions; all remaining atoms were built by LEaP from the modXNA libraries. Topology and coordinate files were prepared using the LEaP program with AmberTools 25.2. The OL21 [75] force field was applied to the modified DNA strands and OL3 [76] for RNA, with parameters for the modified residues taken from the libraries and frcmod generated by modXNA. Each 16-base-pair ASO/RNA duplex was solvated in a truncated octahedral box of the 4-point OPC (optimal point charge) water model [77], with a 10 Å buffer between the solute and the box boundary. The system was neutralized with $Na^+$ counterions, after which NaCl was added to a physiological ionic strength of 150 mM. Because ions are placed by count rather than by concentration, and displace water when added, the number of ion pairs was computed per system from its own water content (measured range 0.147-0.153 mol NaCl per liter of water; 0.12-0.13 M per liter of box). All simulations were performed on Tel Aviv University’s cluster using the pmemd.cuda engine of Amber 24 [78]. Each system underwent two-stage energy minimization: first with the duplex restrained (10 kcal $mol^{-1}$ $Å^{-2}$) to allow relaxation of the solvent and ions, followed by unrestrained minimization of the entire system.

Velocities were then assigned at 100 K and the system heated to 310 K over 10 ps and held at 310 K for a further 90 ps, at constant volume, with harmonic restraints applied to the nucleic acids (25 kcal $mol^{-1}$ $Å^{-2}$) and the temperature controlled by weak coupling. Equilibration was performed for 500 picoseconds in the NPT ensemble at 310 K and 1 bar, with restraints reduced to 0.5 kcal $mol^{-1}$ $Å^{-2}$, using a Monte Carlo barostat. Finally, a 4 ns unrestrained production run (four consecutive 1 ns segments) was carried out for each of the five replicates, which differ only in the random seed used to assign initial velocities. All dynamics used a 2 fs timestep and a 10 Å cutoff for nonbonded interactions, with long-range electrostatics treated by particle mesh Ewald; equilibration and production used a Langevin thermostat. The SHAKE algorithm [79] was applied to constrain all hydrogen atoms bound to heavy atoms. Trajectories were saved every 2 picoseconds for downstream analysis.

#### Feature extraction

Analyses were performed with CPPTRAJ [80]. Solvent and ions were stripped and each trajectory imaged into the primary unit cell. The first nanosecond of each production run was discarded as further equilibration, the cutoff chosen by block analysis over successive 1 ns windows. This leaves 1,500 frames per run for analysis. Helical geometry was extracted with the “nastruct” module, which reports in the standard reference-frame conventions [70]: base-pair descriptors (shear, stretch, stagger, buckle, propeller twist, opening), base-pair step descriptors (shift, slide, rise, tilt, roll, twist, Zp), helical descriptors (x- and y- displacement, rise, inclination, tip, twist), hydrogen-bond occupancy, and major and minor groove width. Sugar pucker pseudorotation and the backbone torsions alpha, beta, gamma, delta, epsilon, zeta and chi were computed per residue and summarized as circular means and variances, together with the fraction of frames in the C3’-endo range. C1’-C1’ distances were recorded for each base pair, and duplex stability was monitored by radius of gyration and by root-mean-square deviation of the non-hydrogen atoms, computed separately for the whole duplex and for its central region to distinguish terminal fraying from core stability.

Across the single-nucleotide, base-pair, base-pair step (dinucleotide), and whole-duplex levels, 35 geometric quantities were extracted in total. We restricted candidate features to the 13 base-pair step parameters reported by nastruct: hIncl, hTip, hRise, hX, hTwist, Shift, hY, Slide, Zp, Roll, Tilt, Twist, Rise.

Nearest-neighbor (NN) tables were then built by pooling per-position values across duplexes and replicates into the sixteen dinucleotide steps, separately for each chemistry state. The two steps at each end of every duplex were excluded, as they fray and report end effects rather than stacking. All sixteen dinucleotides were retained rather than collapsed onto ten by reverse complementarity, since the two strands of an ASO:RNA duplex carry different chemistries and flipping a sequence therefore exchanges which strand bears which. Uncertainties were obtained by bootstrap resampling of duplexes rather than of replicates: replicates of a given duplex differ only in initial velocities, so their spread reflects sampling noise rather than the number of distinct sequence contexts a cell rests on, which is the larger source of uncertainty.

For each of the 13 dinucleotide parameters and each chemistry state, per-position values were averaged across five replicates (replicate-average reproducibility $r = 0.87 - 0.98$), and the fraction of between-step variance explained by the 16-cell nearest-neighbor lookup table ($R^2 = 1 -$ within-cell variance / total variance) was compared against a three-level dinucleotide $G + C$ count control (Supplementary Table S3). Parameters were retained if they achieved $R^2 > 0.40$ across all three uniform chemistry states and were not redundant ($|r| > 0.90$ across all states) with a helical-frame counterpart. Roll and Tilt were dropped as redundant with hIncl and hTip ($|r| \geq 0.99$ in every state), Twist for $R^2 < 0.40$ in D:R (0.31), and Rise for $R^2 < 0.40$ in E:R (0.34). All nine retained parameters also achieved $R^2 \geq 0.50$ across the four wing/gap junction states.

Single-nucleotide and base-pair quantities were excluded to avoid redundancy with the sequence-composition features already in the model, and whole-duplex descriptors (such as global RMSD and radius of gyration) were excluded because they cannot be decomposed additively into per-dinucleotide lookup tables.

In total, 9 step parameters were retained. To score a candidate ASO, each of its dinucleotide steps is looked up in the table matching the sugar chemistry at that step and aggregated by region as described in Supplementary Methods 1 and Supplementary Table S1.

[5] T. Chen and C. Guestrin, “XGBoost: A Scalable Tree Boosting System,” in *Proceedings of the 22nd ACM SIGKDD International Conference on*

*Knowledge Discovery and Data Mining*, in KDD ’16. New York, NY, USA: Association for Computing Machinery, Aug. 2016, pp. 785–794. doi: 10.1145/2939672.2939785.

[40] S. A. Burel *et al.*, “Hepatotoxicity of high affinity gapmer antisense oligonucleotides is mediated by RNase H1 dependent promiscuous reduction of

very long pre-mRNA transcripts,” *Nucleic Acids Res.*, vol. 44, no. 5, pp. 2093–2109, Mar. 2016, doi: 10.1093/nar/gkv1210.

[52] W. K. Olson, A. A. Gorin, X. J. Lu, L. M. Hock, and V. B. Zhurkin, “DNA sequence-dependent deformability deduced from protein-DNA crystal

complexes,” *Proc. Natl. Acad. Sci. U. S. A.*, vol. 95, no. 19, pp. 11163–11168, Sep. 1998, doi: 10.1073/pnas.95.19.11163.

[76] M. Zgarbová *et al.*, “Refinement of the Cornell et al. Nucleic Acids Force Field Based on Reference Quantum Chemical Calculations of Glycosidic Torsion

Profiles,” *J. Chem. Theory Comput.*, vol. 7, no. 9, pp. 2886–2902, Aug. 2011, doi: 10.1021/ct200162x.

[77] S. Izadi, R. Anandakrishnan, and A. V. Onufriev, “Building Water Models: A Different Approach,” *J. Phys. Chem. Lett.*, vol. 5, no. 21, pp. 3863–3871, Oct. 2014, doi: 10.1021/jz501780a.

[78] D. A. Case *et al.*, “Recent Developments in Amber Biomolecular Simulations,” *J. Chem. Inf. Model.*, vol. 65, no. 15, pp. 7835–7843, Aug. 2025, doi: 10.1021/acs.jcim.5c01063.

[79] J.-P. Ryckaert, G. Ciccotti, and H. J. C. Berendsen, “Numerical integration of the cartesian equations of motion of a system with constraints: molecular dynamics of *n*-alkanes,” *J. Comput. Phys.*, vol. 23, no. 3, pp. 327–341, Mar. 1977, doi: 10.1016/0021-9991(77)90098-5.

[80] D. R. Roe and T. E. I. Cheatham, “PTRAJ and CPPTRAJ: Software for Processing and Analysis of Molecular Dynamics Trajectory Data,” *J. Chem. Theory Comput.*, vol. 9, no. 7, pp. 3084–3095, Jul. 2013, doi: 10.1021/ct400341p.
